# Resolving the phosphoproteome across scales directly from transcriptomes

**DOI:** 10.64898/2026.11.29.769864

**Authors:** Shuye Liu, Shentao Wang, Guan Wang, Zheming Liu, Ke Gong

**Affiliations:** Taikang Medical School (School of Basic Medical Sciences), Wuhan University, Wuhan, China; The First Clinical Medical School of Wuhan University, Wuhan, China; Taikang Center for Life and Medical Sciences, Wuhan University, Wuhan, China; Cancer Center, Renmin Hospital of Wuhan University, Wuhan, China

**Keywords:** phosphoproteomics, site-specific phosphorylation, proteogenomics, kinase signaling, deep learning, precision oncology

## Abstract

Protein phosphorylation governs cellular signaling and treatment response, yet unlike transcriptomics, mass spectrometry-based phosphoproteomics remains difficult to scale across single cells, intact tissues, and clinical cohorts. Here we introduce SCP2000, a dual-encoder model that infers site-specific phosphorylation from protein sequence, structure, and gene expression. Trained on 141 mass spectrometry studies, SCP2000 distinguishes phosphorylation regulation from changes in protein abundance across 133,113 human phosphosites and generalizes to previously unmeasured sites and proteins. Without retraining, SCP2000 extends to single-cell and spatial transcriptomes, mouse tissues, and routine histopathology. The resulting atlas of 2,865 cohorts linked kinase reactivation to drug synergy, tissue-specific target activity to organ toxicity, and persistent signaling to fibrosis. SCP2000 resolved spatial discordance between receptor expression and activity, uncovering therapeutic targets and resistance mechanisms. Across randomized cancer trials, pretreatment phosphorylation profiles predicted therapeutic response and differential treatment benefit, outperforming state-of-the-art biomarkers derived from the same datasets and current clinical stratification schemes.

## INTRODUCTION

Cells continually adjust the activities of their proteins in response to changes in their environment. Protein phosphorylation is one of the principal mechanisms through which these adjustments occur, allowing cells to coordinate processes as diverse as proliferation, differentiation, metabolism, and immune responses^1,2^. The same signaling proteins are frequently implicated in human disease and constitute some of the most extensively pursued therapeutic targets^3^. Understanding when, where, and under what conditions these proteins become active is therefore central to understanding both normal physiology and disease.

Advances in mass spectrometry have enabled the simultaneous measurement of tens of thousands of phosphorylation sites, revealing how genetic alterations reshape signaling networks and expose therapeutic vulnerabilities in human tumors^4–8^. However, the amount of biological material required for phosphopeptide enrichment and detection has limited the use of phosphoproteomics in many experimental and clinical settings. By contrast, transcriptomics now systematically records gene expression changes in individual cells, intact tissues, and large patient cohorts. Genetic and pharmacological perturbation experiments, longitudinal studies of disease, and clinical trials have consequently accumulated vast transcriptomic datasets. Yet the protein phosphorylation events that govern cellular responses remain largely unmeasured in these studies.

Inferring protein phosphorylation from existing transcriptomic data offers one route to studying these signaling events. Yet even when protein abundance can be accurately predicted from gene expression^9,10^, inferring phosphorylation faces two distinct challenges. Protein abundance depends on rates of synthesis and degradation^11,12^, whereas the phosphorylation of individual residues is additionally regulated by the activities of kinases and phosphatases. In the NCI–CPTAC DREAM Proteogenomics Challenge, much of the predictability of phosphorylation could be attributed to variation in protein abundance^13,14^. Distinguishing kinase- and phosphatase-mediated regulatory changes from changes in protein abundance using gene expression therefore remains a key obstacle. A second challenge arises from phosphoproteomic measurement itself. Detected sites vary substantially across studies, and many sites are measured in only a small number of samples. Methods that rely on each site’s own observations to build predictive models struggle to extend predictions to these sites^15^.

The phosphorylation state of a residue depends on both its local sequence and structural context and the regulatory state of the cell. The surrounding amino acid sequence and three-dimensional structure influence recognition by kinases and phosphatases^16–19^, whereas the cellular environment determines which of these enzymes are active and available to modify the site. Residues on different proteins can be regulated by the same kinase, and the same residue can adopt markedly different phosphorylation states across cells. Cellular expression of kinases, phosphatases, and their regulatory proteins influences the availability of these enzymes. At the same time, these enzymes modify transcription factors and chromatin regulators, thereby shaping the expression of large sets of downstream genes^20–22^. We reasoned that the transcriptional state of a cell, together with the sequence and structural features of each residue, supplies the information needed to infer phosphorylation. Because enzyme–substrate recognition rules are shared across proteins, learning these rules could also enable predictions at previously unmeasured sites.

Here we introduce SCP2000 (Systems Cross-scale Phosphoproteomics 2000), a deep learning framework that jointly represents individual residues and cellular states to infer protein phosphorylation from transcriptomes. Integrating measurements from 141 mass spectrometry studies, SCP2000 distinguishes site-specific regulation from changes in protein abundance across a reference catalog of 133,113 human phosphosites. By representing each residue through its sequence and structural context, SCP2000 extends inference to previously unmeasured sites and proteins outside this catalog.

We applied SCP2000 to human and mouse transcriptomic data spanning 2,865 cohorts to construct a signaling atlas of phosphorylation across cell types, tissues, and diseases. Using this atlas, we examined how genetic variation and pharmacological interventions reshape signaling networks and how discrepancies between target expression and activity influence cellular responses to therapy. Across clinical cohorts comprising more than 16,000 tumor samples, SCP2000 predicted survival, therapeutic response, and differential treatment benefit. Together, these findings establish a framework for studying the regulation of protein activity across biological scales.

## RESULTS

### SCP2000 infers site-specific protein phosphorylation from transcriptomes

SCP2000 is a deep learning model that infers protein phosphorylation from a single transcriptome. It uses two encoders (the residue and cell-state encoders) to represent the biochemical features of a residue and the regulatory state of its cell, respectively, and a shared decoder to predict the phosphorylation level of each residue in that cellular environment (Figures 1A and S1). The residue encoder integrates ESM-2 protein language model sequence embeddings, local structure predicted by AlphaFold2, and substrate preferences of 404 human kinases, coupling spatially proximate sites (<12 Å) on the same protein through 3D neighborhood attention. The cell-state encoder captures coordinated transcriptional responses to signaling and uses the relative expression of protein complex subunits to help estimate protein abundance. Within the shared decoder, the inferred cell state conditionally modulates these structure-coupled residue representations through feature-wise linear modulation (FiLM) layers, allowing us to estimate how phosphorylation at each site varies with cell state after accounting for changes in protein abundance. Because each transcriptome is quantile-normalized against a fixed reference and the network uses per-sample layer normalization without cross-sample batch layers, SCP2000 supports single-sample inference and transfers directly across bulk, single-cell, spatial, and histology-derived modalities (Methods).

**Figure 1.**
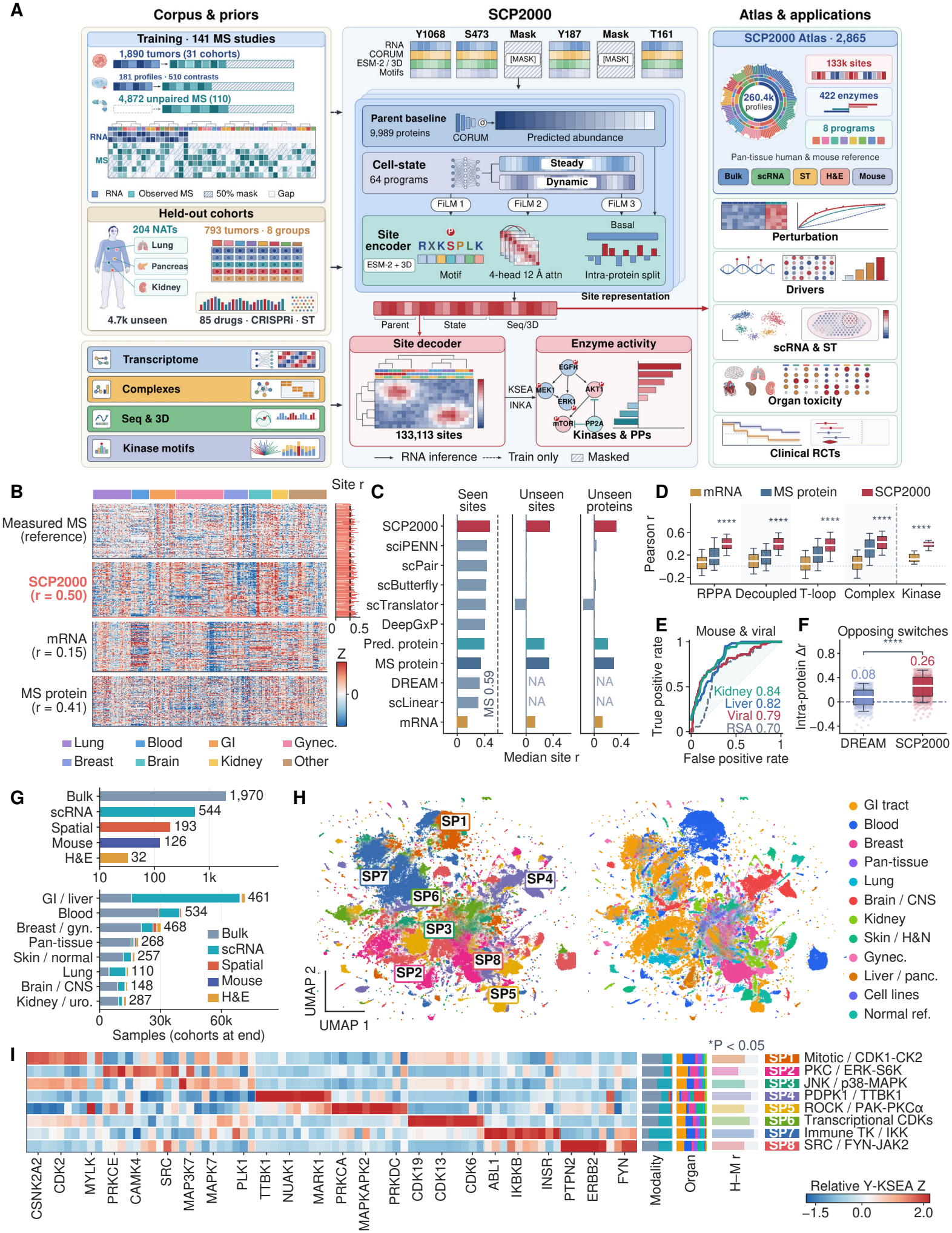
SCP2000 infers site-specific phosphorylation from transcriptomes and maps signaling programs across the atlas. **(A)** SCP2000 architecture, training data and atlas. The residue tower combines ESM-2 embeddings, sequence preferences of 404 kinases and local structure from AlphaFold2. The cell-state tower encodes 64 steady-state and dynamic programs that modulate residue features through three layers of feature-wise linear modulation (FiLM). The decoder separates parent protein abundance from site-specific regulation at 133,113 sites on 9,989 proteins. The 4,872 MS profiles comprise 4,430 phosphoproteomes without paired RNA and 442 perturbation profiles. The cellular training data include 181 profiles from 143 cancer cell lines and 510 treatment–control RNA contrasts from small-molecule and cytokine studies (within 526 total contrasts including 16 primary T cell activation profiles; Methods). **(B)** Measured and predicted phosphorylation, parent mRNA and measured parent protein abundance in 352 tumors with MS coverage of at least 65%. The heatmaps show 600 highly variable sites. Correlations beside the heatmaps are medians across the 600 selected sites. The strip at right shows site-wise correlations. The full analysis included 32,686 sites in 567 tumors with paired phosphoproteomes from the 793 held-out tumors. **(C)** Median site-wise Pearson correlation across patients for 23,824 training-observed sites evaluable by all 11 methods^9,84^ (left; dashed line marks the correlation between MS measurements at two centers, r = 0.59), 4,721 sites withheld on proteins represented in training (center), and 157 sites on proteins with less than 30% sequence identity to any training protein or no detectable BLAST hit (right). For the two transfer tests, correlations use the sites evaluable by each method (Source Data Figure 1). **(D)** Pearson correlations with MS or RPPA measurements for 44 RPPA signaling sites, 4,562 sites weakly coupled to parent protein abundance in the development set (|r| < 0.15), 161 kinase activation-loop residues, and 2,498 sites on CORUM core complex subunits^14^. Boxes compare parent mRNA, measured parent protein, and SCP2000. To the right of the dashed line, substrate mRNA and SCP2000 estimates are compared with MS-derived activity for 159 kinases. We applied the same substrate sets and enrichment calculation to predicted phosphorylation, MS measurements and substrate mRNA. Kinase–substrate annotations entered the analysis only after prediction. Boxes show medians and IQRs, and whiskers mark the 10th and 90th percentiles. Four asterisks denote P < 10⁻⁴ by a two-sided paired Wilcoxon test. **(E)** ROC curves for kinase responses to acetaminophen in mouse kidney (6 h, 129 kinases, PXD063122, teal) and insulin in mouse liver (117 kinases, PXD022728, blue). The burgundy curve shows identification of 72 MS-verified phosphosites among 280 candidate residues on seven viral proteins expressed in host cells. The gray dashed line represents relative solvent accessibility (RSA) and the dotted line indicates chance. The surface-exposed subset comprises 173 residues with RSA ≥ 0.40. See also Figures S2B–S2E. **(F)** Correlation between predicted and measured phosphorylation differences (site A minus site B) within cohorts for 332 pairs of oppositely regulated sites on the same protein (abundance-adjusted MS correlation < −0.15). Subtraction removes the shared contribution of parent protein abundance. The horizontal dashed line indicates r = 0 (median r = 0.264 for SCP2000 versus 0.080 for Guan-DREAM; four asterisks denote P < 10⁻⁴ by a two-sided paired Wilcoxon test). **(G)** Composition of the SCP2000 Atlas (260,400 profiles from 2,865 cohorts), showing cohort counts by modality on a log scale (top) and the 220,206 profiles with organ annotations grouped by organ and colored by modality (bottom; numbers at bar ends indicate cohort counts). **(H)** UMAP embedding of 210,662 core RNA profiles based on inferred activity across 221 kinases (z-scored per sample), colored by dominant conserved signaling program (SP1–SP8, left) and 12 organ systems (right), showing conserved signaling structure shared across organ systems. **(I)** Relative activity of 80 kinases in the eight signaling programs (SP1–SP8). Tracks show the composition of each program by modality and organ, and the correlation between human and mouse organs (H–M r, Figure S14B). *P < 0.05. See also Figures S1–S4 and Tables S1–S3.

We used 1,890 primary tumors from 31 cohorts to learn how gene expression corresponds to phosphorylation across patients, and an additional 4,430 phosphoproteomes to learn how different sites covary. To further learn cellular responses to molecular interventions, we also included 526 treatment–control transcriptome comparisons and 442 phosphoproteomic response profiles. SCP2000 predicts phosphorylation at all 133,113 sites on 9,989 human proteins in the reference catalog. We used 33,101 sites with broad mass spectrometry (MS) coverage as the core evaluation panel. Together, these measurements enabled SCP2000 to learn how phosphorylation varies across patients and responds to molecular perturbations^6,7,23^ (Table S1). All tissue profiles used for training came from human cancer tissues, and the training corpus included no data from other species.

We evaluated SCP2000 in 567 held-out primary tumors. Predicted phosphoproteomes recapitulated patient-specific patterns observed by MS across 32,686 sites (median site-wise Pearson r = 0.453 across patients, Figure 1B) and identified tumors with unusually high or low phosphorylation at individual sites^24^ (median AUROC = 0.819 across 23,139 sites, Figure S2A). SCP2000 outperformed seven external prediction models on the shared set of evaluated sites^10,13,14^ (Figure 1C).

The shared decoder allows us to apply regulatory rules learned from known sites to new residues. Across 4,721 sites withheld during training, SCP2000 used the transcriptome alone to achieve prediction accuracy comparable to using measured parent protein abundance itself (median r = 0.345 versus 0.337) and retained the ability to identify aberrant phosphorylation in individual tumors (median AUROC = 0.796). This ability extended to 296 proteins without observed sites in the core panel during training, including proteins with little sequence similarity to those encountered during training (Figures 1C, S2A, and S2C, Table S2).

To determine whether SCP2000 could recover phosphorylation regulation unexplained by changes in protein abundance, we selected 4,562 sites whose phosphorylation was weakly correlated with parent protein abundance in a separate development cohort of 475 tumors. SCP2000 recovered variation at these sites substantially better than measured parent protein abundance (median r = 0.401 versus 0.161). This advantage extended to canonical signaling switches measured by reverse-phase protein arrays (RPPA), kinase activation loops, and protein complex subunits^14,25^ (Figures 1D and S3A–S3E). Aggregating predicted phosphorylation across annotated substrates further enabled us to recover the activity of 159 kinases across patients more accurately than substrate gene expression. Incorporating substrate predictions from AlphaFold Kinome^19^ extended this analysis to 121 understudied kinases and improved the prioritization of candidate upstream regulators (Figures S3F–S3H).

Beyond held-out tumors from the primary cohorts, SCP2000 generalized across 13 external donor-disjoint cancer cohorts, five whole-study unseen tumor cohorts (median r = 0.420), and three post-freeze primary tumor cohorts excluded in full from training and atlas construction (n = 359 across melanoma, acute myeloid leukemia, and sarcoma; site-wise median r = 0.357 versus 0.268 for parent mRNA), as well as 204 tumor-adjacent normal kidney, lung, and pancreatic tissues (per-patient median r = 0.513; site-wise median r = 0.371 versus 0.270 for parent mRNA) and 127 healthy single-cell types across 292 donors (Figures S2B, S2E, S13H, and S13I; Table S1; Source Data Figures 1 and S2). Although all training data came from humans, SCP2000 also recovered kinase signaling responses measured by MS following insulin stimulation in mouse liver (117 kinases, r = 0.569, AUROC = 0.82) and acetaminophen-induced injury in mouse kidney (129 kinases, r = 0.548, AUROC = 0.84; Figures 1E, 5G, and S14H; Table S4). Extending inference further to exogenous viral proteins expressed in human cells, SCP2000 distinguished 72 MS-verified phosphosites among 280 candidate residues across seven viral proteins (AUROC = 0.786; Figures 1E and S2D; Table S1).

All sites on the same protein share the same protein abundance; distinguishing opposite phosphorylation changes at such sites therefore directly tests whether the model has learned residue-specific regulation. Across proteins such as ULK1 and TSC2, MS measurements revealed 332 pairs of oppositely regulated sites, for which SCP2000 recovered differences in phosphorylation that were inaccessible from protein abundance alone (Figure 1F, Table S2).

Inspecting the trained weights and nine de novo retrained ablations clarified how SCP2000 integrates these molecular layers (Figures S4A, S4B, and S7A–S7D; Table S2). Removing the predicted parent-protein baseline, sequence embeddings, kinase motif scores, 3D structural neighborhood features, or FiLM cell-state modulation each degraded accuracy across held-out tumors and drug perturbations (Figures S4A and S4B). Within the protein baseline head, learned CORUM subunit stoichiometry weights tracked empirical orphan-subunit degradation across held-out tumors (ρ = 0.375, P = 2.6 × 10⁻⁸⁵), whereas within the residue encoder, 3D self-attention coupled sequence-distant (≥50 residues) yet spatially proximate (<6 Å) sites and directed queries from abundant pSer and pThr sites toward sparse pTyr docking anchors (Table S2). Input-to-output Jacobian attribution across 152 enzymes showed that a kinase’s own transcript ranked near the middle of the transcriptome (median rank 8,766 of 18,655 genes); instead, the cell-state encoder drew on coordinated downstream transcription factors and phosphatase regulatory subunits (Figure S7A; Table S2). Across cell lineages, the top 1% of sites most strongly modulated by FiLM were enriched for nuclear transcription factors and chromatin regulators relative to cytoplasmic proteins (34.0% versus 6.0% overall, odds ratio = 8.46, P = 2.8 × 10⁻⁵⁴), capturing residues such as BCL9 S917, KMT2D S1180, and ELF1 S432 that inverted regulatory direction between hematopoietic and solid tumors in MS measurements (Figures S7B–S7D; Table S2).

Individual studies profile different genes, cell types, and tissue contexts. Converting these transcriptomes into a unified phosphorylation representation allows their signaling activities to be compared at the same molecular layer. We accordingly assembled the SCP2000 Atlas from 260,400 profiles across 2,865 human and mouse cohorts, encompassing bulk, single-cell, and spatial transcriptomes as well as expression profiles inferred from TCGA H&E sections (Figure 1G, Table S1). Matrix factorization of 210,662 directly measured RNA profiles with organ annotations (excluding the 9,544 histology-derived profiles) identified eight recurrent signaling programs that explained 84.7% of the variation across 80 high-coverage core kinases (from 221 kinases scored across the atlas) and were conserved between bulk tissues and single-cell populations (Figures 1H, 1I, and S4G, Table S3). These programs encompassed coordinated activities involved in cell division, growth factor signaling, stress responses, immune activation, and cell adhesion. We next examined how genetic and pharmacological perturbations reshape these coordinated activities.

### Inferred phosphorylation resolves perturbation responses and predicts drug synergy

If transcription reflects the activity of a signaling pathway, depleting a kinase and depleting a phosphatase should leave distinguishable signatures in the inferred phosphorylation of their substrates. We analyzed 14,316 CRISPRi knockdowns profiled by Perturb-seq^26^. In K562 cells, depleting 20 essential kinases reduced inferred phosphorylation in 78.4% of 1,680 direct kinase–substrate pairs by day 6, whereas depleting 189 phosphatase subunits shifted abundance-adjusted inferred substrate phosphorylation upward across 56.9% of annotated pairs (Figures 2A and S6D; Table S2).

**Figure 2.**
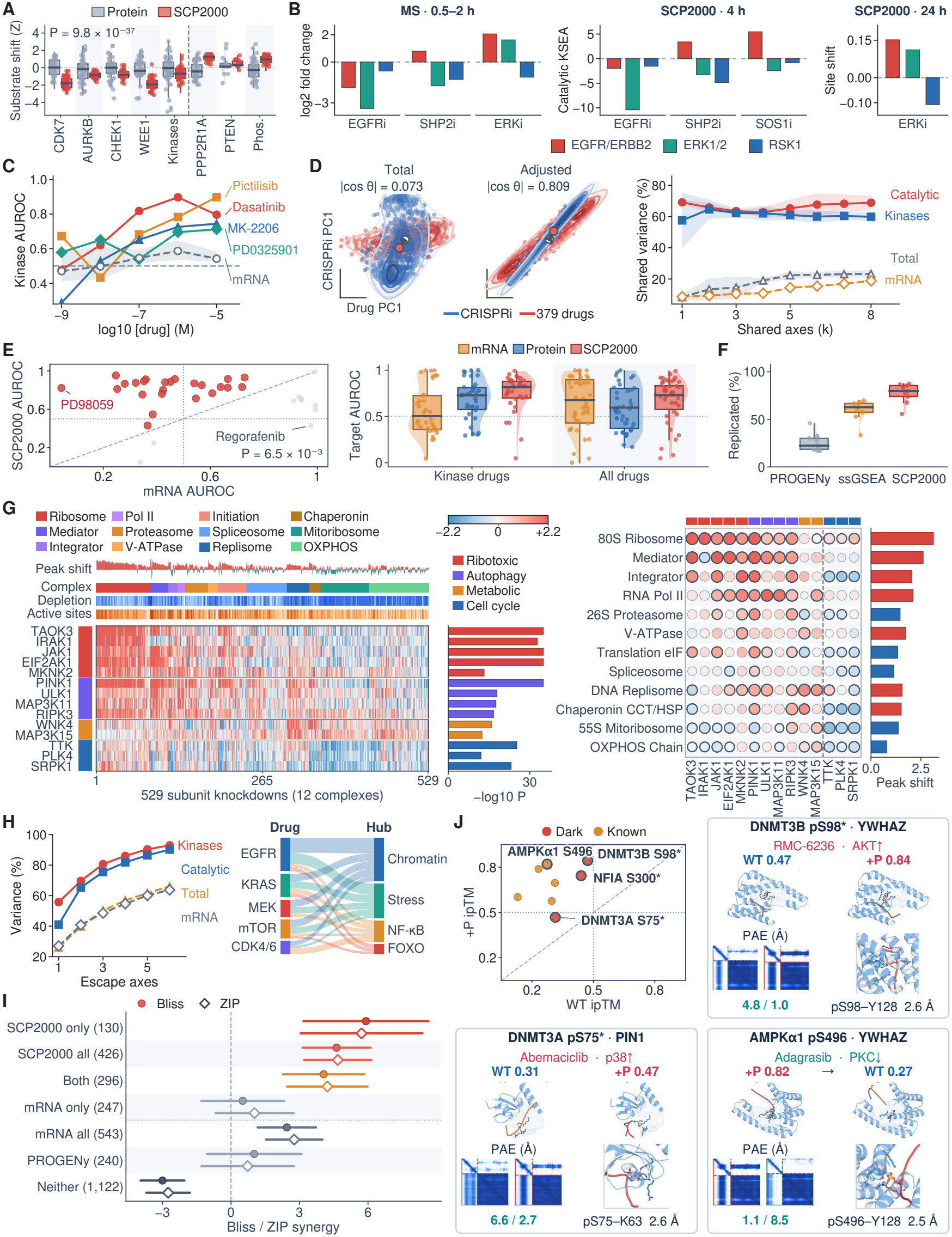
Inferred phosphorylation captures pathway feedback and nominates synergistic drug combinations. **(A)** Distributions of inferred changes in substrate phosphorylation and parent protein abundance 6 days after CRISPRi in K562 cells. The plot shows four individual kinases, all 20 essential kinases (1,680 direct kinase–substrate pairs), PPP2R1A, PTEN and all 189 phosphatase subunits. The dashed line separates kinase and phosphatase knockdowns. **(B)** MAPK signaling after inhibition of EGFR, SHP2, SOS1 or ERK. Red denotes EGFR or ERBB2, teal ERK1/2 and blue RSK1. Left, changes measured by MS at 0.5–2 h^27^ (PXD037285). Center, kinase activity inferred from mRNA at 4 h in SW837 and NCI-H2122 cells (GSE225059). Right, inferred changes in protein-adjusted phosphorylation (ΔD) at ERBB2 S1083 and S1054, ERK1 T202/Y204 and RSK1 S380 in MIA PaCa-2 cells 24 h after SCH772984 treatment (1 µM, GSE289759). **(C)** Dose dependence of the AUROC for identifying inhibited kinases in decryptM. Colored curves show mean AUROCs at each concentration for dasatinib, pictilisib, MK-2206 and the MEK inhibitor PD0325901. The gray curve and shading show the median and IQR for kinase mRNA across matched series. The horizontal dashed line indicates chance. **(D)** Left, the first principal axes of phosphorylation responses to 379 drugs in Tahoe-100M and to CRISPRi in K562 cells, before and after adjustment for protein abundance. |cos θ| measures alignment. Right, variance shared by the first 1–8 axes. Shading spans the two directions of projection. **(E)** Target identification by matching inferred responses of 188 sci-Plex3 compounds against 9,866 K562 CRISPRi knockdowns. Left, per-drug target AUROCs comparing SCP2000 with mRNA across 34 essential-kinase inhibitors (paired two-sided Wilcoxon test). Right, target AUROC distributions for mRNA, predicted protein abundance, and SCP2000 across kinase inhibitors (n = 34) and all evaluable compounds (n = 72). **(F)** Replication of 94 findings from 28 published studies by PROGENy, ssGSEA and SCP2000. Each point is a replication rate for the full set or one of eight overlapping subsets defined by MS availability, type of finding, molecular readout or study overlap with training. Boxes show the median and IQR of these rates (Table S2, Source Data Figure 2). **(G)** Kinase responses to knockdown of 529 non-kinase subunits of 12 complexes in K562 cells. Left, each column represents one perturbation and each row one of 14 kinases grouped by function. The upper tracks show peak shift, complex identity, depletion and active sites. Bars show −log₁₀ P from Kruskal–Wallis tests. Right, responses by complex. Color indicates the mean change in activity (ΔZ), dot size the percentage of subunits with concordant changes and dark outlines indicate FDR < 0.05. Bars indicate peak shifts. **(H)** Convergent 24-h adaptive responses across 78 targeted agents from seven drug classes in Tahoe-100M. Left, cumulative variance explained across principal axes for inferred kinase activity, protein-adjusted phosphorylation, total phosphorylation, and mRNA. Right, sign-concordant SIGNOR paths (n = 77) linking five targeted drug classes to four shared downstream signaling modules. **(I)** Mean Bliss and ZIP synergy scores for 1,795 DrugComb combinations grouped by which methods detected kinase reactivation at 24 h. Filled circles denote Bliss and open diamonds denote ZIP. Bars show 95% CIs. Each group was compared with pairs selected by neither SCP2000 nor mRNA using a two-sided Mann–Whitney U test. **(J)** AlphaFold 3 models of candidate interactions with 14-3-3ζ (YWHAZ) or PIN1. The scatter plot compares interface confidence (ipTM) for unmodified (WT) and phosphorylated (+P) peptides at eight sites. Asterisks denote sites without annotations in SIGNOR or PhosphoSitePlus. Structural views show DNMT3B S98, DNMT3A S75 and AMPKα1 S496 (PRKAA1), with predicted aligned error (PAE) maps and candidate polar contacts. See also Figures S5–S7, Table S2 and Source Data Figure 2.

Kinase inhibition can relieve negative feedback within hours. We therefore asked whether post-treatment transcriptomes captured these rapid, tier-specific dynamics along the MAPK pathway. Four hours after EGFR blockade with cetuximab, inferred EGFR, ERK2, and RSK1 activities all declined. By contrast, inhibiting SHP2 or SOS1 suppressed ERK2 and RSK1 while elevating inferred EGFR activity, matching negative-feedback relief in 0.5–2 h MS profiles^27,28^ (Figure 2B; Methods). Direct ERK inhibition further separated downstream output from upstream activation. In MIA PaCa-2 cells, following ERK inhibition with SCH772984, inferred phosphorylation of the downstream substrate RSK1 S380 fell within 2–4 h. Early (2-h) MS measurements with a second ERK inhibitor, temuterkib, also captured this suppression. By 24 h of treatment, SCP2000 further captured a rebound in ERBB2 and ERK1 activation-loop phosphorylation (Figures 2B and S5C).

Beyond reactivating upstream receptors, compensatory feedback during drug treatment also altered expression of the inhibited target itself. In the single-cell drug screen sci-Plex3, transcripts encoding a targeted kinase often rose with drug concentration even as inferred catalytic activity declined (Figure S5B). As drug concentration increases, inhibition of the target kinase generally intensifies. We reasoned that the resulting changes in substrate phosphorylation should progressively resemble the response to knocking down the same kinase. We therefore compared measured phosphorylation changes from decryptM^28^ with responses inferred by SCP2000 from the corresponding K562 kinase knockdowns at 123 dosing conditions across 13 drug–cell-line series (Table S2). Target recognition improved with drug concentration, and inferred kinase activity identified inhibited targets more accurately than kinase mRNA over 0.1– 10 μM (median AUROC = 0.729 versus 0.581; Figures 2C and S6C; Table S2).

Although chemical inhibition and genetic knockdown both reduce kinase activity, their effects on protein abundance differ markedly. Leveraging SCP2000’s ability to separately predict protein abundance and site-specific regulation, we isolated the catalytic effects shared by the two interventions. When we compared 379 drug treatments in the single-cell perturbation atlas Tahoe-100M with K562 knockdowns, the first principal components of total inferred phosphorylation were nearly orthogonal, but removing the contribution of protein abundance brought these leading directions into close alignment (absolute cosine similarity increasing from 0.073 to 0.809; Figure 2D). Thus, separating protein abundance from site-specific regulation revealed a common response to the loss of kinase activity. Matching abundance-adjusted profiles between 188 sci-Plex3 compounds and 9,866 K562 knockdowns^29^ identified targets for 34 essential-kinase inhibitors more accurately than matching mRNA or predicted protein abundance (median AUROC = 0.817; Figure 2E; Table S2). To assess how broadly these predictions agreed with published experiments, we compared the inferred responses against 94 experimental findings reported across 28 mass spectrometry phosphoproteomic studies. Using transcriptomes alone, SCP2000 reproduced 75 of these 94 phosphoproteomic findings, including 20 of 24 from independent external cohorts (Figures 2F and S6E; Table S2).

Beyond acting directly on kinases and their substrates, molecular interventions elicit broader signaling rewiring. We found that even when perturbations targeted distinct protein complexes, cells activated a shared set of stress kinases. Among 529 non-kinase subunits from 12 complexes in K562 Perturb-seq, depleting ribosomal, Mediator, or Integrator subunits consistently activated TAOK3, EIF2AK1, and JAK1, whereas mitochondrial perturbations suppressed TTK and PLK4 (Figures 2G, S6A, and S6D; Table S2). Targeted drugs triggered convergent adaptations over 24 h. Inhibiting the MAPK or PI3K–AKT–mTOR pathway in Tahoe-100M was followed by rebound activation of bypass receptor tyrosine kinases^30–32^ (Figures S6B and S6F). In a subset of 78 targeted agents profiled at 24 h, three principal components captured 80.7% of the variation in inferred kinase activity versus 48.6% for mRNA. Tracing paths in SIGNOR linked EGFR, KRAS, MEK, mTOR, or CDK4/6 inhibition to four shared programs governing chromatin remodeling, stress responses, NF-κB signaling and metabolism, and FOXO-mediated quiescence, indicating that blocking distinct upstream oncogenes funnels cells into a conserved set of early stress-adaptation and survival states rather than drug-private signaling trajectories (Figure 2H; Methods).

A pathway reactivated by one drug may become a target for a second. Inferred ERBB2 activity rose 24 h after mTOR inhibition with everolimus yet fell after neratinib treatment (Figure S6F). If compensatory kinase reactivation sustains survival during monotherapy, pairing a drug with a second agent that blocks its reactivated pathway should produce synergy. When we tested this hypothesis across 1,795 combinations in DrugComb v1.4^33^, the 130 pairs nominated by SCP2000 alone showed marked synergy (mean Bliss synergy score +5.91 versus −3.00 in 1,122 unselected pairs, P = 2.8 × 10⁻¹⁰), exceeding pairs selected by kinase mRNA alone (Figure 2I). Synergy was similarly enriched in the Sanger GDSC² combination screen^34^ (Figure S7F; Table S2).

Drug-induced phosphorylation changes can also alter protein–protein interactions, as exemplified by 14-3-3 binding to phosphorylated FOXO factors^35^. Because SCP2000 localizes these changes to individual residues, we further combined them with structural models of protein complexes from AlphaFold 3^36^ to examine which molecular interactions might shift after drug treatment. Across 8 established complexes and 17 candidate 24-h switches, AlphaFold 3 assigned higher interface confidence to the phosphorylated state for all 17 candidates (Figure S7E; Methods). For instance, following pan-RAS inhibition, SCP2000 inferred increased phosphorylation of DNMT3B at S98. AlphaFold 3 assigned higher confidence to the interaction of the phosphorylated peptide with 14-3-3ζ than to that of its unmodified counterpart. CDK4/6 inhibition increased inferred phosphorylation of DNMT3A at S75, consistent with predicted PIN1 recruitment. Conversely, adagrasib reduced inferred AMPKα1 S496 phosphorylation and lowered predicted confidence for 14-3-3ζ binding (Figures 2J and S7E; Table S2).

### SCP2000 reveals how driver mutations rewire kinase signaling and drug sensitivity

Whereas experimental genetic and pharmacological perturbations act over short timescales, driver mutations can persistently rewire signaling networks during tumor evolution. We used SCP2000 to examine how these mutations alter downstream kinase activity and to what extent such changes are visible in the expression of the kinases themselves across 9,185 TCGA tumors^37^ and 1,268 non-training CPTAC tumors^7^. Within individual cancer types, mutations in nine recurrent driver genes altered the inferred activity of 14 effector kinases despite minimal changes in the corresponding kinase mRNAs (|Cohen’s d| < 0.30), including MAP2K1 activation in *EGFR*-mutant tumors and STK38 suppression in *STK11*-mutant tumors (Figures 3A, S8, and S9A; Table S3).

**Figure 3.**
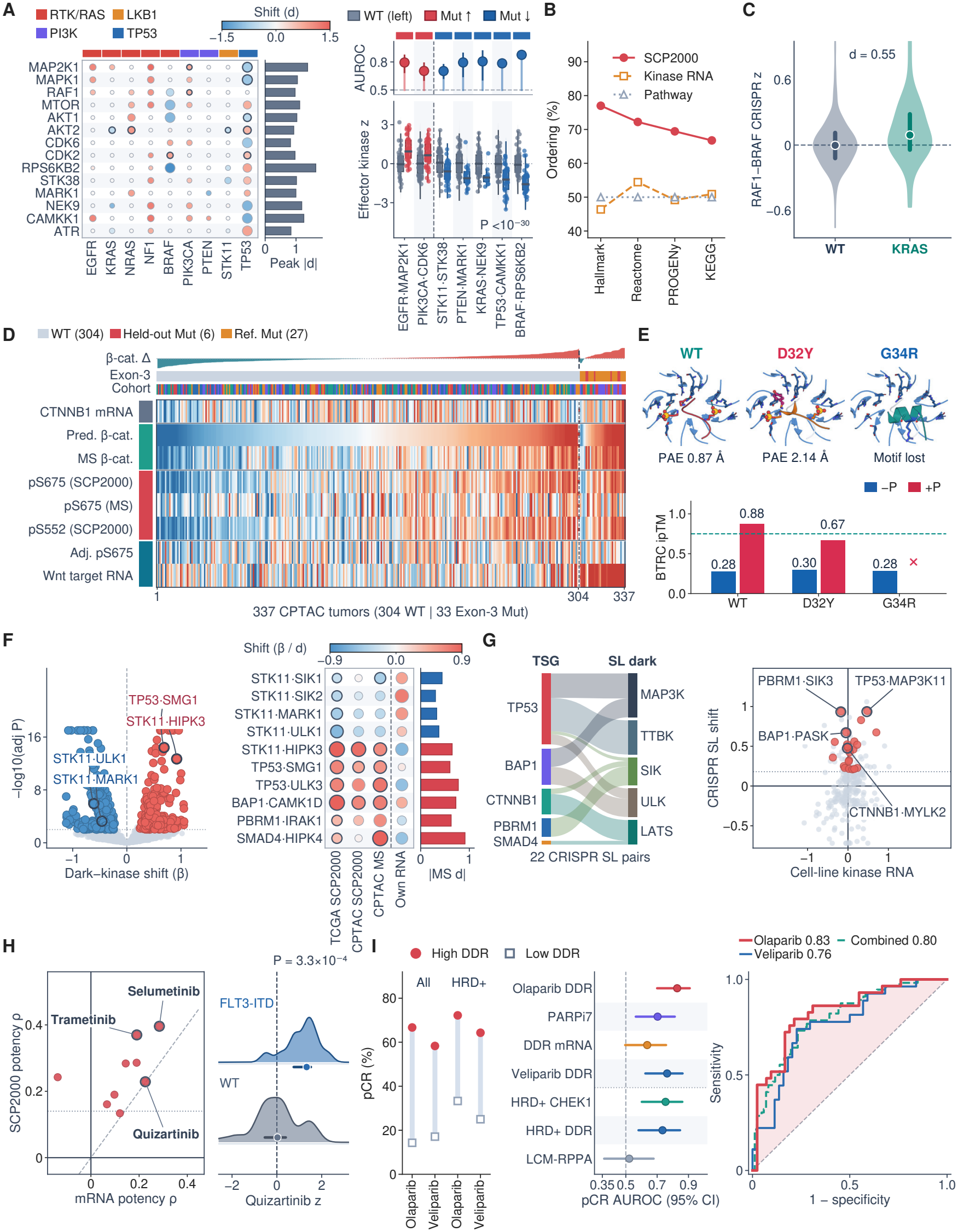
Driver mutations rewire kinase signaling and therapeutic dependencies. **(A)** Changes in effector kinase activity associated with recurrent driver mutations across cancer types. Left, 9 drivers in 4 pathways (RTK/RAS, PI3K, LKB1 and TP53) and 14 kinases with little change in mRNA (|Cohen’s d| < 0.30). Color indicates the largest lineage-adjusted effect, area denotes −log₁₀ q and a dark outline marks agreement with MS in held-out CPTAC tumors. Bars indicate peak |d|. Right, inferred activity in 2,930 TCGA tumors for 7 driver–kinase pairs. Stems show AUROCs and the upper strip indicates the direction of change (Mann–Whitney P < 10⁻⁴). **(B)** Percentage of paralog pairs for which the inferred activity ranking agreed with MS in CPTAC tumors outside the training set. Results are shown for four pathway collections (Hallmark 77%, Reactome 72%, PROGENy 69% and KEGG 67%), alongside pathway RNA scores (50%) and kinase mRNA (46%–54%). **(C)** Violin plots show the difference in CRISPR dependency between RAF1 and BRAF in 574 RAS/RAF wild-type and 111 *KRAS*-mutant, *BRAF* wild-type DepMap cell lines. Positive values indicate greater dependence on RAF1. **(D)** Profiles of 337 CPTAC tumors grouped by *CTNNB1* exon 3 genotype and ordered within groups by predicted β-catenin abundance. The upper track distinguishes wild-type tumors (304) from mutants in the development (6, Held-out Mut) and training (27, Ref. Mut) sets. Rows show *CTNNB1* mRNA, predicted and measured β-catenin abundance, phosphorylation at S675 and S552, predicted S675 phosphorylation adjusted for β-catenin abundance (Adj. pS675) and Wnt target expression. **(E)** Models of β-TrCP recognition of the β-catenin degron in the wild type, D32Y and G34R. Bars show mean interface confidence (ipTM) across five AlphaFold 3 samples per modeled state. The horizontal dashed line marks ipTM = 0.75. The cross denotes the phosphorylated G34R state omitted because of the predicted loss of the phosphorylation motif. See Figure S8C for models of C-terminal interactions with 14-3-3ζ. **(F)** Associations between tumor suppressor alterations and the inferred activity of 121 understudied kinases in 9,185 TCGA and 1,281 CPTAC tumors. Within each cancer type, models included co-mutations, tumor purity, parent protein abundance and kinase mRNA, with FDR control by paralog family. Left, effect size and adjusted P value for each association. Right, changes in inferred activity, substrate phosphorylation measured by MS and kinase mRNA for 10 driver–kinase pairs. Color and dot area show the direction and magnitude of the effect (β or Cohen’s d). Dark outlines denote P < 0.05 for inferred activity or MS. Bars show |d| for MS. **(G)** Candidate genotype-selective dependencies in 1,208 DepMap cell lines. Left, 22 driver–kinase pairs grouped for display under five representative kinase labels. Flow widths reflect the sum of dependency shifts in each group. Right, changes in kinase mRNA and CRISPR dependency for 254 candidate pairs. Highlighted pairs have a dependency shift > 0.18 and P < 0.05. **(H)** Ex vivo drug sensitivity in primary BeatAML specimens. Left, correlations with inferred target phosphorylation and target mRNA across 9 kinase inhibitors (median Spearman ρ = 0.24 and 0.14, respectively). Right, quizartinib sensitivity by *FLT3*-ITD status in 53 specimens (P = 3.3 × 10⁻⁴). **(I)** Response to olaparib plus durvalumab or veliparib plus carboplatin in I-SPY2 (71 patients per arm). Left, pCR rates by DDR score in each arm and in the subgroups with homologous recombination deficiency (HRD⁺, n = 36 and 56, respectively). Center, AUROCs and 95% CIs for pCR, including CHK1 phosphorylation measured by RPPA in microdissected tissue (n = 49). Right, ROC curves for the DDR score by arm and for both arms combined. See also Figures S8 and S9 and Table S3.

We then examined whether SCP2000 could distinguish the effects of a mutation on closely related kinases in the same pathway. Across 51 pathways from four curated collections, inferred phosphorylation identified which member of a paralog pair was more active by MS, including AKT1 versus AKT2 and MAPK1 versus MAPK3 (67%–77% concordance versus 50% for transcriptional pathway-activity scores; Figures 3B and S9B). Preferential activation of RAF1 over BRAF in *KRAS*-mutant tumors mirrored selective dependency on RAF1 across 685 DepMap CRISPR cell lines (Cohen’s d = 0.55; Figure 3C).

A mutation can also change a phosphosite signal by altering the lifetime of the protein that carries it. Mutations in the N-terminal degron of β-catenin were associated with increased phosphorylation hundreds of residues away at its C terminus, even though *CTNNB1* expression remained largely unchanged. Separating protein abundance from site-specific regulation clarified the origin of this distant signal. Among 337 tumors from five CPTAC cohorts^7^, those carrying *CTNNB1* exon 3 mutations (n = 33) exhibited higher predicted and measured β-catenin abundance together with higher Wnt target expression than wild-type tumors (n = 304). Total phosphorylation signals increased at both S552 and S675, yet both increases largely disappeared after adjustment for β-catenin abundance (Figure 3D; Table S3). To examine how individual exon 3 variants promoted stabilization, we scored 20 patient-derived mutations with the residue encoder, which pinpointed a loss of phosphorylation propensity at S33 and S37 within the degron recognized by β-TrCP (BTRC)^38^. Combining residue-encoder scoring with AlphaFold 3 structural modeling^36^ further distinguished two routes to degron escape. G34R reduced predicted degron phosphorylation, whereas structural modeling suggested that D32Y could impair β-TrCP binding even when S33 and S37 were phosphorylated (Figure 3E; Table S3).

Many kinases have only a handful of known substrates, leaving their roles in mutation-driven signaling changes poorly defined (Figure S8G). Combining substrate predictions from AlphaFold Kinome with SCP2000-inferred phosphorylation profiles, we extended our genotype–kinase analysis to 121 understudied kinases in TCGA. Evaluated against MS-measured substrate phosphorylation across 1,281 CPTAC tumors from 10 cancer types with matched whole-exome sequencing, inferred activities reached 82.2% directional agreement across the 90 MS-significant pairs (74/90 versus 50.0% for kinase mRNA; Figures 3F and S9E). In lung adenocarcinoma, for instance, *STK11* inactivation was associated with lower inferred activity across all 15 AMPK/CAMKL family members examined despite increases in *SIK1* and *SIK2* transcripts, accompanied by higher inferred HIPK3 activity (Figures 3F and S9E). If specific mutations render tumor cells more reliant on these kinases, depleting the corresponding kinase should have a greater impact on mutant cells. Testing 254 mutation–kinase pairs across 1,208 DepMap CRISPR cell lines nominated 22 candidate genotype-selective dependencies, including *PBRM1*–SIK3 and *TP53*–MAP3K11 (Figure 3G; Source Data Figure 3).

Mutation-driven changes in signaling networks can also shape tumor sensitivity to targeted therapy. In primary acute myeloid leukemias from BeatAML^39,40^, we linked patient genotype, target phosphorylation state, and ex vivo drug response: inferred target phosphorylation outperformed target mRNA across all nine evaluated kinase inhibitors (median Spearman ρ = 0.24 versus 0.14, reaching ρ = 0.37–0.40 for trametinib and selumetinib, P ≤ 1.3 × 10⁻¹⁰). Among 53 specimens tested with quizartinib, *FLT3*-ITD leukemias exhibited both elevated inferred FLT3 phosphorylation and greater drug sensitivity than wild-type samples (sensitivity P = 3.3 × 10⁻⁴; Figures 3H and S9G; Table S3).

For therapies targeting DNA repair, a tumor’s overall response to replication stress may reflect drug sensitivity more faithfully than the activity of any single target. We therefore examined the relationship between pretreatment DNA damage response (DDR) signaling in breast cancer and outcomes on PARP inhibitor–containing regimens. We averaged inferred phosphorylation across sites on ATM, ATR, CHEK1, CHEK2, and CDK2 to obtain a DDR score. In pretreatment biopsies from 142 patients in two I-SPY2 treatment arms (71 per arm), pathological complete response (pCR) was substantially more frequent in the high-DDR group than in the low-DDR group under both olaparib plus durvalumab (67% versus 14%) and veliparib plus carboplatin (58% versus 17%). In the pooled cohort, the DDR score predicted pCR more accurately than the published seven-gene transcriptomic PARPi7 signature^41^ (AUROC = 0.80 versus 0.70), significantly exceeded discrimination in the paclitaxel control arm lacking PARP or platinum therapy (n = 179, AUROC = 0.640, P = 0.026), and retained stratification within homologous-recombination-deficient tumors (Figures 3I, S9H, and S9I; Table S3).

### SCP2000 resolves signaling in single cells and tissue sections

Signaling differences observed in bulk tumor tissue can reflect either shifts in cellular composition or changes in activity within the same cell type^8,42^. To separate these two effects, we applied SCP2000 directly to single-cell transcriptomes from 297 cohorts, reconstructing phosphorylation signals within individual cell populations. Across 14,936 donor-by-cell-type profiles, inferred kinase activities distinguished related cell populations and functional states, separating cytotoxic T and natural killer cells from naive T cells, macrophages from monocytes, and myofibroblasts from resting fibroblasts (median within-cohort AUROCs of 0.841, 0.892, and 0.840; Figure 4A; Table S3).

**Figure 4.**
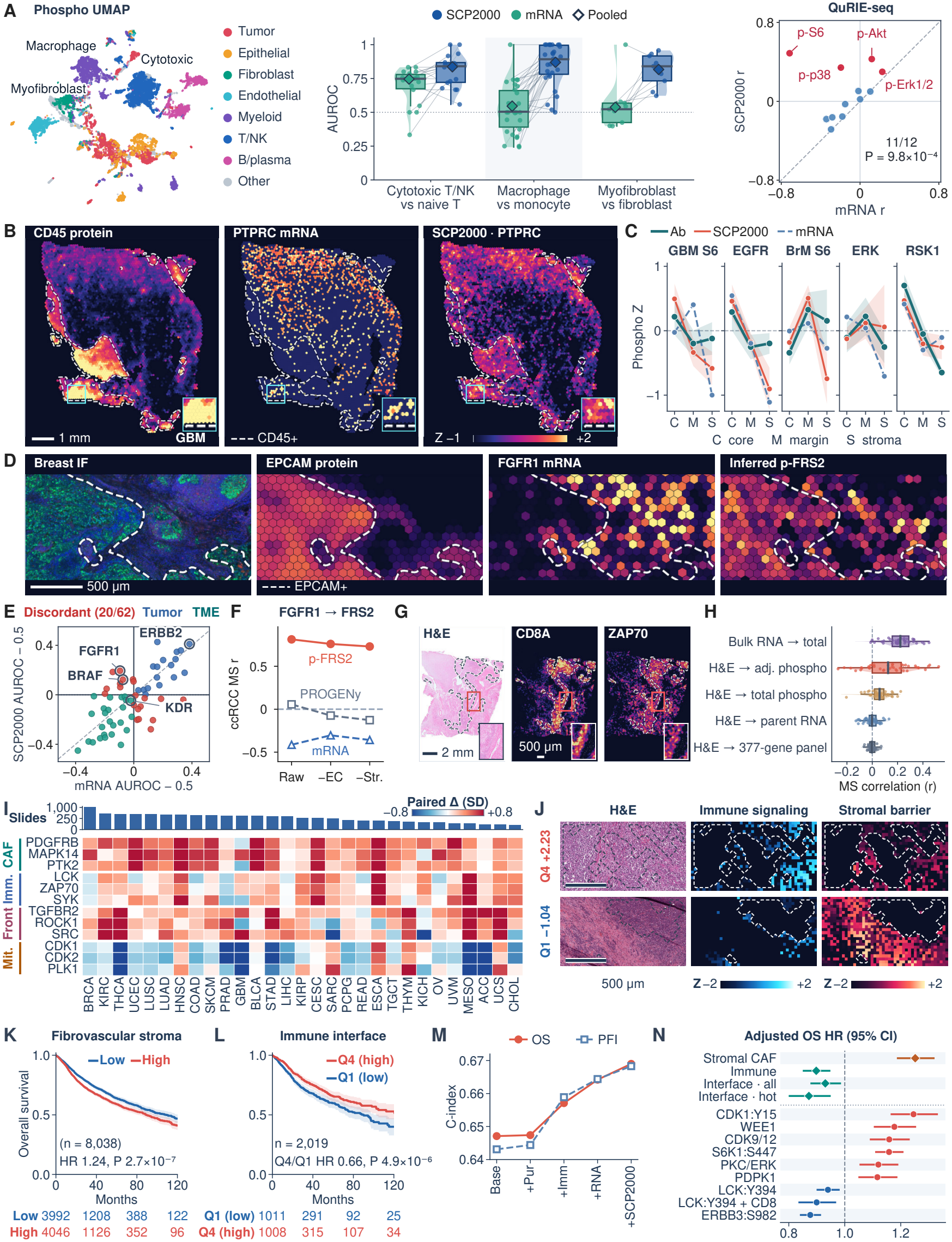
Cross-modal inference resolves compartment-specific signaling across single-cell, spatial, and histology data. **(A)** Left, UMAP of 14,936 donor-by-cell-type profiles from 297 cohorts, using 33,101 inferred total phosphosite signals. Colors show seven annotated lineages, with other profiles in gray. Center, paired AUROCs for cohorts with at least two profiles per class (18, 30 and 9 cohorts). Diamonds show pooled AUROCs across all cohorts containing both classes (19, 51 and 12). Right, each point compares the correlations of parent mRNA and residue-level SCP2000 predictions with a quality-controlled B cell receptor pathway phospho-antibody readout in QuRIE-seq across 77 micropools from 3,978 cells. SCP2000 ranks higher for 11 of 12 readouts (two-sided paired Wilcoxon P = 9.8 × 10⁻⁴; Source Data Figure 4). **(B)** GBM CytAssist section (5,756 spots). The same field shows measured CD45 protein, *PTPRC* mRNA and inferred PTPRC phosphorylation. Dashed contours mark CD45-positive regions. Cyan boxes mark the enlarged fields. **(C)** GeoMx spatial profiles of phospho-antibody signal, SCP2000 predictions, and mRNA across tumor core (C), margin (M) and stroma (S). Channels are S6 and EGFR in glioblastoma, S6 and ERK in brain metastasis and RSK1 in endometrial carcinoma. Shading shows standard errors. **(D)** Breast cancer CytAssist section (4,167 spots). Matched ductal fields show tissue fluorescence, EPCAM protein, *FGFR1* mRNA and inferred p-FRS2. Dashed contours mark EPCAM-positive ducts. **(E)** Each point represents one of 62 kinase targets in 22 pooled cohorts. Both axes show the AUROC minus 0.5 for distinguishing malignant cells from all tumor microenvironment (TME) cells. The horizontal axis uses target mRNA and the vertical axis uses inferred kinase activity. Positive values favor malignant cells. Red indicates opposite directions (9 upper left and 11 lower right), blue indicates concordant tumor enrichment (17) and green indicates concordant TME enrichment (25). **(F)** Correlation with MS-measured FRS2 S221 across 91 renal tumors. The three curves compare inferred phosphorylation across 42 FRS2 sites, PROGENy activity and *FGFR1* mRNA. Estimates are unadjusted, adjusted for endothelial markers and adjusted for both endothelial and stromal markers. **(G)** H&E image, CD8A protein staining and inferred ZAP70 activity in matched regions of a clear cell renal cell carcinoma. Phoenix inferred spatial gene expression from H&E, and SCP2000 used these estimates to infer kinase activity. The whole section contains 42,345 grid units (45 μm each). Boxes mark the invasive margin enlarged in the insets (1,682 grid units). Scale bars, 2 mm and 500 μm (Figure S11A). **(H)** Each point shows the correlation across measured sites within one of 84 tumors with paired histology and MS (median, 15,022 sites per tumor). Rows show total phosphorylation inferred from bulk RNA, protein-adjusted and total phosphorylation inferred from H&E, and two histology-based RNA comparators (parent gene and 377-gene panel). The paired Wilcoxon test compares protein-adjusted phosphorylation with parent mRNA inferred from the same images. **(I)** Within-slide differences in inferred kinase activity across 29 TCGA cancer types, ordered by H&E slide count. Bars show slide counts on a square-root scale. Colors indicate standardized paired differences for 12 distinct kinases. The contrasts compare juxtatumoral versus distal CAFs (7,552 pairs), immune cells at versus away from the tumor interface (8,962 pairs), and invasive fronts versus tumor cores (1,149 pairs). **(J)** Two stage III breast carcinomas with high immune infiltration. The same field in each row shows H&E, inferred immune activity at the interface (LCK, ZAP70, SYK, JAK2, RIPK2, TBK1) and stromal barrier signaling outside the tumor (PTK2, SRC, ROCK1, ROCK2, TGFBR2, PDGFRB), with the carcinoma boundary outlined. Top, TCGA-B6-A0RT (Q4, spatial boundary coupling score [SBCS] +2.23, 58.6% immune infiltration, event-free at 89.5 months). Bottom, TCGA-AR-A1AR (Q1, SBCS −1.04, 69.6% immune infiltration, progression at 8.8 months and death at 17.2 months). Signals are shown as breast cancer cohort Z scores in distinct cellular compartments on a 35-μm grid. Scale bar, 500 μm. **(K)** Overall survival by stage-matched dichotomized (high versus low) fibrovascular stromal activity in 8,038 TCGA patients. High versus low activity, univariable Cox HR = 1.24, two-sided log-rank P = 2.71 × 10⁻⁷. Shading indicates 95% CIs. **(L)** Overall survival by SBCS in immune-rich tumors. Of 3,901 patients, 2,019 are shown in the curves and risk table comparing the highest and lowest quartiles within cancer type and stage (Q4, 1,008 patients; Q1, 1,011 patients). The median split uses all 3,901 patients. Cox models were stratified by cancer type and stage. **(M)** Concordance indices for overall survival (OS, 5,256 tumors from 17 cancer types) and progression-free interval (PFI, 5,697 tumors from 19 cancer types). Starting with TNM stage, age and sex, successive Cox models add tumor purity, immune infiltration and proliferation, substrate mRNA scores and eight phosphorylation programs. The likelihood-ratio test in the text compares the last two OS models. **(N)** Multivariable-adjusted continuous (per-SD) HRs and 95% CIs for overall survival across TCGA cohorts. Upper rows show stage- and cancer-stratified models for fibrovascular stromal and immune ecotype activities (n = 8,038) and SBCS in both the full cohort (n = 8,038) and immune-infiltrated tumors (n = 3,901, adjusted for immune and stromal abundance and cellular contact). Lower rows show individual phosphosites (including LCK Y394 in n = 9,198 patients and in n = 5,256 patients with additional adjustment that includes CD8⁺ infiltration), kinases, and signaling programs. See also Figures S10 and S11 and Table S3.

To test whether sparse single-cell transcriptomes could capture changes at individual residues, we analyzed QuRIE-seq data pairing mRNA and intracellular phospho-antibody measurements in 3,978 B cells grouped into 77 micropools under B cell receptor stimulation and ibrutinib inhibition^43,44^. Across micropools, direct residue-level predictions tracked intracellular phospho-antibody measurements more closely than matched transcripts for 11 of 12 quality-controlled B cell receptor pathway readouts (paired Wilcoxon P = 9.8 × 10⁻⁴; Figure 4A). In individual cells, predictions adjusted for protein abundance outperformed matched transcripts for all 12 readouts and for 16 of the 18 readouts in the broader panel (Source Data Figure 4).

Spatial transcriptomics preserves the relative positions of cells within intact tissue, yet the transcripts detected at individual spots are often sparse. We used SCP2000 to infer phosphorylation from local gene expression and asked whether signaling activity could be recovered in regions where the target transcript itself went undetected. In a glioblastoma Visium CytAssist section where *PTPRC* transcripts went undetected in 80.3% of spots, inferred PTPRC phosphorylation clearly delineated CD45-positive immune infiltrates (r = 0.394 versus 0.014 for *PTPRC* mRNA; Figure 4B). Inferred phosphorylation across glioblastoma, brain metastasis, and endometrial carcinoma sections followed GeoMx phospho-antibody gradients from tumor core to stroma. Inferred AXL and TGFBR1 activities declined progressively with distance from *GAS6*-and *TGFB1*-rich ligand zones even across spots lacking detectable receptor transcripts (Figures 4C, S10A, and S10B).

Even when a receptor transcript was readily detected, its spatial distribution did not always coincide with that of receptor signaling. In breast tumor sections, for example, *FGFR1* transcripts accumulated in periductal stroma, whereas inferred phosphorylation of the proximal FGFR1 adaptor FRS2 localized to EPCAM-positive malignant epithelium (r = −0.29 and +0.36 with EPCAM protein, respectively; Figure 4D). To determine whether such compartment discordance was widespread across oncology targets, we compared malignant and microenvironmental cells across 22 single-cell tumor cohorts. Transcript abundance and inferred kinase activity favored opposite cellular compartments for 20 of 62 approved anticancer kinase targets (32.3%; Figure 4E). For FGFR1, replacing *FGFR1* mRNA with inferred activity reversed compartment enrichment and raised the AUROC for discriminating malignant cells from the microenvironment from 0.405 to 0.694. Consequently, elevated bulk *FGFR1* mRNA in whole-tumor biopsies can reflect stromal admixture rather than malignant signaling. To test how cellular admixture affects the assessment of FGFR1 signaling in intact tumors, we analyzed 91 clear cell renal cell carcinomas with paired MS measurements. After adjustment for endothelial and stromal cell abundance, SCP2000-inferred FRS2 phosphorylation remained strongly correlated with measured FRS2 S221 (partial r = 0.730), whereas bulk *FGFR1* mRNA correlated inversely (partial r = −0.358; Figure 4F).

Despite the diverse tissue architectures of human tumors, four recurrent signaling niches emerged across 8,116 tissue regions from 186 spatial transcriptomic cohorts, corresponding to proliferating tumor cells, malignant epithelium with active receptor tyrosine kinase signaling, immune infiltrates, and fibrovascular stroma (Figures S11F and S11G; Table S3). The spatial arrangement of these niches provided a basis for examining how tissue architecture relates to patient outcomes.

### Routine histology extends spatial signaling analysis to clinical cohorts

Many clinical cohorts with long-term follow-up retain routine H&E slides but lack spatial RNA measurements. To extend spatial signaling analysis to these clinical cohorts, we combined Phoenix^45^, which infers gene expression from tissue morphology using DINOv2 features^46^, with SCP2000 to reconstruct virtual spatial phosphorylation maps directly from routine H&E slides. In a clear cell renal cell carcinoma section paired with 27-plex Xenium protein immunofluorescence across 42,345 grid units, H&E-inferred ZAP70 activity localized to CD8A-positive T cell zones (whole-slide r = 0.62, invasive margin r = 0.71; Figures 4G and S11A). Across 2,277 paired tumors from four cancer types, phosphorylation profiles inferred from histology slides agreed closely with those inferred from matched bulk transcriptomes (median r = 0.802–0.858; Figure S11B). In 84 CPTAC tumors with paired MS measurements, H&E-based predictions recovered within-tumor variation in protein-adjusted phosphorylation across a median of 15,022 sites per tumor more accurately than histology-imputed parent mRNA (paired Wilcoxon P = 5.6 × 10⁻⁹; Figure 4H) and tracked inter-patient differences in kinase activity more closely than kinase mRNA (top 15–50 variable kinases, median r = 0.221–0.321 versus 0.122– 0.229; Figures S11C–S11E; Table S3).

We extended this analysis to 9,544 TCGA H&E slides spanning 32 cancer types. Paired regional comparisons within tumors across 29 cancer types revealed a conserved spatial transition from mitotic signaling (CDK1, CDK2, and PLK1) in the tumor core to adhesion and tissue-remodeling pathways (ROCK1, SRC, and TGFBR2) at the invasive front. Along this boundary, fibroblasts adjacent to malignant cells exhibited higher inferred PDGFRB, MAPK14, and PTK2 activity than distant stroma, whereas interface immune kinase activities (LCK, ZAP70, and SYK) varied substantially within and across cancer types (Figure 4I).

Tumors with similar degrees of immune infiltration differed in the signals active where immune cells met the tumor. We reasoned that even in heavily infiltrated tumors, the activation of immune cells contacting malignant epithelium could be shaped by adjacent stroma. We therefore defined a spatial boundary coupling score (SBCS) by subtracting adhesion and TGF-β signaling in adjacent stroma from immune kinase activity at the tumor margin to quantify their relative strength. Two stage III breast tumors illustrated how boundary signaling diverged from bulk infiltration counts (Figure 4J). In one tumor, immune kinase activity closely tracked the epithelial border while adjacent stromal signaling remained weak (SBCS +2.23), and the patient remained event-free for 89.5 months. Conversely, the second tumor harbored an even higher overall fraction of infiltrating immune cells (69.6% versus 58.6%), yet fibrotic and adhesion signaling dominated the epithelial interface (SBCS −1.04) and the patient experienced disease progression at 8.8 months.

Among the four spatial signaling niches identified above, we first examined how fibrovascular stroma related to patient survival. Across 8,038 stage-matched TCGA patients, stronger fibrovascular stromal signaling was associated with shorter overall survival (OS; HR = 1.24, log-rank P = 2.71 × 10⁻⁷; Figure 4K). In 3,901 highly immune-infiltrated tumors stratified by cancer type and stage, patients in the highest SBCS quartile survived significantly longer than those in the lowest quartile (n = 2,019, HR = 0.66, P = 4.86 × 10⁻⁶; Figure 4L).

We assessed the prognostic value of signaling at two spatial scales. At the whole-tumor level, we tested whether the eight signaling programs identified in the atlas (Figure 1I) added information beyond clinical and transcriptional features. Adding these programs improved models of overall survival in 5,256 tumors (8-df likelihood-ratio χ² = 35.31, P = 2.35 × 10⁻⁵) and progression-free interval in 5,697 tumors (Figure 4M). Individual kinase associations with survival were also observed in 4,589 patients from SCAN-B, CGGA, and IMvigor210^47–49^ (Figure S10F). Higher LCK Y394 phosphorylation also remained associated with longer survival after adjustment for CD8⁺ T cell infiltration^50^ (HR = 0.90, P = 0.0034; Figure 4N).

Among the 3,901 immune-infiltrated tumors, even when immune and stromal cell abundance and proximity were comparable, patients with stronger relative immune signaling at the tumor margin had longer overall survival (HR = 0.87, P = 0.0011; Figures 4N and S11G; Table S3). The spatial maps thus distinguished tumors with similar immune infiltration by the signaling activity at their margins.

### SCP2000 transfers from human tumors to healthy tissues and mouse models of disease

Many kinases targeted by cancer therapies also support normal tissue function. We applied SCP2000, trained on human cancer and cellular perturbation data, directly to healthy human cells to ask how basal target activity across tissues shapes drug toxicity, mapping target phosphorylation for 83 FDA-approved kinase inhibitors across 5,686 cell-type profiles from 292 healthy donors and 155 normal cell types in the Human Protein Atlas^51^. To test whether basal signaling predicted clinical toxicity, we compared these maps against 1.37 million FDA Adverse Event Reporting System (FAERS) reports, SIDER 4.1, and 78 drug labels^52^ (Figures 5A and 5B; Table S4). Across 468 drug–organ pairs, mean label-reported adverse event incidence more than doubled from the lowest to the highest quintile of inferred target activity (16.4% to 33.9%, compared with 17.5% to 25.4% across quintiles of target mRNA; Figure 5B). Across the six on-target kinase toxicity axes (excluding the metabolic hepatotoxicity reference), basal target phosphorylation in the matched normal cell lineage discriminated clinical toxicities more accurately than target mRNA and mismatched cell types, reaching AUROC = 0.782 versus 0.517 for vascular endothelial hypertension, a mean AUROC of 0.810 (median 0.839) across characteristic dose-limiting toxicities within clinical indications, and nearly doubled correlation with FAERS log₂ reporting odds ratios (mean ρ = 0.306 versus 0.179; Figures 5B, S12C–S12G, and S13A–S13D; Table S4).

**Figure 5.**
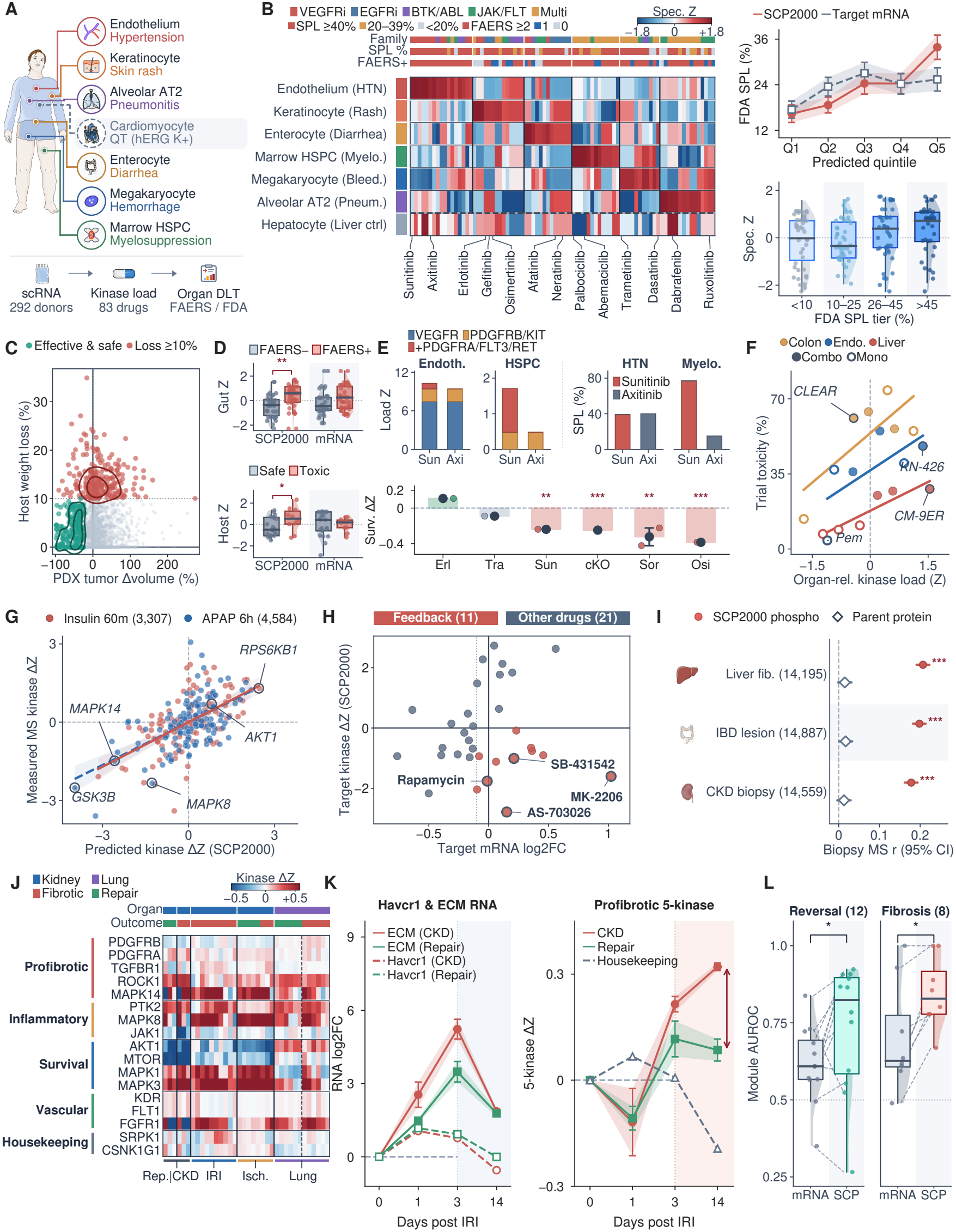
Cell-type-specific signaling explains organ toxicities and distinguishes fibrosis from tissue repair. **(A)** Overview of the analysis linking kinase activity in healthy cells to organ toxicity. We compared the targets of 83 FDA-approved kinase inhibitors across 5,686 profiles from 292 healthy donors and 155 normal cell types in the Human Protein Atlas with 1.37 million FAERS reports and 78 FDA drug labels. The diagram links six cell types to adverse events and shows the cardiomyocyte hERG channel and QT interval as a control. **(B)** Left, standardized target activity for 83 inhibitors across cell types. Top tracks indicate drug family, adverse event incidence in FDA Structured Product Labeling (SPL) and the number of organs with a FAERS signal. Right, mean incidence by predicted quintile for 468 drug–organ pairs (top, ± SEM) and target activity by incidence category (bottom). **(C)** Tumor volume change and host weight loss in 1,847 xenograft models from 4,705 mice treated with 31 regimens. Contours show the density of models with tumor regression and less than 10% weight loss (green) or at least 10% weight loss (red). **(D)** Target activity and target mRNA in enterocytes by FAERS reporting of diarrhea or colitis for 83 drugs (top) and in mouse organs by median weight loss for 31 regimens (bottom, cutoff 2.5%). *P < 0.05 and **P < 0.01 by two-sided Mann–Whitney U test. **(E)** Top, contributions of VEGFR, KIT, FLT3 and RET to target load in microvascular endothelium and bone marrow hematopoietic stem and progenitor cells (HSPCs) for sunitinib and axitinib. Adjacent bars show label-reported hypertension incidence and the maximum reported incidence among myelosuppression-related adverse events. Bottom, changes in inferred survival signaling in mouse hearts after drug treatment and in skin after epidermal *Egfr* deletion (cKO), each relative to its matched control. Points represent cohort contrasts and bars show their means. **(F)** Adverse event incidence versus standardized kinase load in each organ. Filled circles show combination therapies in KEYNOTE-426, CheckMate 9ER and CLEAR. Open circles show axitinib, cabozantinib and pembrolizumab alone. Lines show linear fits within organs (Figure S13F). **(G)** Each point represents a kinase. Inferred changes in activity are plotted against changes estimated by MS after insulin stimulation of mouse liver (60 min, 117 kinases, 3,307 sites) or acetaminophen treatment of mouse kidney (6 h, 129 kinases, 4,584 sites). Lines show linear fits and shading indicates confidence bands. **(H)** Changes in target mRNA and inferred kinase activity in 32 mouse cohorts. Red marks 11 cohorts in which activity decreased while target mRNA remained near baseline or increased (log₂ fold change ≥ −0.10, dotted line). **(I)** Correlations with phosphorylation measured by MS in human biopsies of liver fibrosis, inflammatory bowel disease and chronic kidney disease. Circles show predictions from mouse injury models and diamonds show measured human parent protein abundance. Bars indicate Fisher-transformed 95% CIs for Pearson r. ***P < 0.001. **(J)** Activity of 17 kinases across 36 sampling conditions in mouse models of kidney and lung injury. Columns represent sampling times after injury or durations of renal ischemia (16–30 min). The upper tracks identify the organ and whether injury progressed to fibrosis or resolved. **(K)** Renal ischemia–reperfusion injury in mice (GSE180420). Left, expression of *Havcr1* and a five-gene extracellular matrix (ECM) signature. Right, inferred activity of the remodeling module and two reference kinases (SRPK1 and CSNK1G1). Small points represent individual mice. Shading indicates SEM across mice (six shared controls at baseline and two mice per group on each of days 1, 3, and 14). **(L)** Paired AUROCs for kinase mRNA and inferred activity. Left, 12 vehicle-controlled antifibrotic treatment arms (Figure S14E). Right, discrimination between fibrotic and control tissues in eight cohorts comprising 341 mice. Lines connect estimates from the same arm or cohort. In (B), (D) and (L), boxes indicate the median and IQR, with whiskers extending up to 1.5 × IQR. In (L), *P < 0.05 by two-sided paired Wilcoxon test. See also Figures S12–S14 and Table S4.

Mouse studies provide extensive drug-intervention data in which antitumor efficacy and normal-tissue toxicity can be observed together. Exploiting conserved protein sequences and phosphorylation sites between humans and mice, we transferred SCP2000 directly to mouse tissues without retraining. In the Novartis patient-derived xenograft (PDX) collection, this allowed us to simultaneously analyze tumor response and host toxicity across 4,705 mice, yielding paired tumor-volume and body-weight records across 1,847 tumor–host models and 31 small-molecule regimens (Figure 5C). For regimens causing at least 2.5% median net weight loss, inferred target activity in mouse host organs distinguished toxic regimens far more accurately than host target mRNA (AUROC = 0.700 versus 0.424). Similarly, across all 83 clinical inhibitors, basal target activity in human enterocytes identified drugs associated with diarrhea or colitis where target mRNA remained near chance (AUROC = 0.738 versus 0.505; Figures 5D, S12A, and S12D).

To examine how related inhibitors diverge in toxicity across cell lineages, we compared sunitinib with the more selective VEGFR inhibitor axitinib. In microvascular endothelium, both drugs showed comparable target activity, consistent with their similar label-reported incidences of hypertension (39% versus 40%). By contrast, the two drugs diverged sharply in bone marrow hematopoietic progenitors. Sunitinib additionally inhibits KIT and RET, which are active in these cells, giving it a higher sum of inferred phosphorylation across its inhibited targets than axitinib. This difference matches the gap in maximum label-reported incidence across myelosuppression-related adverse events for the two drugs (77% versus 15%; Figure 5E). Whereas basal target activity in normal tissues indicates which cells are likely to be affected, serial post-dose measurements reveal how the signaling pathways supporting their survival respond. In mouse hearts, cardiotoxic inhibitors including trametinib, sunitinib, sorafenib, and osimertinib reduced inferred pro-survival kinase activity, whereas cardiac-sparing erlotinib preserved it, mirroring survival-signaling loss in *Egfr*-deleted epidermis (Figure 5E).

Beyond monotherapy, kinase inhibitors are frequently combined with immune checkpoint blockade, exposing healthy organs simultaneously to target inhibition and immune-mediated inflammation. We therefore asked whether integrating both mechanisms could account for adverse event rates in clinical combination trials. Combining basal target phosphorylation in normal cells with checkpoint-associated inflammatory kinase activity tracked adverse event incidences across three phase 3 combinations (KEYNOTE-426, CheckMate 9ER, and CLEAR) and three monotherapies (n = 6 regimens per organ) in the liver (r = 0.912, P = 0.011) and showed positive trends in the colon (r = 0.739, P = 0.093) and vasculature (r = 0.675, P = 0.14; Figures 5F and S13F; Methods).

Cross-species transfer also enabled us to leverage mouse perturbation studies to examine disease processes that are difficult to monitor serially in human tissues. We first compared signaling activity between humans and mice under basal physiology, drug treatment, and tissue injury. Seven of the eight signaling programs in the human atlas retained their organ-specific distributions in mice (Figure S14B). In the liver and kidney experiments introduced in Figure 1E, inferred kinase responses to insulin and acetaminophen agreed with estimates from MS measurements of 7,891 orthologous sites (Figures 5G and S14H). Across all 32 small-molecule mouse dosing cohorts, inferred activity nearly tripled top-10% recovery of the inhibited target kinases relative to target mRNA (43.8% versus 15.6%; Table S4), as target transcripts remained stable or rose while inferred activity fell in 11 cohorts. Accordingly, in the 15 treatment arms with little or no decline in target mRNA, inferred activity markedly outperformed target expression in identifying the inhibited kinases (AUROC = 0.829 versus 0.372; Figures 5H and S14C). In human biopsies across liver fibrosis, inflammatory bowel disease, and chronic kidney disease, measured phosphosite changes aligned more closely with orthologous mouse injury predictions than with human parent-protein abundance (Figure 5I; Table S4).

Following tissue injury, both normal repair and progressive fibrosis begin with extracellular matrix deposition. Whether these outcomes diverge may depend on whether the signals that initiate remodeling resolve once the initial insult subsides. Across 36 conditions in four mouse models of kidney and lung injury, we examined 17 kinases and identified a remodeling module comprising PDGFRB, PDGFRA, TGFBR1, ROCK1, and MAPK14 (Figure 5J). We followed this module after renal ischemia and reperfusion, where brief ischemia led to repair and prolonged ischemia to fibrosis. In both groups, *Havcr1* expression peaked on day 1 and matrix gene expression peaked on day 3 before falling to similar levels by day 14. Yet as matrix gene expression converged, the signaling trajectories diverged: from day 3 to day 14, inferred remodeling activity declined in recovering kidneys but continued to rise in kidneys progressing to fibrosis (Figures 5K and S14D, Table S4).

To test whether this remodeling module generalized beyond renal ischemia, we examined eight independent murine fibrosis cohorts comprising 341 mice, in which it distinguished fibrotic from control tissues more accurately than expression of the corresponding kinase genes (median AUROC = 0.828 versus 0.627; Figure 5L; Table S4). Across 12 vehicle-controlled antifibrotic treatment arms, the median AUROC for detecting reversal of disease-associated signaling was 0.825 for inferred kinase activity versus 0.609 for kinase mRNA (paired Wilcoxon P = 0.034; Figure S14E; Table S4), with inferred kinase activity capturing responses to effective interventions such as tofacitinib, rapamycin, and nintedanib (Figure 5L).

### Pretreatment phosphorylation profiles stratify treatment outcomes in randomized clinical trials

In the patient cohorts analyzed above, tumor signaling states tracked closely with disease progression and survival. Randomized clinical trials allowed us to ask further whether patients with distinct signaling states derive different degrees of benefit from different treatment regimens. In the phase 3 JAVELIN Renal 101 trial of advanced clear cell renal cell carcinoma, both regimens inhibited angiogenesis, but only avelumab plus axitinib also blocked PD-L1^53^. We therefore asked whether the balance between immune and angiogenic signaling influenced the benefit of the combination relative to sunitinib (Figure 6A).

**Figure 6.**
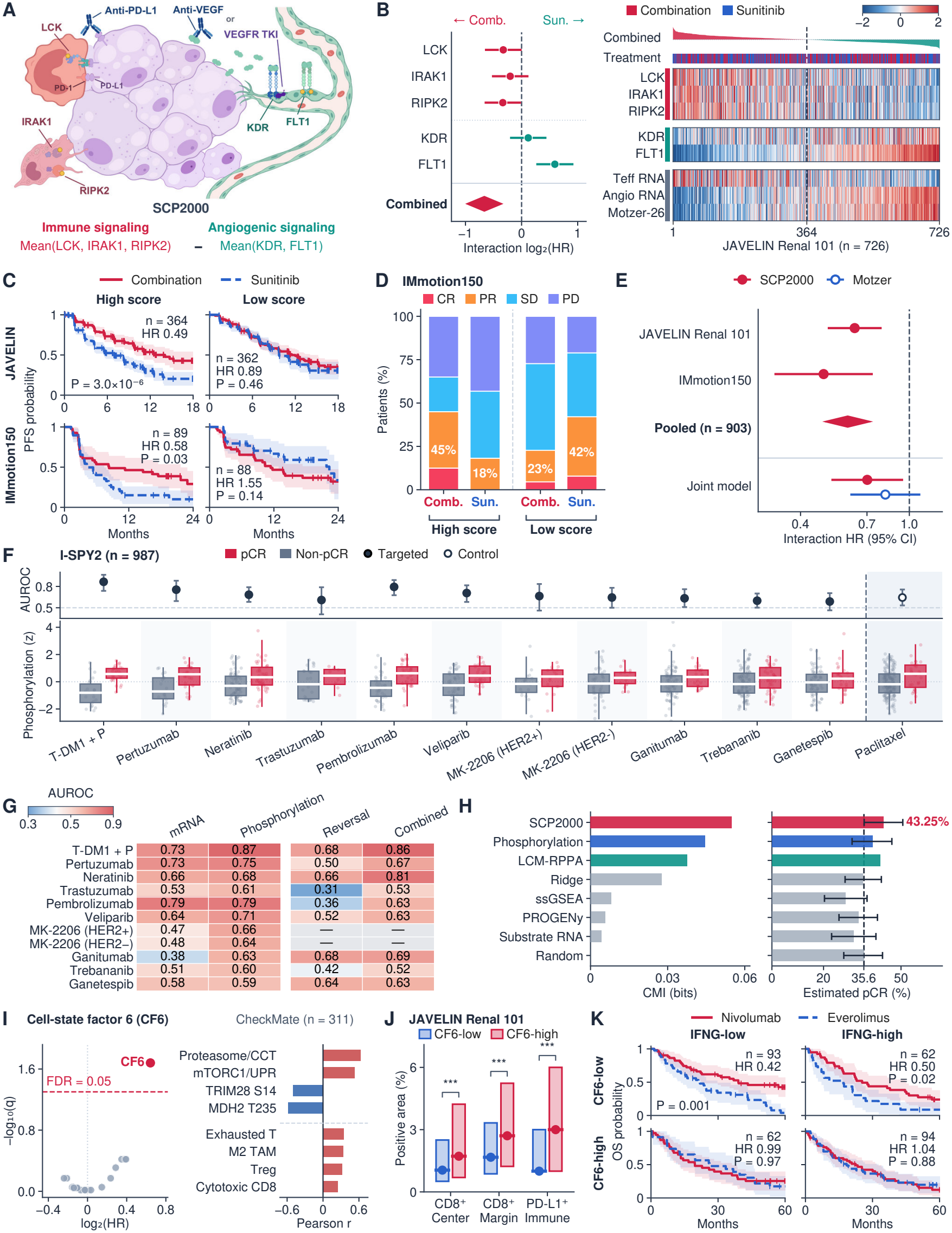
Phosphorylation states distinguish treatment responses across randomized cancer trials. **(A)** Immune and angiogenic signaling in renal cell carcinoma. PD-L1 blockade was combined with a VEGFR inhibitor in JAVELIN Renal 101 and a VEGF-neutralizing antibody in IMmotion150. **(B)** JAVELIN Renal 101 (n = 726). Left, treatment interactions for individual kinases and the combined score. Bars show 95% CIs. Right, pretreatment profiles and RNA signatures ordered by score. Each column represents a patient. The dashed line separates the groups defined by the training-fold median (Figure S15A). **(C)** Progression-free survival by score group in JAVELIN Renal 101 (avelumab plus axitinib versus sunitinib) and IMmotion150 (atezolizumab plus bevacizumab versus sunitinib). IMmotion150 used its own median cutpoint. HRs and log-rank P values compare treatments within each group. Shading indicates 95% CIs. **(D)** RECIST responses in IMmotion150 (84 high-score and 82 low-score patients). Percentages indicate objective response (complete plus partial response, CR + PR). SD, stable disease; PD, progressive disease. **(E)** Treatment-interaction HRs per SD of the score or the Motzer Teff–Angio26 signature. The pooled analysis includes 903 patients and is stratified by trial. The joint model includes both predictors. Bars show 95% CIs (Figure S16A). **(F)** I-SPY2 pretreatment pathway scores by pCR across 11 targeted arms and paclitaxel controls. Upper points show AUROCs with 95% CIs. Each lower point represents one patient. Boxes show medians and IQRs, with whiskers extending up to 1.5 × IQR. T-DM1 + P, T-DM1 plus pertuzumab. The trebananib group includes regimens with and without trastuzumab. **(G)** AUROCs for pCR by treatment arm. Columns show target gene expression (mRNA), inferred pathway phosphorylation (Phosphorylation), reversal of a matched perturbation signature (Reversal), and the combined phosphorylation and reversal score (Combined). Dashes indicate estimates available only for the two MK-2206 arms pooled in Table S5. Values are rounded to two decimal places. **(H)** Left, conditional mutual information (CMI) with pCR given hormone receptor status, HER2 status, and PAM50 subtype. Right, estimated pCR rates (%) across the eligible targeted population (n = 808; vertical dashed line marks the 35.6% observed trial rate; n = 560 for the laser-capture microdissection RPPA subset, whose observed subset pCR rate was 40.7%; percentage-point gains over each cohort’s baseline in Figure S15G). Error bars indicate 95% bootstrap CIs where available. **(I)** Discovery and biological correlates of cell-state factor 6 (CF6) in CheckMate 009, 010, and 025 (n = 311). Left, treatment-interaction screen across all 22 latent cell-state factors (Benjamini–Hochberg FDR; horizontal dashed line at FDR = 0.05; CPTAC proteomic validation in Figure S16F). Right, Pearson correlations of CF6 with proteostasis/stress and immune-microenvironment signatures and inferred phosphorylation at TRIM28 S14 and MDH2 T235. **(J)** Immunohistochemical staining by CF6 group in JAVELIN Renal 101. Points and boxes show medians and IQRs for CD8⁺ area in the tumor center (n = 686) and invasive margin (n = 319) and for PD-L1⁺ immune cell area (n = 726). ***P < 0.001, two-sided Mann–Whitney test. **(K)** Overall survival on nivolumab or everolimus in the pooled CheckMate cohort, stratified at the medians of *IFNG* expression and CF6. Shading indicates 95% CIs. HRs and log-rank P values compare treatments within strata. See also Figures S15–S17 and Table S5.

To measure the relative strength of immune and angiogenic signaling, we selected five kinases involved in T cell or innate immune signaling and three angiogenic receptors from a panel of 29 candidate kinases. Five of these eight kinases (LCK, IRAK1, RIPK2, KDR, and FLT1) accounted for 60 phosphorylation sites in our 133,113-site reference catalog (Figures 6B and S15A). We subtracted the mean inferred phosphorylation of KDR and FLT1 from that of LCK, IRAK1, and RIPK2, so that higher scores reflect stronger immune relative to angiogenic signaling. Across 726 patients, higher scores were associated with greater progression-free survival (PFS) benefit from the combination relative to sunitinib (interaction HR = 0.631, P = 3.00 × 10⁻⁵). In fivefold cross-validation, median PFS was 14.1 versus 6.9 months in the high-score group (HR = 0.493) and 11.5 versus 9.7 months in the low-score group (HR = 0.894, out-of-fold interaction P = 0.0039; Figures 6B and 6C).

In IMmotion150, both components of the combination differed from those in JAVELIN Renal 101. The checkpoint inhibitor was atezolizumab, and the antiangiogenic strategy shifted from receptor inhibition with axitinib to VEGF neutralization with bevacizumab. In the 177 patients from this phase 2 comparison^54^, higher scores again identified patients with greater PFS benefit from the combination over sunitinib (interaction HR = 0.486, P = 4.41 × 10⁻⁴; Figures 6C and 6E). Among 166 response-evaluable patients, objective response rates favored the combination in the high-score group (45.0% versus 18.2%) and sunitinib in the low-score group (22.7% versus 42.1%; Figure 6D).

In the pooled analysis of 903 patients, the score predicted differential benefit from combination therapy (interaction HR = 0.595, P = 1.1 × 10⁻⁷). The interaction persisted (HR = 0.70, P = 0.0176; Figure 6E and Table S5) when we modeled the score together with the published 26-gene effector T cell and angiogenesis transcriptomic signature^53^ (Motzer Teff–Angio26). The association held across score thresholds and after adjustment for clinical risk, PD-L1 status, and angiogenesis and T cell signatures (Figures S16A and S16B). In both trials, the score yielded greater estimated net benefit than the Motzer signature across clinically relevant decision thresholds (Figure S16I).

Both of the trials above combined immune checkpoint blockade with antiangiogenic therapy. To evaluate the two signaling axes separately against their corresponding therapies, we next analyzed patients treated with immunotherapy or antiangiogenic therapy alone. In CheckMate 025, which contained no antiangiogenic agent, we used phosphorylation of LCK, a proximal kinase in T cell receptor signaling, to reflect immune signaling. In this phase 3 trial^55^ (n = 250), higher LCK phosphorylation was associated with greater relative PFS benefit from nivolumab over everolimus after risk adjustment (interaction HR = 0.678, P = 0.0097, Figure S16A and Table S5). We examined the vascular component separately in three cohorts receiving first-line sunitinib, where higher inferred signaling across the vascular receptors KDR, FLT1, and TEK predicted longer PFS (n = 514, continuous HR per SD = 0.715, Figure S16D and Table S5). Consistent with receptor-level specificity, in the phase 3 ICON7 ovarian cancer trial—where bevacizumab neutralizes the extracellular VEGF ligand rather than directly inhibiting intracellular receptor kinase domains—the benefit of adding bevacizumab to chemotherapy did not vary significantly with KDR and FLT1 phosphorylation^56^ (n = 380, Figure S16C and Table S5).

In the adaptive phase 2 breast cancer trial I-SPY2, we analyzed pretreatment biopsies from 808 patients in 11 targeted arms and 179 paclitaxel controls^41^ (Figure 6F). For each regimen, we compared phosphorylation in the targeted pathway with expression of the target genes. Inferred pathway phosphorylation achieved higher pCR discrimination (AUROC) than target gene expression in each of the 11 targeted arms (Figure 6G and Table S5). Splitting each arm at its median phosphorylation score produced the largest difference in pCR rates with T-DM1 plus pertuzumab (84.6% versus 30.8%, AUROC = 0.865), alongside 65.7% versus 23.5% with pembrolizumab (Figures S17C and S17D; Table S5).

Even when targeting the same pathway, different drugs can affect downstream signaling networks differently. We reasoned that drugs capable of reversing abnormal phosphorylation states in a patient’s tumor might be more effective. We therefore compared each patient’s pretreatment phosphorylation profile against drug-induced phosphorylation shifts inferred from compounds profiled in Tahoe-100M and sci-Plex3, using a reversal score that also tracked drug sensitivity across CCLE screens (Figures S17F and S17G; Methods). In the I-SPY2 neratinib arm, combining reversal scoring with pathway phosphorylation increased the pCR AUROC from 0.684 to 0.806 (Figure 6G; Table S5). The regimen scores retained predictive information for pCR within hormone receptor, HER2, and PAM50 strata across the 808 targeted-arm patients (Figure S17E; Table S5). In a retrospective doubly robust counterfactual analysis, integrating perturbation-reversal and baseline pathway scores—unlike baseline pathway scoring alone— yielded an estimated pCR rate of 43.3% when assigning each patient to the highest-scoring eligible regimen, a gain of 7.6 percentage points over the observed rate (95% CI, 1.0–14.8; Figures 6H, S15G, and S17A–S17D; Table S5).

The pathways targeted by a drug explain only part of the variation in response. We asked whether the cell-state encoder had learned to recognize other tumor states associated with treatment benefit. We extracted 22 features from the cell-state representations of 1,890 training tumors to capture distinct cellular states learned during phosphorylation prediction, and then tested their associations with treatment benefit in pretreatment biopsies (Methods).

In 311 patients from CheckMate 009, 010, and 025^55^, we tested whether the relative OS benefit of nivolumab over everolimus varied with each feature. Of these 22 features, only cell-state factor 6 (CF6) showed a significant interaction with treatment at 5% FDR (Figures 6I and S16E). The interaction persisted in the randomized CheckMate 025 trial alone (n = 250, interaction HR = 1.522, P = 0.0037). In the pooled cohort, median OS was 16.4 months longer with nivolumab than with everolimus in the CF6-low group (HR = 0.473) and similar between treatments in the CF6-high group (HR = 1.006, Figure S16F and Table S5).

The limited relative benefit of nivolumab in CF6-high tumors was striking given their extensive immune infiltration. We examined the biology of this state by comparing CF6 with protein abundance and phosphorylation measured by MS in the held-out CPTAC cohort of 793 tumors (Figure S16F). In the pooled CheckMate renal carcinoma cohort, CF6-high tumors exhibited elevated proteasome and chaperonin expression, mTORC1 signaling, and unfolded protein response signatures^57^, together with enrichment of exhausted T cells, regulatory T cells, and M2 macrophages (Figures 6I and S16F). Immunohistochemistry in JAVELIN Renal 101 showed greater CD8⁺ T cell area in the tumor center and invasive margin and greater PD-L1⁺ immune cell area in this group (Figure 6J). Even among tumors with high *IFNG* expression, CF6 continued to distinguish the survival benefit of nivolumab relative to everolimus (Figure 6K). Higher CF6 was associated with poorer survival in patients receiving immune checkpoint or VEGFR-targeted therapy, whereas this association was attenuated in patients receiving everolimus (Table S5). Given the active mTORC1 signaling in these tumors, we speculate that tumor cells experiencing proteotoxic stress may be particularly sensitive to mTORC1 inhibition.

### Inferred phosphorylation identifies druggable targets missed by mRNA expression

In randomized clinical trials, target phosphorylation identified treatment responders more accurately than target gene expression. We therefore examined when target expression diverges from signaling activity and how these discrepancies affect the identification of therapeutic targets. Across 1,478 primary CPTAC tumors from 12 cancer types^7^, at least 35% of tumors with high receptor mRNA showed below-average receptor phosphorylation for 28 of 29 evaluable receptor tyrosine kinases (Figures 7A and S20B). By integrating proteogenomic, spatial, pharmacological, and clinical datasets, we identified three recurring mechanisms that uncouple target expression from signaling activity: ligand availability, transcriptional feedback, and the cellular distribution of signaling.

**Figure 7.**
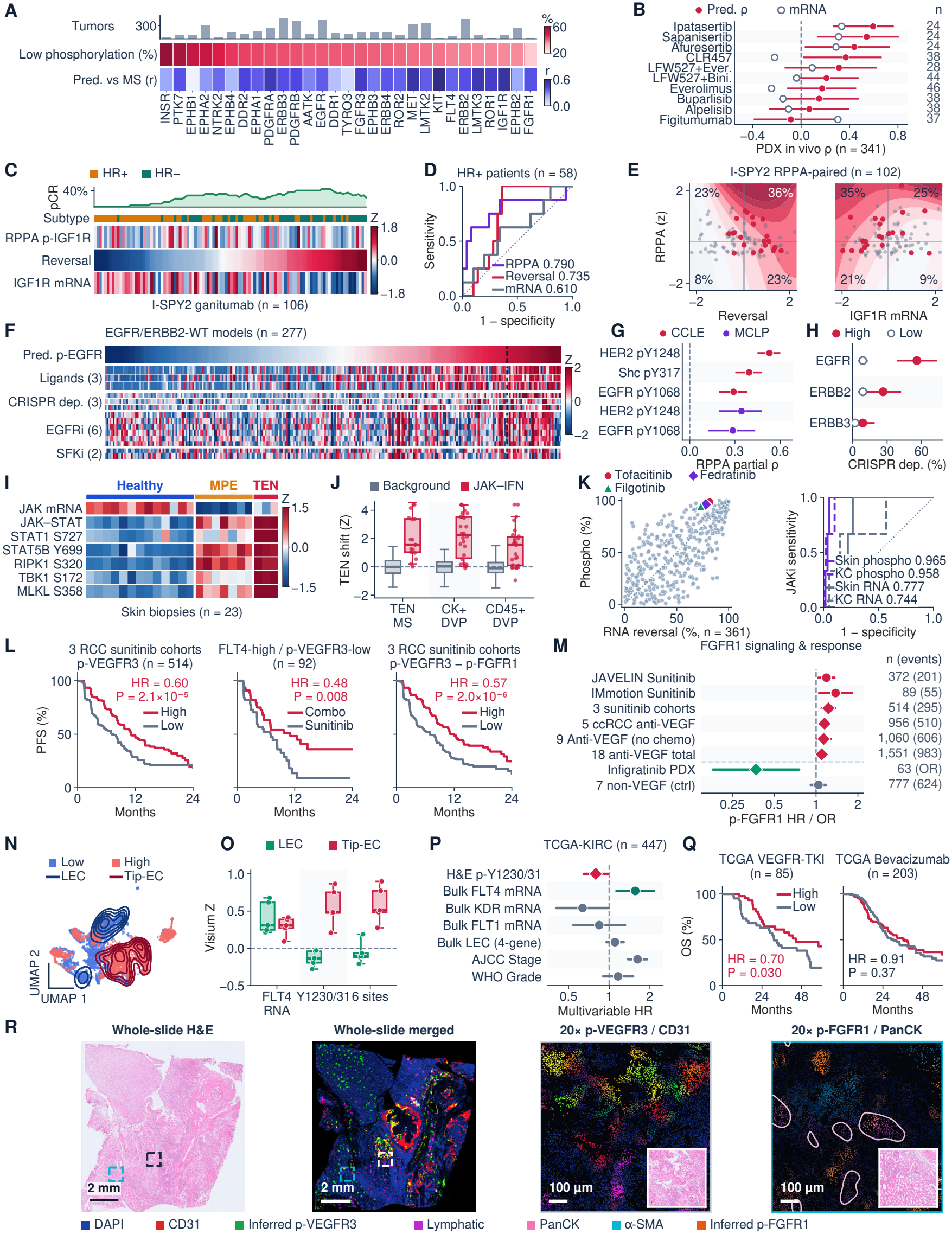
Discordance between target expression and phosphorylation reveals therapeutic vulnerabilities and resistance. **(A)** Receptor tyrosine kinases in 1,478 CPTAC tumors from 12 cancer types. For each of 29 receptors, rows show the number of tumors with high receptor mRNA, the percentage of these tumors with below-average receptor phosphorylation by MS and the correlation between predicted and measured receptor phosphorylation (Figure S20B). **(B)** Spearman correlations of response to treatment with inferred IGF1R pathway signaling (filled circles, 95% CIs) or *IGF1R* mRNA (open circles) across 10 xenograft cohorts. Counts indicate the number of models tested per regimen (341 model–regimen pairs, Figure S18G). **(C)** Pretreatment biopsies from the I-SPY2 ganitumab arm (n = 106), ordered by the reversal score. The curve shows pCR rates in a moving window of 25 patients. Tracks show hormone receptor status, p-IGF1R measured by RPPA, the reversal score and *IGF1R* mRNA (Figures S18A–S18F). **(D)** ROC curves for pCR in hormone receptor-positive patients (n = 58) comparing the reversal score, p-IGF1R measured by RPPA in microdissected tumor epithelium and *IGF1R* mRNA. Figure S18E shows the full ganitumab arm and paclitaxel controls. **(E)** Contours show the probability of pCR according to p-IGF1R measured by RPPA and either the reversal score (left) or *IGF1R* mRNA (right) in 102 paired biopsies. Percentages give the observed pCR rate in each quadrant. **(F)** EGFR signaling in 277 of 738 cell lines with wild-type, nonamplified *EGFR* and *ERBB2* for which all four measurements were available. Columns are ordered by inferred EGFR phosphorylation. Rows show the inferred score, ligand transcripts (*AREG*, *TGFA*, *BTC*), CRISPR dependency (−Chronos) and sensitivity (−ln IC₅₀) to six EGFR/HER and two SRC family inhibitors. **(G)** Partial Spearman correlations between inferred EGFR pathway signaling and RPPA measurements of HER2 Y1248, SHC Y317 or EGFR Y1068 after adjustment for receptor mRNA. Bars show 95% CIs. Sample sizes are specific to each antibody in CCLE (n = 411) and MCLP (n = 147–161). **(H)** Proportion of cell lines dependent on EGFR, ERBB2 or ERBB3 by inferred signaling activity (34 high, 249 low). Dependency was defined by a Chronos score below −0.5. Bars show 95% CIs (Figures S18I and S18J). **(I)** JAK expression and inferred phosphorylation in 23 skin biopsies from GSE297863. Columns represent healthy skin (n = 13), maculopapular exanthema (MPE, n = 7) and toxic epidermal necrolysis (TEN, n = 3) (Figures S19A–S19C). **(J)** Changes in JAK–IFN pathway proteins or phosphosites in TEN compared with the background distribution. Measurements comprise 6,242 phosphoproteomic features from lesions and 2,169 and 1,862 protein features from deep visual proteomics (DVP) of microdissected CK⁺ epidermis and CD45⁺ infiltrates, respectively (Figures S19D and S19F). **(K)** Left, reversal of disease-associated transcriptional and phosphorylation changes by 361 Tahoe-100M compounds. Symbols identify tofacitinib, fedratinib and filgotinib. Right, ROC curves for retrieval of JAK inhibitors using phosphorylation or RNA reversal scores from whole lesions or keratinocytes (KC). Phosphorylation scores use 33,101 sites (Figures S19E and S19F). **(L)** Progression-free survival in clear cell renal cell carcinoma (ccRCC). Left and right, three first-line sunitinib cohorts (n = 514) stratified by inferred VEGFR3 phosphorylation or the difference between inferred VEGFR3 and FGFR1 phosphorylation. Center, combination therapy versus sunitinib among 92 patients with high *FLT4* mRNA and low inferred VEGFR3 phosphorylation in JAVELIN Renal 101 and IMmotion150. **(M)** Associations of the four-site FGFR1 phosphorylation score with outcomes. Clinical rows show HRs. The sunitinib estimate combines JAVELIN Renal 101, IMmotion150 and EuroTARGET. The infigratinib row shows the odds ratio for lack of benefit versus vehicle in 63 xenograft models. Lines indicate 95% CIs. The vertical dashed line marks a ratio of 1 (Figures S20 and S21). **(N)** UMAP of 6,048 endothelial cells from clear cell renal cell carcinomas, colored by inferred VEGFR3 phosphorylation at Y1230/Y1231. Contours mark lymphatic endothelial cells and sprouting tip cells. **(O)** In each of five Visium sections (19,184 spots in total), we compared *FLT4* mRNA, inferred VEGFR3 phosphorylation at Y1230/Y1231 and the six-site VEGFR3 score in regions enriched for lymphatic endothelial cells (LEC) or sprouting endothelial tip cells (Tip-EC). Each point represents one section (Figure S21I). **(P)** Multivariable Cox regression HRs (95% CIs) for overall survival in TCGA-KIRC (n = 447), showing opposite associations for H&E-inferred VEGFR3 Y1230/Y1231 phosphorylation and bulk *FLT4* mRNA after adjustment for bulk *KDR* and *FLT1* mRNA, a four-gene lymphatic endothelial signature, AJCC stage, and WHO grade (Figures S21E–S21H). **(Q)** Overall survival by VEGFR3 phosphorylation inferred from H&E slides in TCGA patients treated with VEGFR kinase inhibitors (left, n = 85) or bevacizumab (right, n = 203), reflecting clinical indication distributions across TCGA cancer types (Table S6). **(R)** Xenium spatial RNA and protein measurements registered to H&E in a ccRCC section with 690,322 segmented cells. We inferred receptor phosphorylation from RNA in 60-μm regions and compared VEGFR3 Y1230/Y1231 with CD31 protein across regions. Enlarged fields show inferred VEGFR3 phosphorylation with CD31 and a lymphatic expression signature, and protein-adjusted FGFR1 phosphorylation with PanCK and α-SMA. Insets show the corresponding H&E fields. Scale bars, 2 mm and 100 μm. See also Figures S18–S21 and Table S6.

For a receptor that depends on extracellular ligands, expression of the receptor gene describes only one side of the interaction. For example, across 10 xenograft cohorts comprising 341 model–regimen pairs targeting the IGF1R–PI3K–AKT–mTOR axis^58^, *IGF1R* mRNA showed almost no association with in vivo response, whereas inferred signaling correlated positively in nine cohorts (median ρ = 0.261 versus 0.027; Figures 7B and S18G). The spatial distribution of receptors and ligands in breast tumors offers a clue to this discrepancy. Across 11 Visium sections, luminal regions rich in *ESR1* and *IGF1R* transcripts expressed little *IGF1* or *IGF2*. This spatial separation suggests that even tumor cells expressing abundant IGF1R may lack the local signal required to activate the receptor. Consistent with this interpretation, *IGF1R* mRNA correlated inversely with inferred IGF1R signaling across 68 estrogen receptor-positive epithelial cell states (r = −0.40) and with AKT S473 phosphorylation in microdissected epithelium^5^ (ρ = −0.335; Figures S18A–S18F).

In the I-SPY2 ganitumab arm (n = 106), we used the reversal score to compare each tumor’s pretreatment phosphorylation profile with the response to IGF1R inhibition in cultured cells^59^ (Figure 7C). The score predicted pCR more accurately than *IGF1R* mRNA or total IGF1R protein (AUROC = 0.682 versus 0.405 and 0.460). In hormone receptor-positive patients, its performance approached that of IGF1R phosphorylation measured by RPPA in microdissected tumor epithelium (n = 58, AUROC = 0.735 versus 0.790, Figures 7D and S18E). Among 102 patients with paired RPPA biopsies, 8 of 23 patients (34.8%) with low *IGF1R* mRNA but high measured phosphorylation achieved pCR, compared with only 2 of 23 (8.7%) with high *IGF1R* mRNA and low phosphorylation (Figure 7E).

When tumor cells supply their own ligands, they might acquire a dependence on receptor signaling even without an activating mutation or gene amplification. To test this hypothesis, we screened 738 solid tumor cell lines with wild-type, nonamplified *EGFR* and *ERBB2*, including 277 with matched expression, inferred signaling, CRISPR dependency, and drug sensitivity profiles. High-signaling lines expressed higher levels of the EGFR ligands *AREG*, *TGFA*, and *BTC* (Figure 7F) and showed concordantly elevated RPPA-measured EGFR Y1068, HER2 Y1248, and SHC Y317 phosphorylation in CCLE and the MD Anderson Cell Lines Project (MCLP) after receptor mRNA adjustment^60,61^ (Figure 7G). Among 283 CRISPR-profiled wild-type lines^62^, the proportion requiring *EGFR* for survival was 6.3-fold higher in high- than in low-signaling lines (55.9% versus 8.8%; Figure 7H). High-signaling lines were more sensitive to all eight GDSC2 EGFR/HER or SRC inhibitors, with a 5.2-fold lower sapitinib IC₅₀ (Figures S18I and S18J; Table S6).

Our pharmacological perturbation experiments showed that when kinase activity is inhibited, transcription of the kinase gene itself can instead increase (Figure 5H). We hypothesized that, in persistently activated signaling pathways, analogous feedback regulation could lower kinase expression and thereby obscure active therapeutic targets in diseased tissue. We examined whether this phenomenon occurs in Stevens–Johnson syndrome and toxic epidermal necrolysis (SJS/TEN), severe cutaneous drug reactions driven by hyperactive JAK–STAT signaling^63^. Across 23 biopsies spanning healthy skin (n = 13), maculopapular exanthema (n = 7), and TEN (n = 3), *JAK* transcript levels declined with clinical severity (ρ = −0.722), whereas inferred phosphorylation rose across 24 JAK–STAT and necroptosis effector sites (ρ = 0.889; Figure 7I). This inverse relationship recurred across 417 clinical profiles from five SJS/TEN cohorts (Figures S19A–S19C). Independent tissue proteomics corroborated these predictions: proteome-wide inference matched the direction of 75.3% of 971 differentially phosphorylated sites in human TEN lesion phosphoproteomes (6,242 sites)—including 60.8% of 148 sites with stable parent mRNA—and was accompanied by pathway enrichment in deep visual proteomics of microdissected cytokeratin-positive (CK⁺) epidermis and CD45⁺ immune infiltrates (10,273 total proteomic and phosphoproteomic features; Figures 7J, S19D, and S19F).

To test whether these inferred disease profiles could nominate therapeutic candidates, we ranked 361 distinct compounds in Tahoe-100M by their ability to reverse the pathogenic signature. Phosphorylation-based reversal scoring identified JAK inhibitors, including tofacitinib, fedratinib, and filgotinib, more accurately than gene expression–based scoring in both whole lesions (AUROC = 0.965 versus 0.777) and primary keratinocytes (0.958 versus 0.744, Figures 7K, S19E, and S19F).

When distinct cell populations within a tissue express a receptor differentially, bulk mRNA can misrepresent where signaling is active. In clear cell renal cell carcinoma, vascular endothelial, lymphatic endothelial, and tumor epithelial cells all contribute receptor transcripts, making bulk expression insufficient to judge the signaling activity of two receptors central to antiangiogenic therapy—vascular VEGFR3 (encoded by *FLT4*) and epithelial FGFR1—which were also sparsely detected and confounded by lymphatic or stromal abundance in bulk tumor phosphoproteomics (Table S6). Leveraging SCP2000’s ability to predict unseen residues, we inferred phosphorylation at six VEGFR3 sites absent from training, including Y1230 and Y1231 in the activation loop. Higher inferred phosphorylation across these sites (p-VEGFR3) predicted longer PFS in three cohorts receiving first-line sunitinib (n = 514, HR = 0.60, P = 2.1 × 10⁻⁵). However, abundant bulk *FLT4* expression did not guarantee active VEGFR3 signaling. Across 903 randomized-trial patients in JAVELIN Renal 101 and IMmotion150, continuous p-VEGFR3 interacted significantly with treatment after adjusting for *FLT4* mRNA, with lower p-VEGFR3 predicting greater relative PFS benefit from combination therapy over sunitinib (interaction HR = 1.804, P = 3.72 × 10⁻⁵; Table S6). This treatment interaction held independently in JAVELIN Renal 101 (HR = 1.489, P = 0.0249) and IMmotion150 (HR = 2.463, P = 0.0146) after controlling for *FLT4*, *KDR*, and *FLT1* mRNA (pooled HR = 1.585, P = 0.00349), and remained significant after further adjusting for four lymphatic endothelial markers (HR = 1.544, P = 0.0101). Illustrating this discordance, 92 patients whose tumors expressed abundant *FLT4* mRNA yet showed low inferred p-VEGFR3 derived greater PFS benefit from combination therapy than from sunitinib (HR = 0.48, P = 0.008; Figure 7L).

Antiangiogenic therapies act primarily on tumor vasculature, whereas malignant epithelial cells may sustain proliferation through alternative growth factor receptors. We previously found that, although *FGFR1* transcripts were enriched predominantly in stroma, phosphorylation of its downstream adaptor FRS2 localized to malignant epithelium (Figure 4D). This spatial separation suggests that epithelial FGFR1 signaling may serve as a bypass route to escape antiangiogenic inhibition. If so, tumors with active FGFR1 should fare worse under VEGF blockade alone yet respond to direct FGFR inhibition. In the same 91 CPTAC renal tumors in which we examined the adaptor FRS2 (Figure 4F), we traced this signal back to the receptor. Inferred phosphorylation at four FGFR1 sites (p-FGFR1) correlated positively with MS measurements of FRS2 S221 (r = 0.662), whereas bulk *FGFR1* mRNA correlated negatively (r = −0.414, Figure S20C). Among 514 patients receiving sunitinib, higher p-VEGFR3 relative to p-FGFR1 predicted longer PFS (HR = 0.57, Figure 7L). Higher p-FGFR1 predicted poorer outcomes across 18 anti-VEGF cohorts treated without FGFR inhibition (n = 1,551, HR = 1.10, P = 0.017), with a stronger effect in the three prospective first-line sunitinib monotherapy cohorts lacking cytotoxic chemotherapy (n = 514, HR = 1.23, P = 3.7 × 10⁻⁴; Figure 7M; Table S6). By contrast, neither receptor score stratified seven control cohorts treated without anti-VEGF therapy (n = 777; Figure S21; Table S6). In xenografts treated with the FGFR inhibitor infigratinib, higher p-FGFR1 predicted objective regression across 61 models (AUROC = 0.730) and corresponded to lower odds of no benefit relative to vehicle (n = 63, OR = 0.37; Figures 7M, S20, and S21; Table S6).

To clarify why bulk *FLT4* expression and VEGFR3 phosphorylation diverged, we examined single-cell and spatial endothelial profiles. Across 6,048 renal tumor endothelial cells (Figure 7N) and 19,184 spots from five Visium sections (Figure 7O), *FLT4* mRNA primarily marked lymphatic endothelium, whereas inferred VEGFR3 phosphorylation at Y1230/Y1231 peaked in sprouting vascular tip cells. Even though *FLT4* transcripts were undetectable in 91.2% of spatial spots, inferred VEGFR3 phosphorylation delineated sprouting vascular endothelium across all five sections (Figure S21I). This finding led us to test whether the expression of other genes in a tissue could reveal vascular endothelial VEGFR3 signaling in the complete absence of *FLT4* transcripts. We applied SCP2000 to spatial transcriptomes inferred from routine H&E slides using Phoenix, whose 377-gene output panel omits *FLT4*. In TCGA-KIRC (n = 447), H&E-inferred VEGFR3 Y1230/Y1231 phosphorylation and bulk *FLT4* mRNA showed opposite associations with overall survival (adjusted HR = 0.79 versus 1.56; Figures 7P and S21E–S21H). Across 288 pan-cancer TCGA patients who received anti-VEGF therapy, higher H&E-inferred p-VEGFR3 was associated with longer overall survival under direct VEGFR kinase inhibitors (n = 85, HR = 0.70, P = 0.030), whereas the association was weaker under bevacizumab (n = 203; Figure 7Q).

We used spatial gene expression measured by Xenium in a renal tumor to test whether SCP2000 could resolve vascular VEGFR3 signaling and epithelial FGFR1 signaling in the same tissue section. The 377-gene Xenium panel also omitted *FLT4*. Inferred VEGFR3 Y1230/Y1231 phosphorylation across 26,090 spatial bins (60 μm) correlated positively with CD31⁺ blood vessel staining on the same section (r = 0.331). Registering the spatial maps to H&E localized VEGFR3 signaling along CD31⁺ vasculature while assigning protein-adjusted FGFR1 signaling to PanCK⁺ tumor nests rather than α-SMA⁺ stroma (Figure 7R).

### High-dimensional transcriptomes encode low-dimensional signaling states

Although gene expression varies widely across tissues, species, and perturbations, SCP2000 recovers phosphorylation using a single set of regulatory rules learned from human data. This broad generalization suggests that seemingly diverse transcriptional responses may share a common regulatory basis. While describing a cell’s transcriptional state requires measuring the abundance of thousands of transcripts, the regulatory processes that give rise to this state may operate in substantially fewer dimensions. In response to genetic or environmental perturbations, kinases and phosphatases modify the activity of transcription factors, which collectively coordinate the expression of thousands of downstream genes. Feedback regulation can further obscure the relationship between the activity of a signaling protein and the expression of its own gene. We hypothesized that much of the diversity of transcriptional responses arises from changes in a low-dimensional phosphorylation network and that phosphoproteomic supervision could recover these underlying regulatory states from gene expression.

If expression changes across large numbers of genes are coordinated by relatively few signaling processes, the dimensionality needed to recover these processes from the transcriptome should be far lower than that needed to describe all transcriptional variation. We therefore compared the effective dimensionality of the transcriptome, the cell-state representation learned by SCP2000, and its decoded phosphorylation profiles (Figures S22A and S22B). In 567 held-out primary tumors, the Shannon effective rank (an entropy-based measure of active orthogonal components) declined from 73.3 in the transcriptome to 24.3 in the cell-state representation and 6.5 in the decoded phosphorylation profiles after adjustment for protein abundance. Ten principal components accounted for 90% of the variation in these profiles, and noise-floor subtraction and low-rank completion of sparse measured MS phosphoproteomes on the same 567 tumors likewise collapsed apparent dimensionality relative to raw noisy matrices (Table S2). Across 379 chemical perturbations, decoded phosphorylation responses likewise concentrated in a small number of dimensions (effective rank 7.8). Comparing the signaling variation captured by these dimensions showed that the major signaling axes learned from primary tumors were also observable in an independent lung cancer cohort and in drug-treated cells. At 32 dimensions, the signaling subspace learned from primary tumors was more closely aligned with those of 106 independent APOLLO lung tumors^64^ and drug-treated Tahoe-100M cells than were the corresponding transcriptional subspaces (Grassmann subspace overlap = 0.599 versus 0.186 and 0.503 versus 0.119, respectively; Figure S22F, left).

The expression of nearly 20,000 protein-coding genes provides a highly redundant representation of the regulatory states of a much smaller number of kinases and phosphatases. However, transcriptomes also contain extensive expression fluctuations unrelated to ongoing signaling activity, and negative feedback can even cause some genes to change in the opposite direction of their protein’s activity. We hypothesized that using phosphoproteomic measurements as the learning target, together with protein sequence and three-dimensional structure, enables SCP2000 to identify and filter out this background noise while learning the inverse mapping. To test this effect, we restricted both the cell-state representation learned by SCP2000 and transcriptomic features extracted directly by PCA to the same dimensionality and compared their ability to recover measured kinase activities. With only 16 dimensions, SCP2000 recovered the activities of 159 kinases with a nearly threefold higher median correlation with substrate phosphoproteomic measurements than did gene expression PCA (r = 0.293 versus 0.099, Figure S22C). At 32 dimensions, this advantage extended to all eight canonical signaling modules, including pathways in which kinase expression bore little relationship to activity (Figure S22D, right). These results indicate that by learning the correspondence between transcription and phosphorylation, SCP2000 selectively recovers molecular information governing kinase signaling from complex expression changes.

A single activated transcription factor can alter the expression of hundreds of downstream genes simultaneously, distributing information about the same regulatory event across many transcripts. We hypothesized that SCP2000 exploits this informational redundancy as it learns the regulatory rules of phosphorylation, enabling it to recover the same signaling state even when most transcripts are missing. We traced the contribution of individual transcripts to the cell-state representation and found that 13,524 genes accounted for 80% of its aggregate sensitivity to input expression (Figure S22D, left). Randomly masking 50% of input genes and imputing missing transcripts from training-set covariance by probabilistic PCA retained 99.6% of the unmasked median correlation across 32,686 phosphosites (r = 0.452 versus 0.453) and preserved accuracy at sites weakly coupled to protein abundance (r = 0.404 versus 0.401; Figures S2F and S22E; Table S1; Methods). This ability extended to commercial expression panels containing as few as 376 protein-coding genes. From these restricted measurements, SCP2000 recovered phosphorylation on proteins outside the panels and reproduced treatment stratification in JAVELIN Renal 101 without either *KDR* or *FLT1* transcripts (Figures S4C and S22E, Table S2).

Transcription factor phosphorylation relays upstream kinase signals to gene regulatory networks, providing a biological basis for inferring phosphorylation from the transcriptome. If SCP2000 captures conserved molecular relationships along this process, regulatory patterns learned from genetic perturbations should also help predict how nuclear transcription factor phosphorylation responds to drugs. In the knockdown data, we modeled how phosphorylation at transcription factor sites varied with phosphorylation at sites on other proteins. We then applied these relationships to independent drug perturbation experiments, withholding the transcription factor sites and predicting their responses from the remaining phosphoproteomic measurements. In two independent datasets comprising 215 benchmarKIN kinase-perturbation profiles and 59 kinase-inhibitor profiles from Hijazi et al., relationships learned from the 64-dimensional SCP2000 representation consistently recovered nuclear transcription factor phosphorylation across cross-perturbation transfers more accurately than those learned from an equal number of RNA principal components^65,66^ (Figure S22F, center; Table S2). These results suggest that SCP2000 captures regulatory relationships shared by genetic and pharmacological perturbations despite their distinct modes of action.

The regulatory relationships shared across genetic and pharmacological perturbations led us to explore SCP2000 as a molecular decoder within virtual cells. Existing virtual-cell models can simulate gene expression changes after drug treatment. Feeding these simulated responses into SCP2000 extends prediction to the effects of drugs on protein phosphorylation. We paired SCP2000 with Arc STATE^67^ and Tahoe-x1^68^ to simulate drug-induced phosphorylation responses without measured post-treatment transcriptomes. Referenced against measured phosphorylation changes in lesions from patients with toxic epidermal necrolysis, both virtual-cell models identified JAK inhibitors more accurately once coupled to SCP2000. This advantage persisted even when the patient phosphorylation profiles were also inferred solely from biopsy RNA (Arc STATE, AUROC = 0.993 versus 0.851; Figure S22F, right).

Together, these findings suggest that the high dimensionality of the transcriptome conceals a compact regulatory architecture that can be recovered through phosphoproteomic supervision.

## DISCUSSION

A protein’s amino acid sequence and three-dimensional structure determine which residues can be recognized by specific enzymes, whereas the cell’s regulatory state governs when and where those modifications occur. Our study demonstrates that learning the relationship between the two enables recovery of phosphorylation states across tens of thousands of residues from a single transcriptome, extending to proteins never measured during training.

This capability turns decades of accumulated transcriptomic data into a resource for studying protein phosphorylation. Even if the biological significance of a site emerges years after an experiment concludes, investigators can still turn to existing RNA sequencing data to examine how it changes across cell types, disease stages, and treatment conditions. Separating changes in protein abundance from site-specific regulation also makes it possible to compare the effects of inhibiting a kinase with those of depleting it. In measured phosphoproteomics, dividing site intensity by protein abundance after acquisition can amplify experimental noise^66^, whereas co-regulation networks can help annotate understudied phosphosites when mass spectrometry data are already available^69^. By decomposing abundance and site-specific regulation additively in a shared representation, SCP2000 avoids ratio-noise amplification and extends signaling inference to single-cell and clinical samples lacking proteomic measurements.

While inhibiting its original therapeutic target, a drug can simultaneously create a new window of opportunity for another. Inhibition of a signaling pathway frequently relieves negative feedback and restores signaling through alternative receptors^30^. A kinase that contributes little to cell survival under untreated conditions may consequently become important in the presence of another drug. Our analysis of drug combinations suggests that these acquired dependencies can be anticipated from the phosphorylation response to individual compounds. The growing availability of large-scale perturbation screens provides an opportunity to systematically identify such combinations before testing them experimentally.

Many questions that are difficult to address directly in human disease can be investigated using other species and complementary experimental modalities. SCP2000 allows these studies to be compared across the same phosphorylation sites and signaling pathways. Mouse studies provide access to tissues at defined intervals after injury or treatment, whereas human studies often capture a single stage of disease. Spatial transcriptomics and, increasingly, routine histopathology provide information about where these processes occur within a tissue^45^. By applying SCP2000 to these complementary datasets, we could relate the signaling changes observed during experimental tissue injury to those present in human disease. Similar comparisons may help identify the stages at which an intervention is most likely to alter disease progression and the cell populations in which its targets are active.

For targeted therapy, whether a tumor expresses a receptor, whether that receptor is active, and whether the tumor depends on it for survival are three related yet separable biological properties. The discrepancies among them help explain why patients with similar levels of target expression can respond very differently to the same treatment. A receptor may be abundant in a tumor yet have limited access to its ligand. Conversely, a tumor can become dependent on a receptor in the absence of an activating mutation or amplification. Our findings suggest that inferring signaling activity from pretreatment biopsies could help identify both situations. They also underscore the importance of considering the mechanisms of the treatments being compared when discovering biomarkers^53,54^. In the two randomized renal cancer trials, although the combination regimens used different drugs, the therapeutic mechanisms being compared were closely aligned. The balance between immune and angiogenic signaling distinguished the benefit of combination therapy over sunitinib in both trials, suggesting that mechanism-based biomarkers can generalize across regimens. This approach could be extended to other trials in which the treatments share a mechanism of action but differ in the additional pathways they target.

More broadly, a signaling protein is both a product of gene expression and a participant in its regulation. Its own transcript may reveal little about its activity. The rest of the cell, however, responds to what that protein does. The same network architecture that complicates the interpretation of individual genes may therefore make cellular signaling accessible to inference at scale.

What a model is trained to predict may be as important as the molecular measurements from which it learns. Training against phosphorylation enables SCP2000 to extract signaling states relevant to protein regulation from high-dimensional transcriptional changes. This cross-layer mapping also positions SCP2000 as a foundational component for building virtual cells^70^, encoding part of their biochemical grammar. As a differentiable operator linking transcription to phosphorylation, SCP2000 can both translate transcriptional responses simulated by a virtual cell into predictions of protein regulation and propagate discrepancies between these predictions and measured phosphoproteomes back to the virtual cell, constraining its learning of cellular responses with the biochemical effects of perturbation. More broadly, the regulatory relationships connecting different molecular layers of living systems can themselves serve as a foundation for constructing virtual cells.

### Limitations of the study

First, phosphorylation can change within seconds, before a transcriptional response becomes detectable. The accuracy of inference therefore depends in part on the timescale over which signaling and transcription are coupled. Second, aggregating single-cell transcriptomes obscures variation within cell populations, and the spatial resolution of histology-based predictions depends on the expression profiles recovered from tissue morphology. Finally, direct biochemical measurements will be valuable for examining the proposed molecular interactions and candidate phosphorylation sites. Prospective studies will be required to establish the clinical utility of the biomarkers and drug combinations identified here. In particular, applying fixed single-patient decision cutpoints across assay platforms requires reference calibration, and the everolimus-referenced treatment interaction of CF6 warrants validation in additional randomized cohorts (Table S5).

## ACKNOWLEDGMENTS

We thank the investigators and participants of CPTAC, ICGC, TCGA, BeatAML, the Human Protein Atlas, JAVELIN Renal 101, IMmotion150, CheckMate 009, CheckMate 010, CheckMate 025, ICON7, I-SPY2, and all public single-cell, spatial, and perturbation consortia for making their datasets available to the research community. This research was supported by the National Science Fund for Excellent Young Scholars, General Programs (82372854 and 82674187).

## AUTHOR CONTRIBUTIONS

Conceptualization, S.L. and K.G.; Methodology, S.L.; Software, S.L. and S.W.; Validation, S.L., S.W., G.W., and Z.L.; Formal Analysis, S.L.; Investigation, S.L., S.W., G.W., and Z.L.; Data Curation, S.L. and S.W.; Visualization, S.L. and S.W.; Writing – Original Draft, S.L. and K.G.; Writing – Review & Editing, S.L., G.W., Z.L., and K.G.; Supervision, G.W., Z.L., and K.G.; Project Administration, K.G.

## DECLARATION OF GENERATIVE AI AND AI-ASSISTED TECHNOLOGIES IN THE MANUSCRIPT PREPARATION PROCESS

During the preparation of this work, the authors used ChatGPT (OpenAI) and Gemini (Google) to assist with drafting, translation, organization, language editing, and refining analysis and plotting scripts. All computational analyses and statistical plots were generated deterministically from primary source data through the archived reproducible codebase. After using these tools, the authors reviewed, verified, and revised the resulting text and code and take full responsibility for the final manuscript.

## METHODS

### EXPERIMENTAL MODEL AND STUDY PARTICIPANT DETAILS

We analyzed de-identified human and mouse data from public and controlled-access repositories. The original studies obtained institutional ethics approval. We recruited no participants and performed no new animal experiments. Table S1 lists accession numbers, sample counts, and cohort assignments.

#### Training and development cohorts

For steady-state training, we used 1,890 primary tumors from 31 paired CPTAC/ICGC proteogenomic studies and 197 steady-state cellular phosphoproteomic profiles measured by MS (distinct from the 197 paired tumor–normal tissue donors evaluated below). The cellular data comprised 181 profiles from 143 human cancer cell lines^23,71^ and 16 pseudobulk profiles of primary human CD4⁺ T cells (PXD023144/GSE166188). We used 337 additional CCLE whole-proteome profiles^72^ to train only the parent-protein abundance predictor F(i,s). In total, 407 distinct cell lines contributed protein or phosphosite measurements to training. Drug sensitivity, CRISPR viability, and 772 CCLE/MCLP RPPA profiles were excluded from training and reserved for evaluation. For stage 1 only, we added 4,430 phosphoproteomes from 110 MS studies without paired RNA, excluding normal human organ cohorts. These studies and the 31 paired tumor studies account for the 141 MS studies in Figure 1A.

In stage 2, we used 526 paired treatment–control RNA contrasts, including 510 from 10 small-molecule and cytokine studies and 16 from T cell receptor activation in primary human CD4⁺ T cells. We also used 442 MS profiles of acute changes in phosphorylation. These included primary T cell data and 381 decryptM dose profiles from 11 cancer cell lines (K562, RPMI8226, PC-9, HeLa013, and seven breast, lymphoid, or esophageal cancer lines). Together with the 4,430 unpaired profiles in stage 1, these account for the 4,872 profiles in Figure 1A. All decryptM MS data for A431 (40 conditions) and A549 (90 conditions) were withheld for independent evaluation; A549 appeared separately only in stage 2 LINCS P100 phosphoproteomic difference data. Three single-cell studies of intracellular phosphoepitopes, distinct from the test cohorts, provided 160,386 cells. We combined these cells into 6,690 pseudobulk profiles, including 296 T cell CRISPR knockout–control comparisons. We used a separate development set of 475 tumors from the 31 training studies to select hyperparameters and ensemble weights and to identify 4,562 sites weakly correlated with measured parent-protein abundance (|r| < 0.15).

#### Held-out evaluation and clinical cohorts

We used the same fixed ensemble of three independently trained models for all downstream analyses. Of the 793 held-out CPTAC primary tumors, 598 from 31 studies had paired phosphoproteomes and came from donors excluded from training. We applied quality filters independently of model predictions. We excluded 20 runs with fewer than 500 detected sites and 11 with nonpositive within-cohort RNA–protein or protein–phosphorylation correlations (r ≤ 0). We masked individual measurements more than six median absolute deviations from the cohort median (0.52% of measurements). This left 567 tumors and 32,686 evaluable core sites. The other 195 tumors came from eight studies excluded from training and lacked phosphoproteomic measurements. We used seven proteome-only studies to assess F. Additional evaluations included 204 tumor-adjacent normal kidney, lung, and pancreatic samples (59 from donors excluded from training), 10 tumor cohorts with measurements of multiple PTMs including acetylation, ubiquitylation, and N-glycosylation^6^, and seven viral proteins from five families expressed in human cells.

We evaluated genetic perturbations using 14,316 CRISPRi knockdowns from the Replogle Perturb-seq screens^26^. The 152 decryptM dose conditions included 40 in A431 and 90 in A549, both withheld from MS training, and 22 in K562, a cell line represented in stage 2^28^; of these, 123 conditions across 13 drug–cell-line series had matched K562 CRISPRi target knockdowns. Other perturbation datasets included benchmarKIN^66^ (230 profiles, 113 unseen targets), 85 kinase-inhibitor contrasts from 36 GEO studies, sci-Plex3^29^ (188 compounds in K562), and Tahoe-100M^32^ (379 drug entries corresponding to 361 compounds after merging salt forms). We evaluated combinations using 1,795 matched pairs from DrugComb v1.4^33^ and 188 pairs from Sanger GDSC²^34^.

For analyses of somatic alterations, we used TCGA pan-cancer samples, five CPTAC cohorts with *CTNNB1* exon 3 genotypes, seven TCGA/CPTAC kinase-fusion cohorts, 24 CPTAC tumors with variants that remove proline at the +1 position, and primary leukemias from BeatAML^39,40^. We analyzed 297 single-cell tumor datasets, 186 tumor Visium/GeoMx spatial transcriptomic cohorts (8,116 regions; together with 7 specialized protein co-profiling and PDX spatial datasets, these constitute the 193 spatial cohorts in the 2,865-cohort SCP2000 Atlas), GeoMx sections with paired phospho-antibody measurements, and 9,544 TCGA H&E whole-slide images from 32 cancer types. Spatial data were excluded from training. Normal-tissue references comprised multi-organ single-cell atlases and 155 HPA cell types. Mouse studies included 58 Collaborative Cross strains and longitudinal kidney and lung injury cohorts.

We analyzed 2,738 pretreatment biopsies from seven clinical trials, comprising five randomized trials, namely JAVELIN Renal 101^53^ (n = 726), IMmotion150^54^ (n = 263 across three arms, including 177 from arms comparing atezolizumab plus bevacizumab with sunitinib and 86 from the atezolizumab monotherapy arm), CheckMate 025^55^ (n = 250), ICON7^56^ (n = 380), and I-SPY2^41^ (n = 1,058 across 12 targeted arms and paclitaxel controls, comprising 987 biopsies in GSE194040 and 71 receiving olaparib plus durvalumab in GSE173839), together with CheckMate 009 and CheckMate 010 (n = 311 pooled across CheckMate 009, 010, and 025). Additional clinical and survival cohorts comprised three external survival cohorts (n = 4,589 across SCAN-B [n = 3,273], CGGA [n = 969], and IMvigor210 [n = 347]), six pan-cancer immune-checkpoint cohorts (n = 735, with 67 everolimus controls), three first-line sunitinib cohorts (n = 514, including EuroTARGET [n = 53]), 18 non-FGFR anti-VEGF cohorts across cancer types (1,551 patients), one first-line lenvatinib cohort (n = 39), seven non-anti-VEGF comparator cohorts (777 patients), 288 pan-TCGA anti-VEGF recipients profiled from H&E slides, and five transcriptomic cohorts (417 profiles, including 23 severity-graded skin biopsies) plus tissue proteomic data (10,273 measurements) of SJS/TEN^63^ (Tables S1, S5, and S6). Patient-derived xenograft studies comprised 1,847 paired tumor–host models from 4,705 mice across 31 small-molecule regimens for host-toxicity evaluation, 341 model–regimen pairs for 10 regimens targeting IGF1R–PI3K–AKT–mTOR (six from Novartis PDXE^58^ and four from NCI PDMR), and a separate PDXE cohort treated with the FGFR1–3 inhibitor infigratinib (n = 61 response-evaluable and 63 vehicle-controlled models).

### METHOD DETAILS

#### Data preprocessing, single-cell pseudobulk aggregation, and normalization

We mapped phosphopeptides from training and evaluation studies to canonical human UniProt/Swiss-Prot sequences^73^. The catalog contained 133,113 serine, threonine, and tyrosine sites on 9,989 proteins. We designated 33,101 sites with sufficient training coverage as the core panel and examined 7,822 sparsely detected non-core sites separately (Table S1). Of 19,938 HGNC symbols, we retained 18,655 protein-coding genes. We excluded 1,283 genes with high between-batch variability, including 42 Y chromosome genes, olfactory receptors (OR*), mitochondrial transcripts (MT-*), hair keratins, hemoglobins, cancer-testis antigens, defensins, unannotated clones, and long intergenic noncoding RNAs. We retained ribosomal genes (RPS*, RPL*, MRPS*, MRPL*) and epithelial keratins (KRT1–24).

To reduce the effect of sparse transcript detection in single cells, we summed raw UMI counts within each donor or sample and fine-grained cell type, and then log-normalized the sums. This yielded 14,936 tumor and 5,686 normal donor–cell-type pseudobulk profiles. We mapped mouse genes to human symbols using one-to-one orthologs. For each bulk, pseudobulk, or spatial profile, we interpolated expression ranks against a fixed reference distribution from the 1,890 training tumors to perform single-sample quantile normalization (Figures S1 and S2).

#### SCP2000 architecture

SCP2000 uses a dual-encoder architecture. The cell-state encoder (cell-state tower) encodes the transcriptome, and the residue encoder (residue tower) encodes the sequence and three-dimensional environment of each site. For sample i and site s, the predicted log*_2_* phosphorylation signal is *Ŷ* (*i*,*s*) = *F*(*i*,*s*)+*D*(*i*,*s*). F estimates parent-protein abundance from RNA. D is the site-specific residual after accounting for predicted abundance. The model uses no batch normalization across samples. For single-sample inference, we used the fixed training prior (Table S5). For external cohorts, we used empirical Bayes centering at n ≥ 2 and aligned the variance of the parent-protein baseline at n ≥ 6. Neither step required measured protein or phosphorylation values from the external cohort (Figures S1 and S2).

##### Cellular encoder and protein baseline

The encoder derives two sets of features from quantile-normalized RNA. The first contains 10,589 features. We combined 10,397 subunit ratios for up to 2,500 mammalian protein complexes from CORUM 4.0^25^ with 192 SVD components of parent-protein profiles predicted by a linear model fitted to 30 of the 31 training studies with paired global proteomics. The second set contains 339 signaling features. These comprise 18 contrasts of complex subunits, including PP2A scaffold, catalytic, and regulatory subunits and cyclin–CDK pairs, 32 ligand–receptor expression products^74^, 255 CollecTRI/DoRothEA regulons after excluding genes encoding the evaluated phosphoproteins^75^, 28 PROGENy pathway and feedback contrasts^21^, and six immediate-early gene signatures^76^. The encoder applies layer normalization separately to each set, combines them through a sigmoid gate, and generates 64-dimensional steady-state and dynamic representations relative to a tissue reference or paired control. Paired global proteomics supervised F alone. We blocked gradients from this loss to D.

##### Residue encoder and residual site modulation

The three-layer residue encoder shares parameters across sites and proteins and has no trainable site or protein identifiers. Its 1,781 local features include 1,280 residue features from layer 22 of ESM-2^77^ (650 million parameters) and 404 log-odds scores from experimentally derived kinase position-specific scoring matrices (PSSMs) for 311 serine/threonine and 93 tyrosine kinases^16,17^. We added 27 AlphaFold2 features describing relative solvent accessibility (RSA), secondary structure, prediction confidence (pLDDT), disorder, and distance to the catalytic domain^78,79^, seven conservation and phosphomimetic scores^2^, and 63 features describing transmembrane topology and the 8–12 Å neighborhood. For each protein, a 3,008-dimensional vector combines 2,560 domain and distal docking features from ESM-2 layer 33 with 448 descriptors derived from training-set coexpression, linear protein predictions, and CORUM SVD. Curated kinase–substrate interaction databases (PhosphoSitePlus, OmniPath, and SIGNOR 3.0) were excluded from both the cellular and residue encoders during model construction and training (the residue encoder relied solely on experimental synthetic-peptide PSSMs for 404 kinases alongside sequence and structure, while the cellular encoder excluded evaluated phosphoprotein genes from its 255 CollecTRI regulons), and were reserved exclusively for post-inference kinase–substrate enrichment analysis (KSEA) and integrative kinase activity (INKA) scoring.

Within each protein, four attention heads integrate information across sites using a distance bias for AlphaFold2 Cα pairs less than 12 Å apart. For protein p, we decomposed the static loadings on the 64 programs into the protein mean *L̅_p_* and an orthogonal site deviation *L̃_s_* with ∑_*s*∈*p*_ *L̃_s_* = 0. Three feature-wise linear modulation (FiLM) layers condition residue features on cell state^80^. We initialized both scaling (γ) and shifting (β) parameters to zero. We constrained an additional site residual to be orthogonal to the 64-dimensional program representation and limited its root-mean-square amplitude to 15% of that of the main output.

#### Model training, calibration, and benchmarking protocol

We trained three models with independent random seeds in three stages (batch size 96 for paired transcriptomic cohorts and 128 for unpaired PTM cohorts; 35% gene-input dropout and 20% encoder dropout). We updated embeddings and scalar parameters with AdamW (learning rates 1.8 × 10⁻³, 1.0 × 10⁻³, and 4.0 × 10⁻⁴ in stages 1, 2, and 3; weight decay 0.03 [0.04 on the encoder and 0.24 on input projections], 4-epoch linear warmup followed by cosine decay) and 2D hidden weight matrices with Muon^81^ (learning rate 0.015, momentum 0.95, five Newton–Schulz orthogonalization steps). We applied exponential-moving-average variance and covariance regularization from VICReg^82^ (weight 0.04, decay 0.90). We withheld all phosphosite measurements for the 4,721 unseen core sites and for sites on held-out proteins throughout training and calibration. We applied the same exclusion to the data used for SoftImpute^83^, SVD initialization, unpaired and perturbation MS training, estimation of co-phosphorylation covariance, fine-tuning, and leave-one-study-out (LOSO) calibration.

In stage 1 (22 epochs), we initialized the steady-state representation by deterministic rank-32 SVD ridge regression on training tumors. We fitted the model to 1,890 tumors, 197 cellular phosphoproteomes, and 337 CCLE proteomes using a weighted combination of within-parent-protein-centered MSE (weight 1.6), within-study-centered MSE (1.0), pointwise observed-site MSE (0.25), ordered state-difference loss (0.35), cross-modal parent-protein alignment (0.60), and encoder tether regularization (0.10). To incorporate the 4,430 profiles from 110 studies without paired RNA, we performed five iterations of rank-32 masked SoftImpute low-rank factorization^83^, matching pairwise inner products of learned residue loadings to the estimated site couplings (weight 0.55).

In stage 2 (14 epochs), we enabled updates to the three FiLM layers and the dynamic cell-state encoder. Training used 526 paired RNA contrasts, 6,690 single-cell phospho-antibody pseudobulk profiles adjusted for library size and background capture (loss weight 0.16), and 442 MS difference profiles. The 442 MS profiles, including 381 decryptM dose profiles, contributed to two training objectives. We used them to estimate co-phosphorylation covariance for the residue tower (loss weight 0.08) and to train an auxiliary network to reconstruct phosphorylation on a randomly masked half of the parent proteins from the remaining measurements. We removed the auxiliary network at inference. In stage 3 (four epochs), we lowered the learning rate for fine-tuning and selected the final ensemble weights using the 475 development tumors.

After neural network training, we fitted a site-specific linear ridge correction by LOSO calibration using only the 31 training tumor cohorts and 197 steady-state cellular phosphoproteomes. For each sample, we concatenated the 64-dimensional cell-state representation with 64 SVD components of its embeddings and 32 of its residuals. We estimated the correction from these 160 features and shrank it according to the number of observations (shrinkage factor ≈ 0.837). Sites on the same protein share variation in protein abundance but can differ in their responses to signaling. We therefore retained the neural prediction for each residue and, for a held-out site with eligible sites on the same protein, added a correction based on their mean regression coefficients. We estimated the scale and shrinkage of this correction by holding out studies and individual observed sites within the training data.

Of 32,686 evaluable core sites, 27,939 were observed during training and 4,747 were held out, comprising 4,721 withheld sites on parent proteins represented in training and 26 core sites withheld via whole-protein holdout. To assess calibration, we held the network weights constant and compared three sets of predictions (Source Data Figure 1). We evaluated the neural decoder alone, the neural decoder with site-specific LOSO calibration on the 27,939 training-observed sites, and the full model with calibration from other sites on the same protein, evaluated on the 4,721 withheld phosphosites (compared against measured parent protein across the 4,186 sites with paired proteome measurements). For proteins without observed sites in the core training panel, predictions were generated solely by the neural decoder without same-protein calibration. These comprised 296 human parent proteins (340 evaluable sites, including 157 sites with <30% sequence identity to their closest training homolog or no detectable BLAST hit), viral proteins, and mouse orthologs.

We derived downstream scores from the site-level outputs Ŷ, D, and F using KSEA, INKA scoring, mean receptor phosphosite signals, or cosine similarity to profiles of drug-downregulated sites. We fitted an isotonic regression on the 475 development tumors using variance across seeds, detection depth in training, and parent protein abundance to estimate the probability of a correct direction of change. We assigned predictions to confidence tiers A, B, and C and assessed directional agreement, Brier scores, and expected calibration error across ten bins in held-out tumors and decryptM perturbations (Figures S4D and S4E; Table S1). To assess the contribution of individual branches and priors, we masked each at inference (Figures S4 and S7; Table S1).

We assessed prediction across 46 aggregated cancer transcriptomic states and individual patients, within each study, and across sites within each tumor, using the subset of the 793 held-out tumors with measurements for each endpoint. In the three-column multi-method benchmark (Figure 1C), each method was evaluated on its non-constant site predictions without missing-as-zero imputation across three site sets: (i) the shared intersection of 23,824 training-observed sites evaluable across all 11 methods, (ii) the 4,721 withheld sites on training-represented parent proteins, and (iii) the 157 sites on proteins without core-panel training sites that shared <30% sequence identity with any training protein or had no detectable BLAST hit. We also performed full-panel evaluation across all 32,686 evaluable core sites in the 567 quality-filtered held-out tumors (Figure 1B; Table S2).

We stratified sites by acceptor residue (pSer, pThr, and pTyr) and evaluated within-cohort discrimination of abnormal phosphorylation at ±1 SD. Two published interlaboratory MS reproducibility values served as empirical references: dual-center duplicate-tumor phosphosite reproducibility^9,84^ (r = 0.59) in Figures 1C and S2H, and interlaboratory global proteome reproducibility^14,85^ (r = 0.69) in Figure S2I (Figures 1, S2, and S4; Tables S1 and S2).

To assess signaling beyond protein abundance, we examined 44 canonical RPPA signaling sites, the 4,562 sites selected in the development set at |r| < 0.15, 161 kinase activation-loop residues between the DFG and APE motifs, and 2,498 sites on CORUM core complexes.

For the BLAST analysis^86^ (Figure S2C), we grouped the 4,747 held-out sites by the highest sequence identity of their parent protein to a training protein, excluding self-matches. In a separate analysis, we matched parent proteins by UniProt accession and stratified sites on the 296 proteins without observed sites in the core training panel by sequence identity to their closest training homolog. In 10 multi-PTM cohorts, we used cross-scoring of lysine sites as a negative control for serine, threonine, and tyrosine phosphorylation. Across seven host-expressed viral proteins, we scored 280 candidate serine, threonine, and tyrosine residues (72 with experimental evidence of phosphorylation; 173 residues with surface exposure RSA ≥ 0.40), evaluating both the unweighted neural host-state catalytic logit z_host_ and the accessibility-weighted score min(RSA/*0.40*,*1*) × sigmoid(z_host_) (alongside threshold-free RSA × sigmoid(z_host_)) against 3D RSA alone and static PSSM scores across 404 human kinases (Table S1).

We fitted the seven external models in Figure 1C on the same 1,890 paired training tumors using published architectures and default optimizer settings, masking held-out phosphosite labels in both training and development sets and using the 475 development tumors for early stopping. sciPENN^10^ used a 512-unit quantile network with a dropout rate of 0.25 and quantiles of 0.1, 0.25, 0.75, and 0.9, trained using Adam with a learning rate of 10⁻³, a batch size of 128, up to 10,000 epochs, and an early-stopping patience of 12 epochs. scPair^87^ used a layer-normalized network with 900- and 40-unit layers and Gaussian heads, a dropout rate of 0.10, a learning rate of 10⁻³, a batch size of 130, up to 1,000 epochs, and an early-stopping patience of 25 epochs. scButterfly^88^ used a bimodal variational autoencoder pairing an RNA encoder of 19,938, 256, and 128 units (over the unfiltered 19,938-gene input matrix prior to the 18,655-gene coding filter used by SCP2000) with a phosphosite encoder of 33,101, 32, and 128 units, trained with a batch size of 64, 100 pretraining epochs in each of two stages, 200 translation epochs, a 50-epoch KL divergence warmup, and an early-stopping patience of 50 epochs. scTranslator^89^ fine-tuned a 128-dimensional transformer from the published pretrained checkpoint using Adam with AMSGrad, a learning rate of 2 × 10⁻⁴, a batch size of 1, up to 100 epochs, and an early-stopping patience of 10 epochs. DeepGxP^90^ used a one-dimensional convolutional neural network with 1,024 filters (kernel size and stride of 50) followed by max pooling with a pool size of 2 and a 512-unit dense layer, trained using Adam with a learning rate of 10⁻³, a batch size of 256, up to 500 epochs, and an early-stopping patience of 5 epochs. scLinear^91^ applied 300-component truncated SVD followed by closed-form linear regression. Guan-DREAM^13,14^ fitted a per-site ensemble of 100 depth-3 trees with 0.632 bagging over the parent gene plus the top 1,000 expressed genes. Predictions were averaged across three seeds.

We retrained nine variants of SCP2000 from scratch and compared each with the full model trained with the same random seed (Figure S4A). In separate runs, we removed protein sequence embeddings, local structural features, kinase motif scores, protein complex stoichiometry, cell-state modulation, the parent protein abundance term, the stage 2 bridge for phosphorylation measurements without paired RNA, the single-cell protein baseline, or masking of noisy transcripts. Table S2 lists the module and input comparisons and their reference models.

Additional comparators included T2Pdecoder^92^ (Figure S2A), 20-nearest-neighbor prediction from the training set, reference-calibrated mRNA, PROGENy^21,93^, single-sample gene set enrichment analysis^94^ (ssGSEA), parent or kinase mRNA, and predicted parent abundance F(i,s).

We examined the CPTAC breast and ovarian cohorts corresponding to DREAM, stratified proteins by membership in CORUM 4.0 complexes or KEGG/Reactome metabolic pathways, and grouped site pairs by sequence separation (<5, 5–50, or >50 residues). Sensitivity analyses used within-cohort centering and precision-weighted Fisher z transformations. We tested transcript masking at inference and imputation by probabilistic PCA (PPCA) fitted to the training set^95^. In a separate analysis with measured inputs, we used a Kalman gain to incorporate 20 RPPA or MS sentinel sites and evaluated 32,547 sites on other proteins.

After finalizing the model and atlas, we evaluated 359 paired multi-omics primary tumor specimens from donors who had contributed to neither, comprising 179 melanomas (CPTAC4 melanoma), 145 acute myeloid leukemias with paired RNA and phosphoproteomes (BeatAML, PDC000478, including 79–86 four-modality specimens), and 35 sarcomas (PDC000764; Source Data Figures 1 and S2).

#### Kinase and phosphatase activity, synergistic drug combinations, and AlphaFold 3 conformational analyses

We tested whether pairs of sites on the same protein changed in opposite directions in held-out tumor phosphoproteomes. We analyzed 37 proteins with literature-curated switches^96^ and 242 proteins selected in the development set. Multivariable linear models included study, parent mRNA, measured parent-protein abundance, and the fractions of six microenvironmental cell populations. We examined FiLM modulation across lineages and computed gradients with respect to 18,655 protein-coding genes and 339 prior features (Figures S4 and S7). To assess 159 human protein kinases and 189 phosphatase subunits, we combined predicted substrate signals with annotations from PhosphoSitePlus^97^, OmniPath, and SIGNOR 3.0. Activity analyses used KSEA^20,22^ and INKA^98^, spanning 422 enzymes (404 kinases and 18 phosphatases).

Within each Replogle screen, we standardized knockdown profiles against non-targeting controls and applied spherical Tikhonov-regularized zero-phase component analysis (ZCA) whitening (λ = 0.25). Comparisons for CORUM complexes and generalized least-squares-whitened DepMap coessentiality used the same gene sets selected independently of model predictions within each screen. We screened 152 decryptM dose conditions for a corresponding K562 CRISPRi perturbation, comprising 130 in A431 and A549 and 22 in K562. We compared MS responses with predictions from the matched knockdowns and calculated the AUROC for detecting inhibited kinases at each concentration. We summarized each drug–cell line series over 0.1–10 μM (Figures 2C and S6C; Table S2). We also evaluated directional replication across 94 reported findings from 28 published phosphoproteomic studies, alongside 15 published no-change negative controls (Figures 2F and S6E; Table S2). We stratified the 94 findings into 24 from independent external cohorts without donor or cell-line overlap with training and 70 from cohorts sharing parent-study tumor or cell-line contexts.

For the GEO inhibitor studies, we ranked target kinases from predictions based on post-treatment RNA. To test sensitivity to the signaling priors, we set expression of the union of CollecTRI and PROGENy genes to zero without imputation (7,181 genes, representing 36.0% of the initial 19,938-gene vocabulary prior to filtering to 18,655 retained protein-coding genes [6,888 of 18,655, 36.9%]; Figure S7). For adaptive pathway convergence across 78 targeted agents in Tahoe-100M (Figure 2H), we traced 77 sign-concordant directed paths in SIGNOR 3.0 linking five targeted drug classes to four shared downstream signaling modules. For drug combinations, we defined feedback reactivation as a predicted ΔKSEA z score > +0.25 independently of synergy measurements. In DrugComb v1.4, we evaluated Bliss, ZIP, S-score, and the fraction of combinations with Bliss ≥ 10^33^. In Sanger GDSC², we evaluated the shift in midpoint viability (Δ*X*_MID_) and compared the predictions with kinase ΔmRNA, PROGENy, and Loewe scores^34^ (Table S2).

We modeled each protein complex with and without explicit phosphorylation using AlphaFold 3 v3.0.1^36^, generating five diffusion samples per state. The 25 complexes comprised eight positive controls and 17 candidate adaptive switches, including three newly nominated switches at previously uncharacterized sites and 14 switches with SIGNOR annotations and a 24-h rebound. Examples included FOXO4 pS262–YWHAZ^35^, STAT5A pS780–YWHAZ, NFKB1 pS937–YWHAZ, NFKB1 pS851–YWHAZ, SOX9 pS199–KPNA2, MYC pS86–PIN1, and DNMT1 pS143–YWHAZ. We recorded the interface predicted TM score (ipTM), the difference in mean ipTM between states across the five diffusion samples (phosphorylated minus unphosphorylated, ΔipTM), and interchain predicted aligned error (PAE, Å) (Figures 2J and S7; Table S2). We modeled β-catenin complexes separately.

#### Tumor driver, ubiquitin-mediated degradation, single-cell, and spatial analyses

We adjusted for cancer type in analyses of somatic drivers and paralogous kinases in TCGA and paired CPTAC tumors excluded from training. We defined driver–kinase pairs with little change in kinase mRNA by |d| < 0.30 and evaluated each using four substrate resources: PhosphoSitePlus, SIGNOR, OmniPath, and Cantley PSSMs^16,74,96,97^. For paralogs in the same pathway, we examined full-length ESM-2 domain and distal docking features, kinase-specific OmniPath substrates, and the relative abundance of cyclins or scaffolds. Whereas standard driver and paralog comparisons evaluated the 1,268 non-training CPTAC tumors (475 development plus 793 held-out), dark-kinase substrate MS validation across 10 exome-sequenced cancer types used the harmonized 1,281-tumor LinkedOmicsKB WES–MS freeze^7^; sensitivity analyses masked the mutated driver transcript itself at inference across 24 driver–kinase pairs (Figure S8F). Additional analyses covered kinase fusions, loss of proline at position +1, tumor suppressor gene dosage, and homologous recombination deficiency in solid tumors (Figures 3, S8, and S9; Table S3). For DepMap CRISPR dependency screening across 1,208 cell lines and 254 unique driver–kinase pairs, we selected the stronger of the matched-lineage synthetic-lethality test and the lineage- and kinase-mRNA-adjusted pan-cancer test, nominating candidates with a dependency shift > 0.18 and nominal P < 0.05 (with pan-cancer and within-lineage Benjamini–Hochberg FDR values reported in Source Data Figure 3).

For *CTNNB1* exon 3, we compared 33 mutant and 304 wild-type tumors across the five CPTAC cohorts with exon 3 genotypes (337 multi-omic tumors: 271 steady-state training and 66 non-training evaluation tumors, with a sensitivity analysis restricted to the 66 non-training tumors, comprising 6 mutant and 60 wild-type; Table S3). We compared predictions with paired MS measurements, scored the cis effect of 20 patient-derived exon 3 sequences on phosphorylation propensity, and evaluated downstream Wnt target expression (five-gene Wnt score: *AXIN2*, *LEF1*, *NKD1*, *LGR5*, and *TCF7*). We modeled BTRC bound to wild-type, D32Y, or G34R β-catenin^38^ and 14-3-3ζ (YWHAZ) bound to β-catenin phosphorylated at S675 or S552 using AlphaFold 3 v3.0.1.

For each of the 14,936 tumor pseudobulk profiles, we resolved ties using average ranks and standardized predictions across the 33,101 core sites to mean zero and SD one to reduce library-size effects. We calculated KSEA on abundance-adjusted signals for kinases with at least 10 OmniPath substrates. We compared discrimination of cell states by KSEA, kinase mRNA, and predicted parent-protein abundance within shared datasets and used 2,000 stratified paired bootstrap replicates for the overall comparison (Table S3).

For independent QuRIE-seq measurements^44^ of B cell receptor activation and ibrutinib treatment across 3,978 cells aggregated into 77 micropools, we decoded canonical biochemical phosphosites directly through the residue tower across all 33 profiled intracellular phospho-antibodies. For out-of-catalog epitopes, we scored sites directly from sequence, ESM-2, and AlphaFold 3D structural features weighted by the frozen out-of-sample transfer scalar without KSEA substitution. We compared total site predictions across micropools and abundance-adjusted site predictions across single cells against parent mRNA. We defined the primary comparison set of 12 B cell receptor pathway readouts independently of model predictions by requiring a mean raw count ≥ 1.0 per cell, treatment responsiveness across conditions (one-way ANOVA P < 10⁻¹⁰), and split-half micropool reliability r ≥ 0.30, alongside sensitivity analyses across all 18 pathway readouts and all 33 antibodies (Figure 4A; Source Data Figure 4).

Across 186 Visium and GeoMx cohorts, including 98 additional Visium cohorts, we assessed spatial coherence using symmetric silhouette scores on matched pathway features. We standardized features within cohorts and applied k-means clustering (K = 4) to identical feature sets in each modality. In GeoMx regions, we evaluated phospho-antibody hotspot detection by AUROC, computed channel-wise correlations, and assessed spatial association by bivariate Moran’s I. For Visium CytAssist, we used bivariate Moran’s I to compare predictions with spatial protein abundance. We analyzed spots with zero transcript counts and adjusted partial correlations for compartment composition (Figures S10, S20, and S21; Table S3).

We derived eight signaling programs by unsupervised analysis of 210,662 atlas profiles. In TCGA, we fitted Cox models stratified by cancer type, sequentially adding clinicopathological features, immune covariates, and substrate mRNA. To assess the reproducibility of age-adjusted Cox z scores for 156 kinases across SCAN-B (GSE96058), CGGA (969 survival-evaluable patients across the 325- and 693-sample RNA-seq cohorts), and IMvigor210, we permuted kinase labels 5,000 times. In SCAN-B, we also adjusted for clinical variables and proliferation (Figures 4, S10, and S11; Table S3).

We reconstructed spatial signaling from 9,544 TCGA H&E slides covering 55,815 microdomains and 14.99 million segmented cells. We used the pretrained DINOv2 ViT-G/14 image encoder^46^ and the Phoenix conditional flow model^45^ to infer spatial gene expression from H&E images. Following the Phoenix protocol, we used cancer-conditioned hierarchical ridge regression with fivefold out-of-fold prediction to expand the 377-gene 10x Xenium Human Multi-Tissue and Cancer anchor panel profiles (376 retained protein-coding genes; pseudobulk and niche) to the full transcriptome. We compared the resulting predictions with TCPA RPPA measurements in 6,478 tumors both across and within cancer types, and with MS measurements in 84 paired TCGA–CPTAC tumors. In a clear cell renal cell carcinoma (ccRCC) section, we used five spatially contiguous block folds and block-preserving spatial permutations (accounting for spatial autocorrelation) to compare H&E-derived signaling with 27-plex Xenium protein immunofluorescence across 42,345 whole-slide grid units (45 μm) and a 1,682-unit invasive-margin region (Figures 4G and S11A). For Figure 7R, we registered the 690,322 segmented Xenium cells to the H&E image and aggregated RNA counts from the 377-gene panel, which omits *FLT4*, in 60-μm grid regions containing at least five cells. We normalized counts to 10,000 per region, applied a log₂(x + 1) transform, and used a ridge projection fitted to TCGA-KIRC profiles to reconstruct transcriptomes for SCP2000. We compared the mean predicted signal at VEGFR3 Y1230 and Y1231 with mean CD31 protein staining across regions. For display, regional scores were interpolated onto cell coordinates. We compared the protein-adjusted four-site FGFR1 score with PanCK and α-SMA staining. To resolve the tumor–stromal interface at 35-μm spacing (Figure 4J), we applied the same pretrained DINOv2 ViT-G/14 encoder and Phoenix conditional flow checkpoint independently to each tile. Conditioned on the tile’s image embedding, we integrated the flow from eight independent Gaussian initializations using a fixed-step fourth-order Runge–Kutta solver. We used the mean expression across draws to estimate the conditional expectation and the standard deviation to quantify sampling variability.

Across the 29 of 32 TCGA survival cohorts with at least 10 paired interface slides, we paired regions within slides to compare proximal and distal fibroblasts (7,552 pairs), immune cells at and away from the tumor interface (8,962 pairs), and invasive fronts and tumor cores (1,149 pairs). We jointly modeled three ecotypes in Cox analyses of overall survival (8,038 patients) and progression-free interval (7,883 patients), stratifying by cancer type (32 types) and stage, and repeated the analysis in the subset with paired invasive-front and core regions. Nested multivariable concordance-index models sequentially adding TNM stage, age, sex, tumor purity, immune infiltration, proliferation, and bulk substrate-mRNA KSEA (Figure 4M) analyzed the subsets with complete covariates across all layers (5,256 patients across 17 cancer types for overall survival and 5,697 patients across 19 cancer types for progression-free interval). Using substrate-level KSEA activities, we defined the spatial boundary coupling score (SBCS) as immune interface signaling (LCK, ZAP70, SYK, JAK2, RIPK2, TBK1) minus stromal barrier signaling (PTK2, SRC, ROCK1, ROCK2, TGFBR2, PDGFRB). In 3,901 immune-infiltrated tumors, we compared the highest and lowest SBCS quartiles defined within cancer type and stage using Cox models stratified by both factors. We also compared the two groups defined by the median in all 3,901 patients (Figures 4I–N and S11G–H).

#### Organ toxicology and murine transcriptomic analyses

For 83 FDA-approved kinase inhibitors, we calculated log₂ phosphorylation of the target kinase itself and INKA scores in 5,686 normal donor–cell-type profiles and 155 HPA cell types (deduplicating target aliases such as PKCA/PRKCA to canonical HGNC symbols; 422-protein-kinase substrate-activity benchmarks evaluated the 79 protein-kinase inhibitors after excluding the four non-protein PI3K lipid-kinase inhibitors alpelisib, idelalisib, copanlisib, and duvelisib). We retained baseline differences between cell types. We compared these scores with adverse events in FAERS and SIDER 4.1 across seven organ categories, comprising six on-target kinase cell–toxicity axes and a hepatocyte metabolic-clearance reference axis, whereas hERG potassium-channel QT prolongation in cardiomyocytes served as a non-kinase negative control. For multi-target inhibitors, we also evaluated the single most active target per cell type and computed partial Spearman correlations adjusting for log₂(target count) across single-lineage toxicities (diarrhea, rash, pneumonitis, and hypertension) and hematologic toxicities (myelosuppression and hemorrhage; Figure S13D). We assessed rank reproducibility among 185 healthy donors in the multi-organ atlas^99^ and 107 in the lung atlas^100^ and compared scores with adverse event incidence from 78 FDA labels. Separately from the full 83-drug comparison, we evaluated each of eight kinase families in turn as the held-out family without fitting parameters (Figures 5, S12, and S13; Table S4).

For phase 3 TKI-plus-ICI regimens and single-agent controls (Figure 5F), we defined the additive dual-mechanism organ score as *S*_dual_ = *S*_TKI_ + *0.65* × *S*_ICI_. Here, *S*_TKI_ blends normal single-cell (0.70) and HPA (0.30) target phosphorylation (equally weighting colonocytes/enterocytes and lamina propria microvascular endothelium in colonic mucosa), and *S*_ICI_ blends checkpoint-associated inflammatory kinase activities (JAK1, JAK2, TYK2, MAPK14, IKBKB, and RIPK1 [0.65] plus intraepithelial T/NK LCK [0.35]). We evaluated both within-organ ordering (n = 6 regimens per organ) and unstandardized 18-point cross-organ pooling (Figure S13F).

We applied the human model to mouse transcriptomes by mapping one-to-one orthologs and corresponding residues. We analyzed 58 Collaborative Cross strains^101^, host tissues from Novartis xenografts, paired mouse perturbation studies with three molecular assays, and longitudinal kidney and lung injury and drug reversal studies. We stratified site-level residual accuracy by conservation of the five residues on either side of each site. In the cross-species translational biopsy analysis (Figure 5I), murine injury-model shifts were compared directly with human liver fibrosis (14,195 orthologous sites), inflammatory bowel disease (14,887 sites), and chronic kidney disease (14,559 sites) biopsy MS phosphoproteomes, using measured human biopsy parent-protein log₂ fold changes at the same orthologous sites as the abundance comparator. We also compared inferred target activity with direct target transcript changes across murine target-inhibition cohorts (Figure S14F) and compared the organ distributions of all eight signaling programs (SP1–SP8) across 11 matched normal human and mouse organs (Figures 5C–5E, 5G–5L, and S14; Table S4).

#### Clinical trial and target-identification analyses

We averaged predicted phosphorylation across sites for each kinase and then subtracted the mean for KDR and FLT1 from the mean for LCK, IRAK1, and RIPK2. We stratified patients at the training-fold median in JAVELIN and the cohort median in IMmotion150. Cox models tested treatment interactions per SD of the continuous score (Table S5).

We evaluated mean inferred signaling across KDR, FLT1, and TEK in the three first-line sunitinib monotherapy cohorts (continuous per-SD meta-analysis and median-split Kaplan–Meier curves in Figure S16D; Table S5), KDR and FLT1 receptor phosphorylation in ICON7 (alongside KDR, FLT1, and TEK as a baseline comparator in Figure S16C), and mean phosphorylation at the two core LCK sites in CheckMate 025 (Figure S16A).

We extracted ten principal components each from the context (CF1–CF10) and program (UP1–UP10) representations of 1,890 training tumors and applied Varimax rotation. We projected trial samples onto these axes and included the norms of the context and program change vectors. We compared nivolumab (CheckMate 009, 010, and 025) with everolimus (025) for overall survival, applying Benjamini–Hochberg correction to the 22 treatment interaction tests (Figures 6I and S16E).

For each I-SPY2 arm, we calculated the AUROC for pCR using pretreatment target gene expression and inferred target pathway phosphorylation. We split each arm at its median phosphorylation score to compare pCR rates. For the ganitumab arm, the target expression score included *IGF1R* and *INSR* (Figure 6G). We separately evaluated *IGF1R* expression alone in the receptor analysis (Figure 7C). In the olaparib and veliparib arms (71 patients each), we averaged inferred phosphorylation across sites on ATM, ATR, CHEK1, CHEK2, and CDK2 to calculate the DDR score and compared its discrimination of pCR with that of the published seven-gene transcriptomic PARPi7 signature^41^ (Figure 3I).

We used SCP2000 to infer phosphosite responses to compounds profiled in Tahoe-100M and sci-Plex3. We matched perturbations to a regimen component or to compounds acting on the same target. For example, we used neratinib directly, BMS-536924 and BMS-754807 for IGF1R inhibition, and paclitaxel as a chemotherapy-backbone reference for the pembrolizumab combination in Figure 6G (as neither Tahoe-100M nor sci-Plex3 profiled an anti-PD-1 antibody). The reversal score was the negative inner product of the pretreatment tumor phosphorylation profile and the unit-normalized perturbation signature. For the arm-level comparison, we standardized the pathway and reversal scores within each arm and averaged them with equal weights. We evaluated reversal for the two MK-2206 arms jointly (Figures 6F and 6G; Table S5).

We evaluated GTEx-reference-weighted reversal signatures^102^ from Tahoe-100M and sci-Plex3 in 1,707 CCLE lines^60^ across 407 GDSC and PRISM screens^103,104^, alongside MKI67-adjusted drug-sensitivity screening across 726 kinase and targeted compound assays in CCLE (Figure S16H). Half-maximal inhibitory concentrations and areas under dose–response curves served as evaluation endpoints (Figures S17F and S17G).

For 29 of the 30 receptor tyrosine kinases surveyed in CPTAC (Table S6), we examined receptor phosphorylation by MS in tumors with high receptor mRNA (Figure 7A). We also evaluated VEGFR3 signaling in anti-VEGF trials and spatial cohorts, using the mean across all six inferred VEGFR3 sites in bulk clinical cohorts and the activation-loop autophosphorylation sites Y1230/Y1231 in single-cell, spatial, and histology analyses (with both readouts compared side by side in Table S6; Figures 7L–7R). In the I-SPY2 ganitumab arm (106 patients, including 58 hormone receptor-positive patients), we inferred 33,101 core site signals per pretreatment biopsy. We compared these profiles with the reversal signatures of BMS-536924 and BMS-754807 from sci-Plex3 and examined AKT pS473 and IGF1R pY1135/pY1136 in microdissected samples. We extended the IGF1R–PI3K–AKT–mTOR analysis to the 341 model–regimen pairs from six PDXE and four PDMR cohorts (Figures 7A–7E).

To assess ligand-associated receptor dependence, we selected 738 DepMap 26Q1 solid tumor lines in which both *EGFR* and *ERBB2* were wild type and nonamplified (copy number < 2.0), of which 283 lines had paired CRISPR Chronos dependency^62^ and GDSC2 sapitinib sensitivity profiles (34 high-signaling lines at z ≥ 1.25 versus 249 remaining lines; 277 lines with complete four-layer multi-omic profiles). We compared classifications based on site-level KSEA (z ≥ 1.25) with GDSC2 dose–response curves, DepMap CRISPR Chronos dependencies, PROGENy EGFR scores, and CCLE/MCLP RPPA measurements adjusted for receptor mRNA (Figures 7F–H and S18). As a sensitivity analysis, we repeated the EGFR dependency and sapitinib response comparisons in the subset of wild-type *EGFR*/*ERBB2* cell lines excluded from stage 1 steady-state proteomic training (Table S6). For SJS/TEN, we evaluated inferred JAK activity and abundance-adjusted effector site signals across clinical severity grades in GSE297863 (n = 23, comprising 13 healthy skin, 7 maculopapular exanthema, and 3 TEN biopsies, with 2,000-resample bootstrap, leave-one-out, and healthy-versus-maculopapular-exanthema [n = 20] sensitivity analyses), compared predictions against human TEN phosphoproteomics and microdissected spatial proteomics (10,273 features), and screened 361 Tahoe-100M compounds for reversal of the pathogenic phosphorylation profile across all 33,101 core sites (Figures 7I–7K and S19).

In ccRCC, we defined two distinct pathway scores: a receptor-level FGFR1 score (four-site p-FGFR1) averaging predicted phosphorylation across the activation-loop autophosphorylation site Y653 and C-terminal sites S790, S794, and S797 (Figures 7L–7R and S20C), and an adaptor-level FRS2 phosphorylation score (p-FRS2) averaging predicted phosphorylation across the 42 cataloged FRS2 phosphosites (Figures 4D and 4F). We examined localization in single-cell pseudobulk profiles and spatial sections and evaluated the concordance of both scores separately with CPTAC measurements of FRS2 S221 without adjustment, after adjustment for four endothelial markers (*PECAM1*, *CDH5*, *VWF*, and *CLDN5*), and after adjustment for nine endothelial and stromal markers (adding *COL1A1*, *COL1A2*, *FAP*, *ACTA2*, and *PDGFRB*). We tested the four-site FGFR1 score against objective response to infigratinib (BGJ398) in PDXE (n = 61) and against responses normalized to batch-matched vehicle controls (n = 63) to account for growth differences across histologies. Clinical analyses included 18 anti-VEGF cohorts, with multivariable analyses in six ccRCC arms (n = 1,008, comprising the five cohorts in Figure 7M [n = 956] plus TCGA-KIRC [n = 52]), a first-line lenvatinib cohort targeting both VEGFR and FGFR in hepatocellular carcinoma^105^ (n = 39; 38 RECIST-evaluable), and seven control cohorts without anti-VEGF treatment (n = 777). Additional controls included endothelial-free monolayer cultures and CRISPR data from 493 DepMap cell lines (Figures S20 and S21; Table S6).

#### Low-dimensional signaling spectrum, matched-dimension benchmarks, Jacobian attribution, and virtual-cell coupling

We quantified effective dimensionality as the Shannon effective rank exp( − ∑*_k_ p_k_* ln*p_k_*), where *p_k_* is the fraction of variance explained by singular component *k*. Across the 567 held-out CPTAC tumors, 379 Tahoe-100M drug perturbations, and 9,866 genome-wide K562 CRISPRi knockdowns (within the 14,316 Replogle perturbations), we compared four representation tiers: coding RNA (18,655 genes, including 4,922 CORUM 4.0 subunits and 3,726 CollecTRI regulon genes), predicted protein abundance, the 64-dimensional cell-state representation, and protein-adjusted phosphorylation profiles decoded from RNA across 33,101 core sites. To establish an experimental MS dimensionality reference on the same 567 held-out tumors while accounting for missingness and single-replicate technical variance in sparse single-shot TMT matrices across the 33,101-site core catalog (32,686 QC-evaluable sites; 31,160 catalog sites on proteins with paired abundance channels, 28,967 QC-evaluable), we computed the Shannon effective rank on the unsmoothed matrices, on densely observed sites with ≥80% coverage (432 total and 201 protein-adjusted sites), after subtracting an isotropic technical noise floor estimated from the median eigenvalue, and after five-iteration rank-32 SoftImpute low-rank completion of total and protein-adjusted MS residuals. On densely observed sites present in ≥50% of tumors (n = 3,192), we further simulated the effects of imposing the empirical MS missingness mask and adding Gaussian technical noise calibrated to empirical inter-replicate reproducibility (r = 0.59 for total phosphorylation and r = 0.45 for protein-adjusted residuals) onto the complete SCP2000-decoded matrix (Figures S22A and S22B; Tables S1 and S2).

In CPTAC, we compared rank-k projections of SCP2000 with PCA of RNA, pathways, or proteins at matched dimensions (k = 4–160). We measured correlations with MS-derived, abundance-adjusted KSEA scores for 159 kinases and linear centered kernel alignment (CKA) with ribosomal gene expression. To match sci-Plex3 drug perturbations to K562 CRISPRi targets, we tested 72 drugs with essential targets, including 34 essential-kinase inhibitors. We compared the 256-dimensional pre-projection hidden state of the SCP2000 encoder (upstream of the 64-dimensional cell-state programs) with 256-dimensional RNA PCA and with pretrained models at their native dimensions: Geneformer-V1 (256) and Geneformer-V2^106^ (768), scVI^107^ (128), and scGPT^108^ (512) (Figure S22C; Table S2).

For each of the 18,655 coding genes g in the held-out CPTAC tumors, we calculated the squared Frobenius norm of the Jacobian 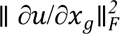 across three seeds, where *u* is the cell-state representation and *x_g_* is gene expression. We assessed alignment with canonical kinase modules at 32 dimensions and quantified overlap between 32-dimensional principal subspaces across CPTAC, 106 independent APOLLO lung tumors, and Tahoe-100M using the Grassmann subspace overlap 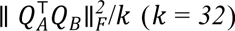. We tested PPCA imputation^95^ after randomly removing 0%–95% of genes, evaluating all 32,686 core sites. For L1000 (978 retained coding genes), NanoString PanCancer (765), 10x Xenium FFPE (471), and 10x Xenium Multi-Tissue (377-gene panel; 376 retained protein-coding genes), we restricted evaluation to sites whose parent genes were absent from the panel (29,890–32,223 sites, depending on the panel) (Figures S22D and S22E; Table S2).

Using genetic knockdown data, we projected protein-adjusted phosphorylation onto the 64-dimensional SCP2000 representation and matched transcript levels onto the first 64 RNA principal components. For each projection, we fitted ridge regression models to predict sites on nuclear transcription factors from sites on other proteins. We tested both mappings on drug perturbation MS data from 215 of 230 benchmarKIN profiles^66^ and 59 Hijazi experiments^65^. For virtual-cell analyses, we supplied SCP2000 with simulated post-treatment transcriptomes from Arc STATE^67^ or Tahoe-x1^68^ (70 million and 1.3 billion parameters). No measured post-treatment RNA was used as input. We evaluated the resulting rankings of JAK inhibitors against human skin MS data^63^ and TEN skin biopsies (GSE297863) (Figure S22F; Table S2).

#### Computational resources

We implemented SCP2000 in Python and PyTorch^109^ with deterministic IEEE-754 single-precision arithmetic (float32), disabling TF32 and automatic mixed precision. We trained each model on one NVIDIA RTX 3090 GPU (24 GB) and ran single-sample and cohort inference on CPUs. For AlphaFold 3 v3.0.1 multimer predictions, we specified phosphorylated residues using Chemical Component Dictionary codes and used five random seeds per state (Key Resources Table; Table S1).

### QUANTIFICATION AND STATISTICAL ANALYSIS

We quantified site-, kinase-, and sample-level associations by Pearson’s r or Spearman’s ρ, using two-sided tests and 95% CIs from 2,000 nonparametric bootstrap resamples. We used two-sided Wilcoxon signed-rank tests for paired observations, two-sided Mann–Whitney U tests for independent groups, and Fisher’s exact tests for categorical enrichment. We controlled the FDR by the Benjamini–Hochberg procedure. We measured binary discrimination by AUROC and AUPRC and summarized rankings by median percentile rank. Unless otherwise specified, we estimated empirical null distributions from 1,000–2,000 permutations preserving the structure of the data.

We fitted Cox proportional hazards models stratified by cancer type or trial (Figures 4M–N, 6, and 7). We assessed proportional hazards with Schoenfeld residuals and collinearity with variance inflation factors. We tested treatment-by-biomarker interactions by likelihood-ratio tests of nested models. We pooled estimates using DerSimonian–Laird random-effects and inverse-variance fixed-effect meta-analyses and quantified heterogeneity by I².

For I-SPY2, we calculated conditional mutual information *I*(*Y*;*S* ∣*C*) between pCR ( *Y*) and the biomarker score (*S*), conditioning jointly on hormone receptor status, HER2 status, and PAM50 subtype (*C*). We corrected the estimates for bias within each arm and averaged them across arms weighted by the number of evaluable patients.

For the treatment allocation analysis, we scored eligible regimens for each participant. In Figure 6H, we combined pathway and reversal scores across the eight arms with matched targeted perturbation profiles and used pathway scores for the three arms without arm-specific targeted reversal scores (pembrolizumab, which lacked an anti-PD-1 perturbation profile, and the two MK-2206 arms, for which reversal was evaluated only jointly). Accounting for I-SPY2 response-adaptive randomization across hormone receptor × HER2 × MammaPrint eligibility blocks, we estimated the counterfactual pCR rate expected under assignment to each patient’s highest-ranked biomarker-eligible arm within each receptor subtype using doubly robust augmented inverse-probability weighting (DR-AIPW, with propensity scores estimated within adaptive randomization strata), Hájek inverse-probability weighting, and g-computation across 2,000 stratified bootstrap resamples. We calculated the change in pCR in percentage points relative to the observed rate in the population evaluable for each method. RPPA analyses used the subset with matched measurements (Figures 6H, S15G, S17B, and S17E; Table S5).

Per-site Pearson correlation benchmarks in Figure 1C evaluated 11 methods without zero-imputation: SCP2000, sciPENN, scPair, scButterfly, scTranslator, DeepGxP, predicted parent protein, measured parent protein, Guan-DREAM, scLinear, and parent mRNA. Evaluation spanned the shared 23,824-site training-observed intersection, 4,721 withheld phosphosites, and 157 sites (<30% sequence identity or no detectable BLAST hit) on proteins without core-panel training sites, alongside full-panel evaluation across all 32,686 evaluable core sites (Figure 1B; Table S2). Within-cohort discrimination of abnormal phosphorylation at thresholds of ±1 SD^24^ was evaluated against a cohort-mean baseline across the 23,139 core sites meeting the ±1 SD event criterion across cohorts, both before and after explicitly subtracting each cohort mean, and stratified across the most variable 20% of sites, training-observed sites, withheld sites, and abundance-decoupled sites (Figure S2A; Table S1).

Following Miller et al.^24^, for each query profile *i* among *M* candidates, we ranked candidate reference shift profiles by the *L_1_* distance between standardized predicted and reference shift vectors and defined the perturbation discrimination score as PDS*_i_* = *1* − *r_i_*/(*M* − *1*), where *r_i_*∈ [*0*,*M* − *1*] is the zero-based rank of the true match with half-tie adjustment (*1.0* for an exact top-1 match and *0.5* under random ranking); we then averaged PDS*_i_* across queries. We calculated PDS for two tasks: matching individual donor tumor-versus-normal shifts across 197 paired tumor–normal tissue donors (within the 204 normal adjacent tissue specimens) relative to a mean-shift baseline, and ranking inhibited target kinases across 85 held-out GEO kinase-inhibitor contrasts relative to predicted parent protein (*F*) and Guan-DREAM (Tables S1 and S2).

Using a 2 × 2 multiple-testing sensitivity framework crossing FDR procedure (Benjamini–Hochberg versus Benjamini–Yekutieli, which controls FDR under arbitrary dependence) with null-distribution specification^110^ (theoretical parametric null versus structure-preserving permutation null), we assessed discovery stability at q < 0.05 across intra-protein switch tests, proteomic benchmarks, spatial analyses (42 Visium CytAssist tests and 323 ccRCC compartment-deconvolution tests), and the 407 CCLE drug-sensitivity screens comparing phosphorylation and CMap transcriptional reversal scores (Tables S2, S3, and S5).

### DATA AND CODE AVAILABILITY

The SCP2000 Atlas provides interactive access to inferred phosphorylation profiles. For controlled-access cohorts, the portal displays only summary statistics. The code is on GitHub. Hugging Face hosts the model weights and Source Data and Tables S1–S6. The dataset and software summary table below lists the original data sources and permanent Zenodo archives. ChatGPT (OpenAI) and Gemini (Google) were used to assist in refactoring and documenting analysis and deterministic plotting scripts; all released scripts were executed and verified directly against the archived source datasets.

#### Datasets, biological priors, and software

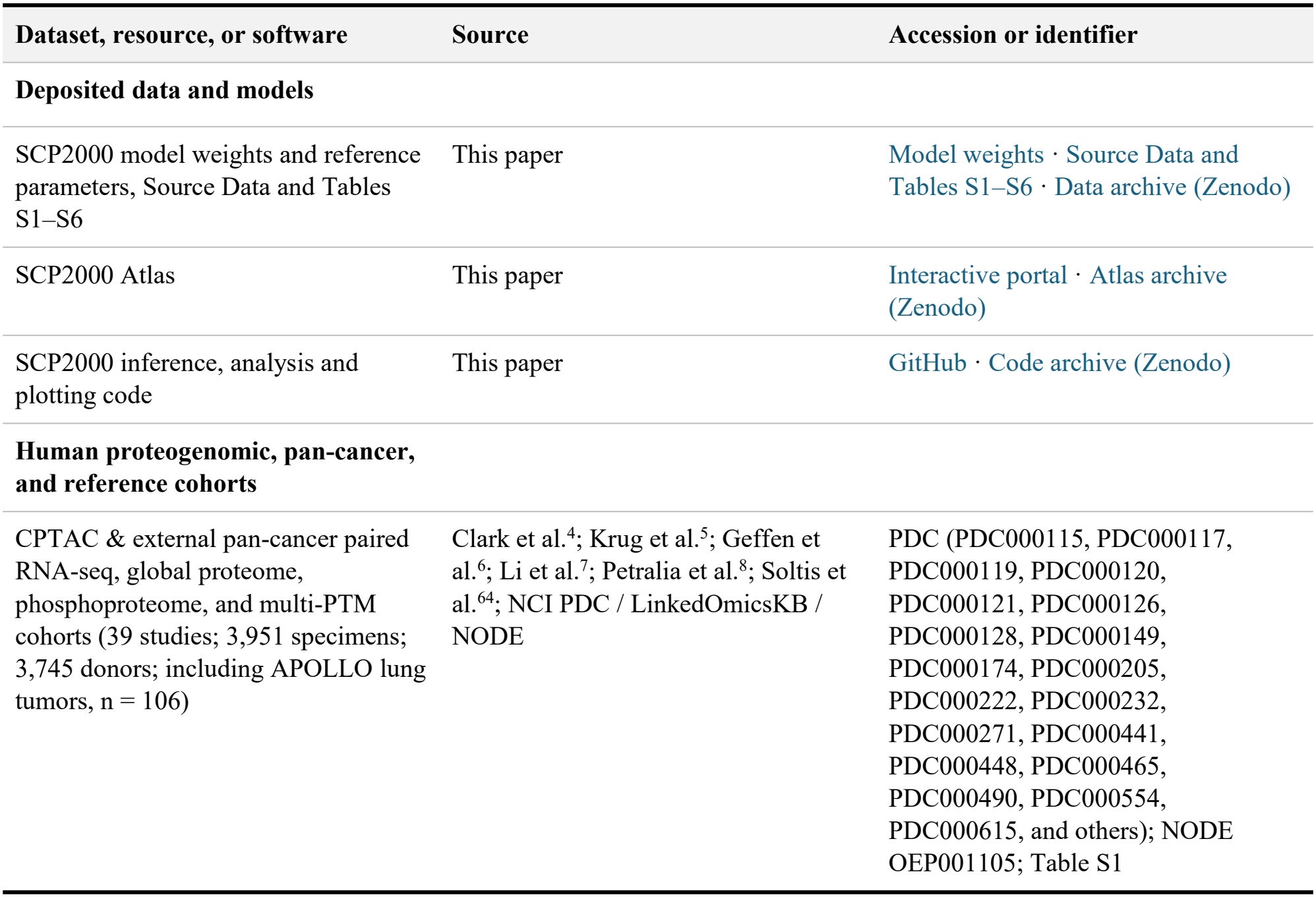
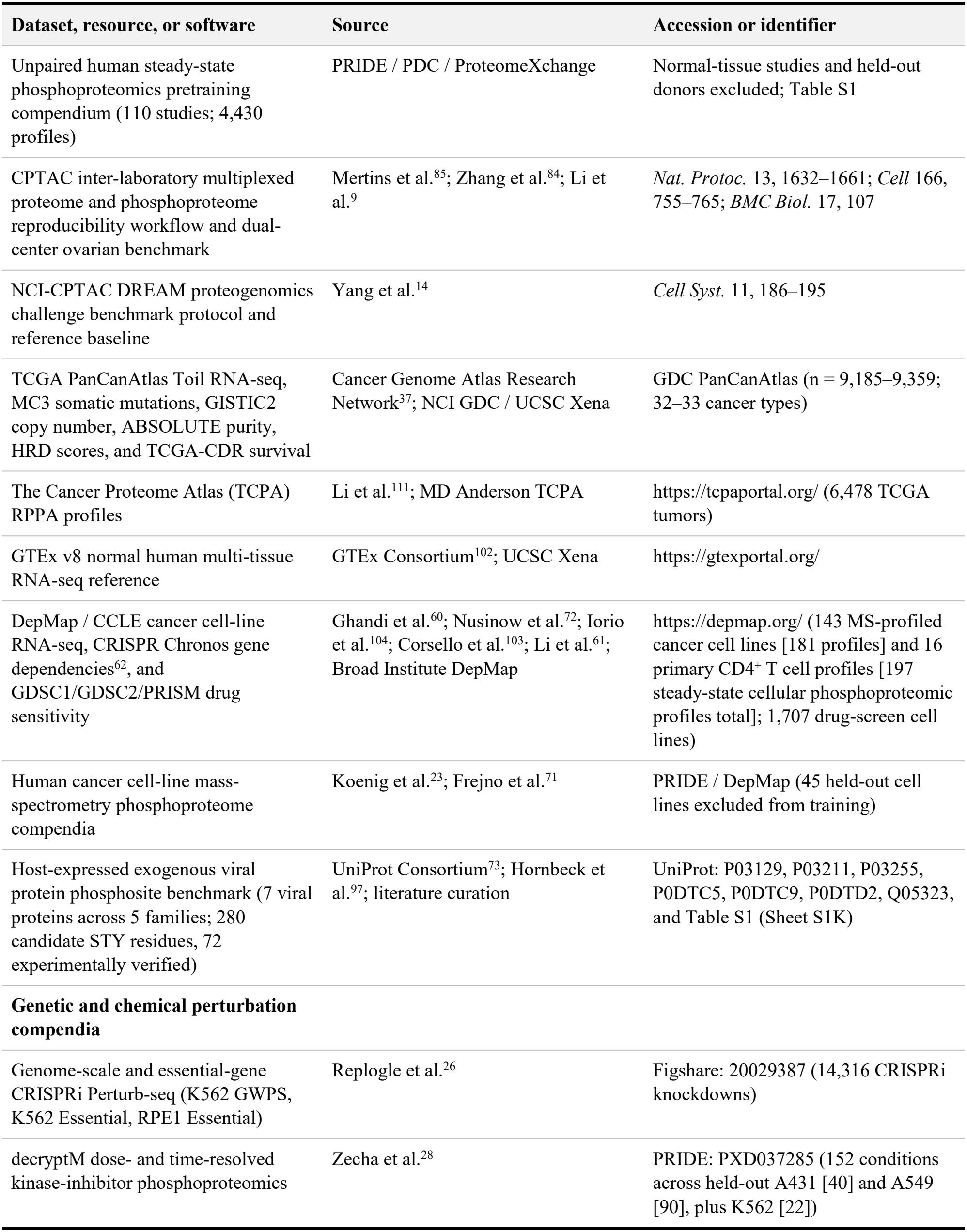
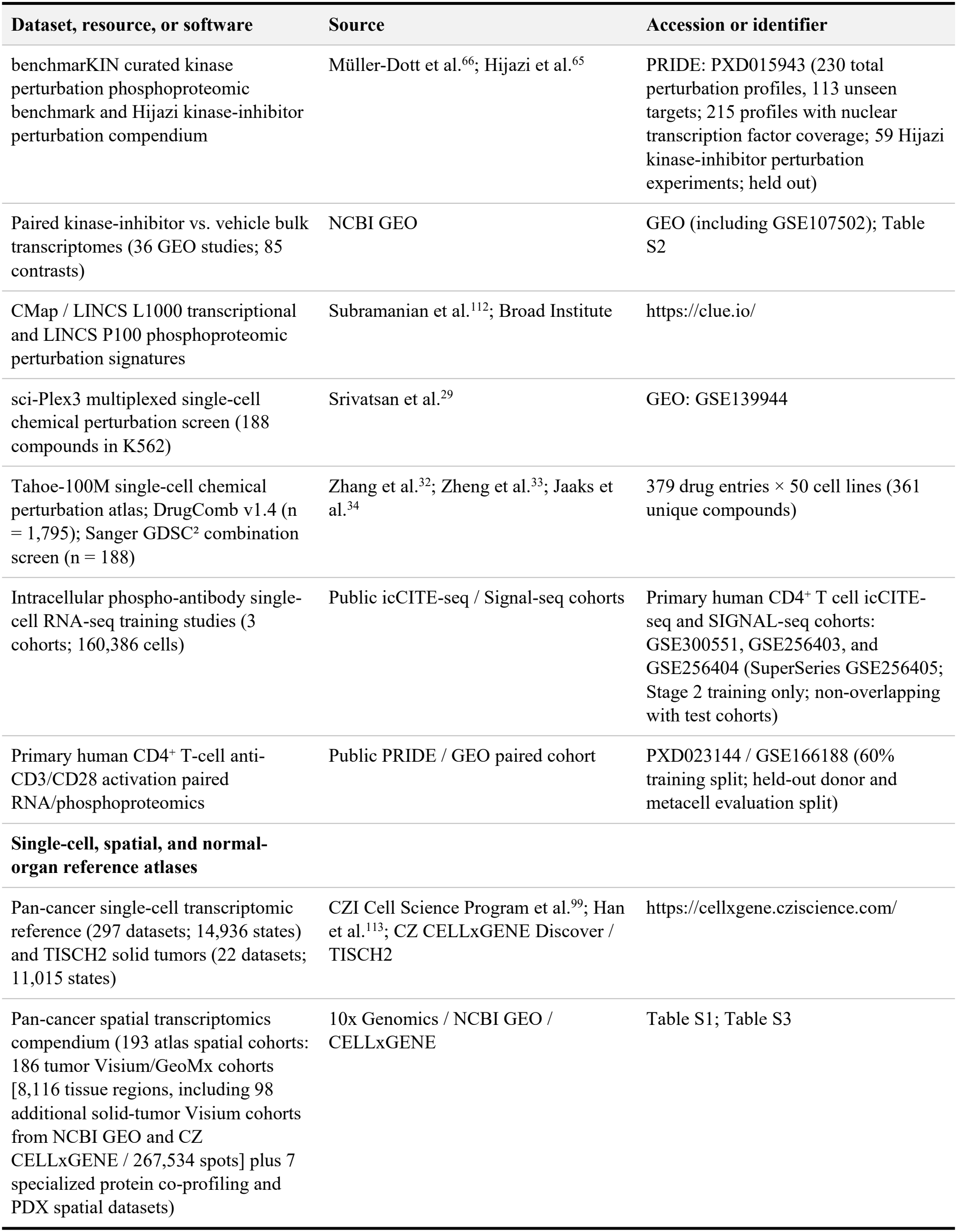
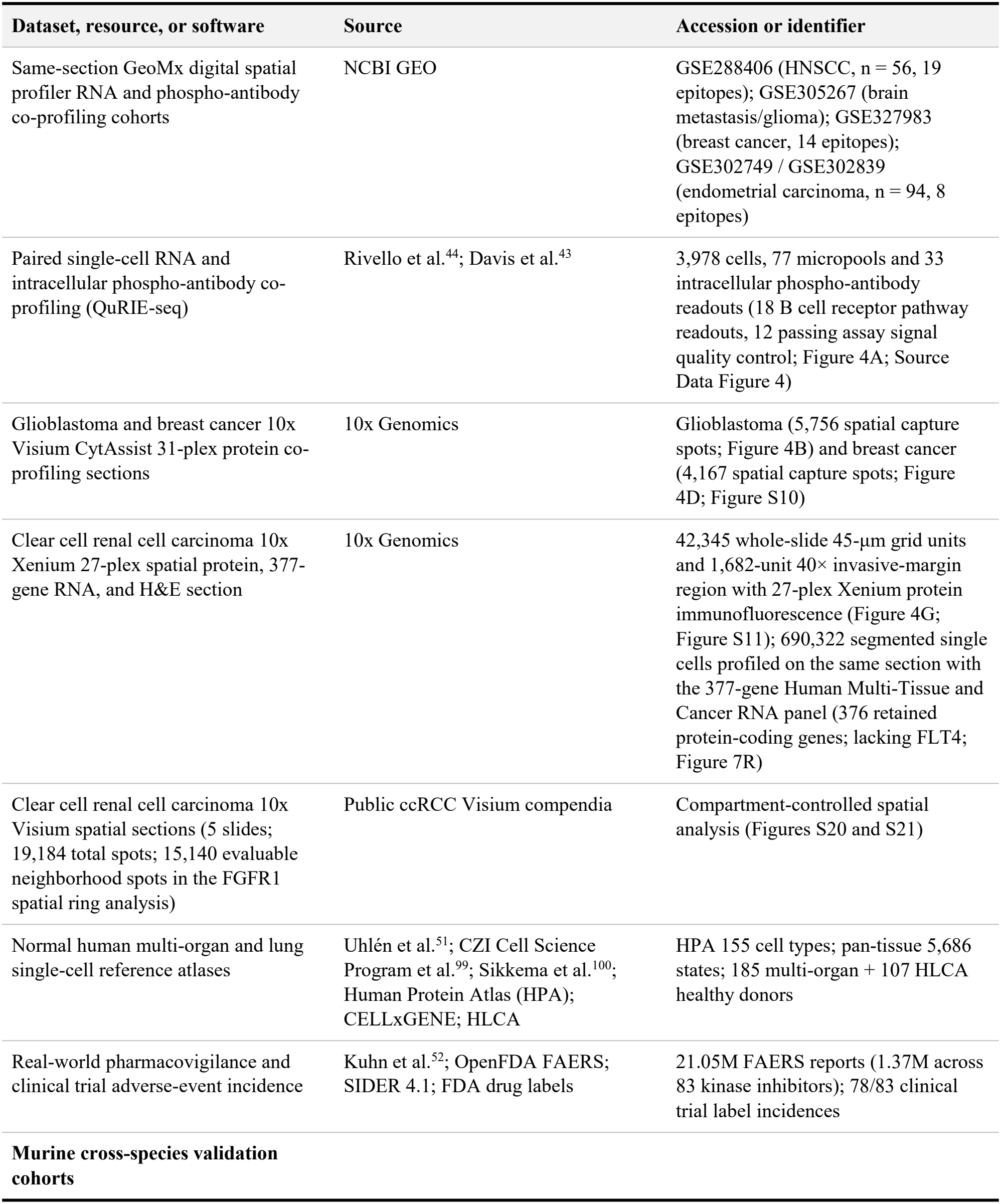
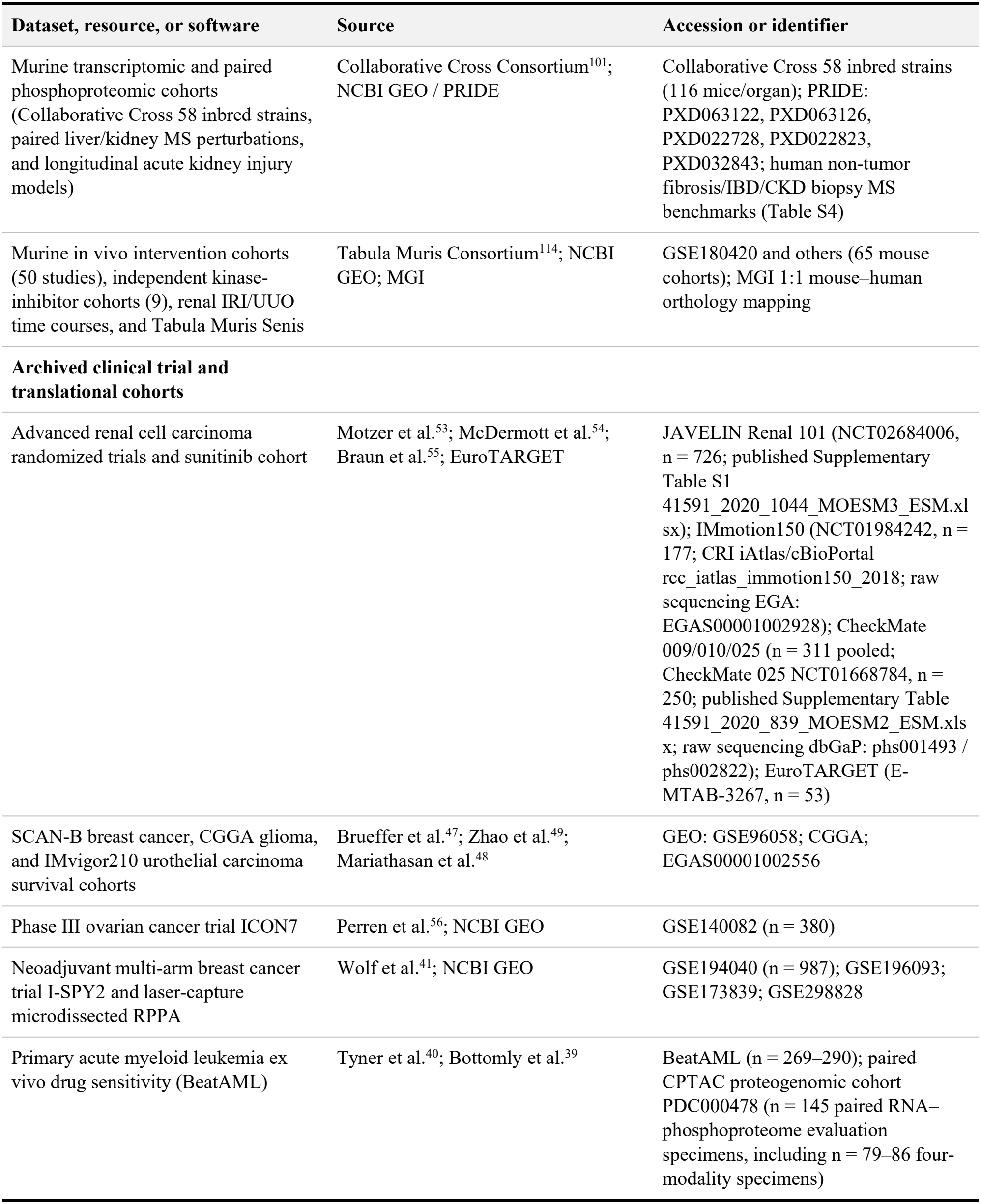
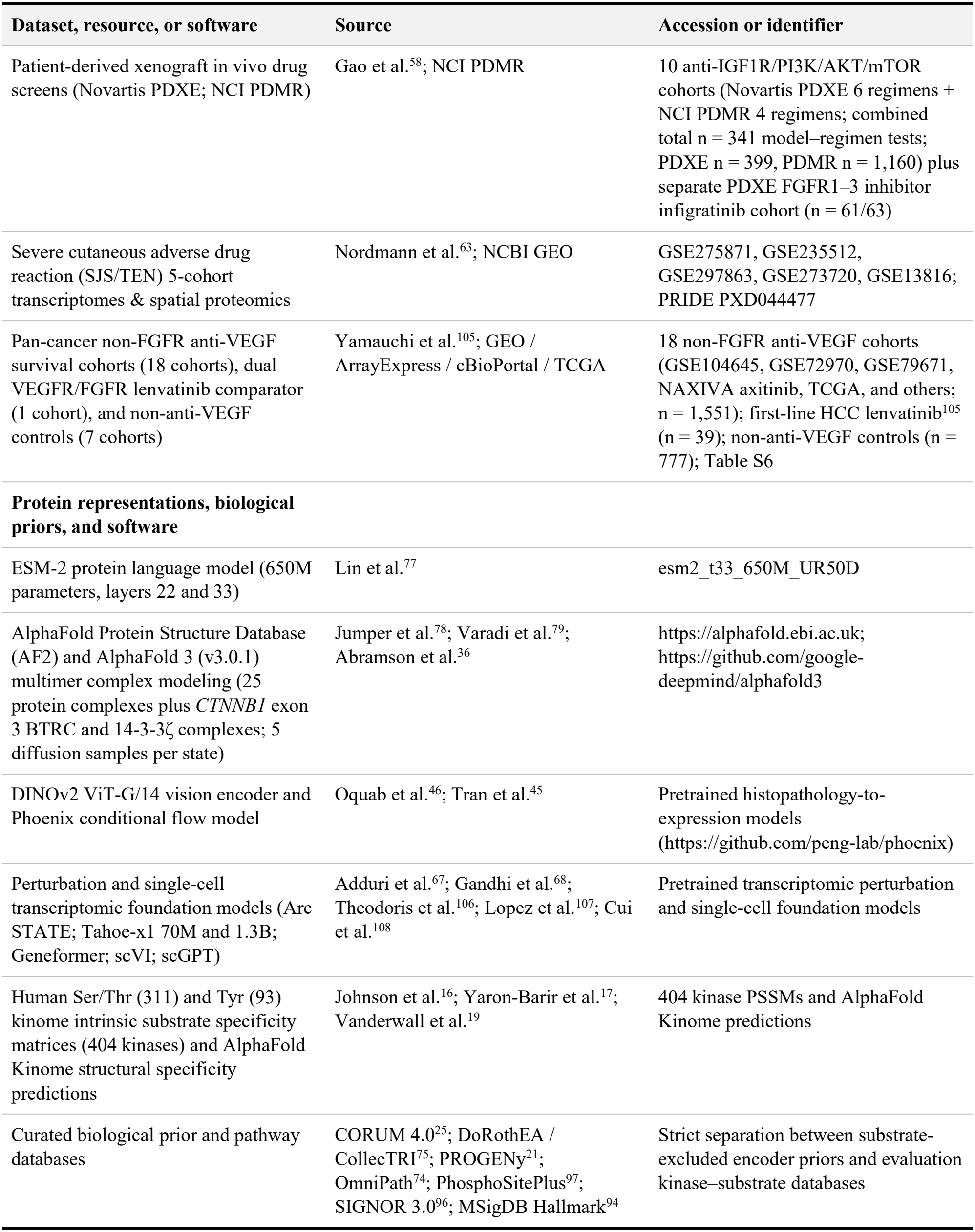
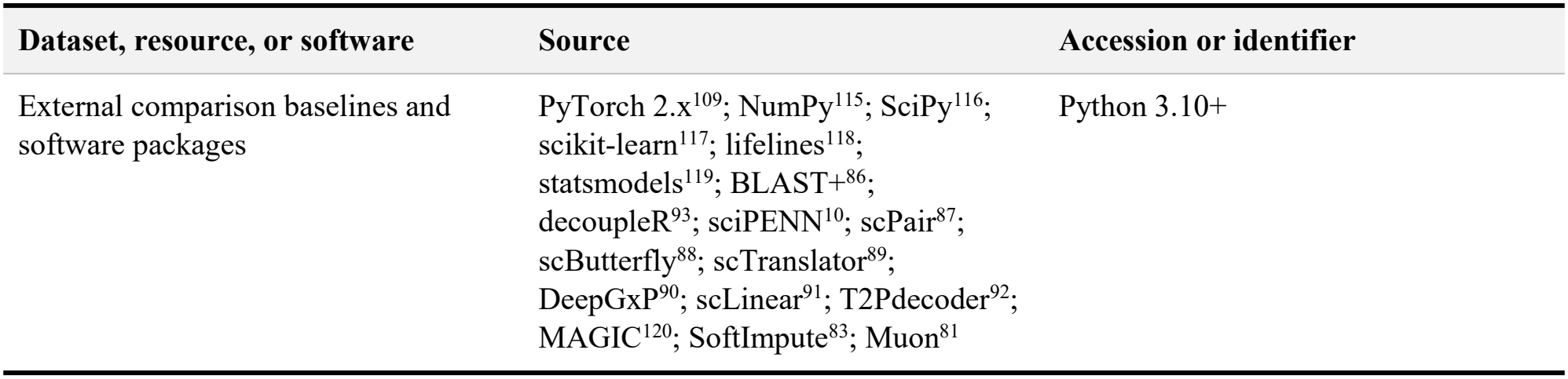

## SUPPLEMENTARY INFORMATION

**Supplementary Information (SCP2000_Supplementary_Information.pdf).** Supplementary Figures S1–S22, figure legends, supplementary table descriptions, and supplementary references.

**Table S1 (Table_S1.xlsx).** Cohort metadata and cross-cohort prediction benchmarks (11 data worksheets, S1A–S1K).

**Table S2 (Table_S2.xlsx).** Model ablations and perturbation validation benchmarks (16 data worksheets, S2A–S2P).

**Table S3 (Table_S3.xlsx).** Somatic driver signaling and spatial compartment analyses (10 data worksheets, S3A–S3J).

**Table S4 (Table_S4.xlsx).** Organ toxicity profiles of kinase inhibitors and murine in vivo validation (10 data worksheets, S4A–S4J).

**Table S5 (Table_S5.xlsx).** Treatment-interaction models and regimen allocation analyses in randomized clinical trials (13 data worksheets, S5A–S5M).

**Table S6 (Table_S6.xlsx).** Multi-omic and clinical analyses of discordance between target expression and phosphorylation (16 data worksheets, S6A–S6P).

## REFERENCES

1. Manning, G., Whyte, D.B., Martinez, R., Hunter, T., and Sudarsanam, S. (2002). The protein kinase complement of the human genome. Science 298, 1912–1934.

2. Ochoa, D., Jarnuczak, A.F., Viéitez, C., Gehre, M., Soucheray, M., Mateus, A., Kleefeldt, A.A., Hill, A., Garcia-Alonso, L., Stein, F., et al. (2020). The functional landscape of the human phosphoproteome. Nat. Biotechnol. 38, 365–373.

3. Cohen, P., Cross, D., and Jänne, P.A. (2021). Kinase drug discovery 20 years after imatinib: progress and future directions. Nat. Rev. Drug Discov. 20, 551–569.

4. Clark, D.J., Dhanasekaran, S.M., Petralia, F., Pan, J., Song, X., Hu, Y., Da Veiga Leprevost, F., Reva, B., Lih, T.-S.M., Chang, H.-Y., et al. (2019). Integrated proteogenomic characterization of clear cell renal cell carcinoma. Cell 179, 964–983.

5. Krug, K., Jaehnig, E.J., Satpathy, S., Blumenberg, L., Karpova, A., Anurag, M., Miles, G., Mertins, P., Geffen, Y., Tang, L.C., et al. (2020). Proteogenomic landscape of breast cancer tumorigenesis and targeted therapy. Cell 183, 1436–1456.

6. Geffen, Y., Anand, S., Akiyama, Y., Yaron, T.M., Song, Y., Johnson, J.L., Govindan, A., Babur, Ö., Li, Y., Huntsman, E., et al. (2023). Pan-cancer analysis of post-translational modifications reveals shared patterns of protein regulation. Cell 186, 3945–3967.

7. Li, Y., Porta-Pardo, E., Tokheim, C., Bailey, M.H., Yaron, T.M., Stathias, V., Geffen, Y., Imbach, K.J., Cao, S., Heiman, D.I., et al. (2023). Pan-cancer proteogenomics connects oncogenic drivers to functional states. Cell 186, 3921–3944.

8. Petralia, F., Ma, W., Yaron, T.M., Caruso, F.P., Tignor, N., Wang, J.M., Charytonowicz, D., Johnson, J.L., Huntsman, E.M., Marino, G.B., et al. (2024). Pan-cancer proteogenomics characterization of tumor immunity. Cell 187, 1255–1277.

9. Li, H., Siddiqui, O., Zhang, H., and Guan, Y. (2019). Joint learning improves protein abundance prediction in cancers. BMC Biol. 17, 107.

10. Lakkis, J., Schroeder, A., Su, K., Lee, M.Y.Y., Bashore, A.C., Reilly, M.P., and Li, M. (2022). A multi-use deep learning method for CITE-seq and single-cell RNA-seq data integration with cell surface protein prediction and imputation. Nat. Mach. Intell. 4, 940–952.

11. Liu, Y., Beyer, A., and Aebersold, R. (2016). On the dependency of cellular protein levels on mRNA abundance. Cell 165, 535–550.

12. Buccitelli, C., and Selbach, M. (2020). mRNAs, proteins and the emerging principles of gene expression control. Nat. Rev. Genet. 21, 630–644.

13. Li, H., and Guan, Y. (2020). Machine learning empowers phosphoproteome prediction in cancers. Bioinformatics 36, 859–864.

14. Yang, M., Petralia, F., Li, Z., Li, H., Ma, W., Song, X., Kim, S., Lee, H., Yu, H., Lee, B., et al. (2020). Community assessment of the predictability of cancer protein and phosphoprotein levels from genomics and transcriptomics. Cell Syst. 11, 186–195.

15. Ma, W., Kim, S., Chowdhury, S., Li, Z., Yang, M., Yoo, S., Petralia, F., Jacobsen, J., Li, J.J., Ge, X., et al. (2021). DreamAI: algorithm for the imputation of proteomics data. bioRxiv, doi:10.1101/2020.07.21.214205.

16. Johnson, J.L., Yaron, T.M., Huntsman, E.M., Kerelsky, A., Song, J., Regev, A., Lin, T.-Y., Liberatore, K., Cizin, D.M., Cohen, B.M., et al. (2023). An atlas of substrate specificities for the human serine/threonine kinome. Nature 613, 759–766.

17. Yaron-Barir, T.M., Joughin, B.A., Huntsman, E.M., Kerelsky, A., Cizin, D.M., Cohen, B.M., Regev, A., Song, J., Vasan, N., Lin, T.-Y., et al. (2024). The intrinsic substrate specificity of the human tyrosine kinome. Nature 629, 1174–1181.

18. Wen, B., Wang, C., Li, K., Han, P., Holt, M.V., Savage, S.R., Lei, J.T., Dou, Y., Shi, Z., Li, Y., et al. (2025). DeepMVP: deep learning models trained on high-quality data accurately predict PTM sites and variant-induced alterations. Nat. Methods 22, 1857–1867.

19. Vanderwall, D.R., Huttlin, E.L., Mintseris, J., Yaron-Barir, T.M., Johnson, J.L., Dong, K.D., Bott, A.J., He, Y., Schroeter, C.B., Frere, G.A., et al. (2026). An AI-enabled structural atlas decodes kinase specificity across the human proteome. Nat. Biotechnol., doi:10.1038/s41587-026-03239-5.

20. Casado, P., Rodriguez-Prados, J.-C., Cosulich, S.C., Guichard, S., Vanhaesebroeck, B., Joel, S., and Cutillas, P.R. (2013). Kinase-substrate enrichment analysis provides insights into the heterogeneity of signaling pathway activation in leukemia cells. Sci. Signal. 6, rs6.

21. Schubert, M., Klinger, B., Klünemann, M., Sieber, A., Uhlitz, F., Sauer, S., Garnett, M.J., Blüthgen, N., and Saez-Rodriguez, J. (2018). Perturbation-response genes reveal signaling footprints in cancer gene expression. Nat. Commun. 9, 20.

22. Wiredja, D.D., Koyutürk, M., and Chance, M.R. (2017). The KSEA App: a web-based tool for kinase activity inference. Bioinformatics 33, 3489–3491.

23. Koenig, C., Cho, H., Emdal, K.B., Piga, I., Sabatier, P., Lozano-Juárez, S., Martinez-Val, A., and Olsen, J.V. (2026). A phosphoproteome atlas of human cell lines reveals the landscape of kinase activity. Nat. Struct. Mol. Biol. 33, 1561–1574.

24. Miller, H.E., Mejia, G.M., Leblanc, F.J.A., Swain, B., Wang, B., and de Lima Camillo, L.P. (2026). Deep learning perturbation models can outperform baselines on calibrated metrics. Nat. Biotechnol., doi:10.1038/s41587-026-03307-w.

25. Tsitsiridis, G., Steinkamp, R., Giurgiu, M., Brauner, B., Fobo, G., Frishman, G., Montrone, C., and Ruepp, A. (2023). CORUM: the comprehensive resource of mammalian protein complexes—2022. Nucleic Acids Res. 51, D539–D545.

26. Replogle, J.M., Saunders, R.A., Pogson, A.N., Hussmann, J.A., Lenail, A., Guna, A., Mascibroda, L., Wagner, E.J., Adelman, K., Lithwick-Yanai, G., et al. (2022). Mapping information-rich genotype-phenotype landscapes with genome-scale Perturb-seq. Cell 185, 2559–2575.

27. Kabella, N., Bayer, F.P., Stamatiou, K., Abele, M., Sakhteman, A., Chang, Y.-C., Wagner, V., Gabriel, A., Krumm, J., Reinecke, M., et al. (2025). Proteomic analyses identify targets, pathways, and cellular consequences of oncogenic KRAS signaling. Sci. Signal. 18, eadt6552.

28. Zecha, J., Bayer, F.P., Wiechmann, S., Woortman, J., Berner, N., Müller, J., Schneider, A., Kramer, K., Abril-Gil, M., Hopf, T., et al. (2023). Decrypting drug actions and protein modifications by dose- and time-resolved proteomics. Science 380, 93–101.

29. Srivatsan, S.R., McFaline-Figueroa, J.L., Ramani, V., Saunders, L., Cao, J., Packer, J., Pliner, H.A., Jackson, D.L., Daza, R.M., Christiansen, L., et al. (2020). Massively multiplex chemical transcriptomics at single-cell resolution. Science 367, 45–51.

30. Chandarlapaty, S., Sawai, A., Scaltriti, M., Rodrik-Outmezguine, V., Grbovic-Huezo, O., Serra, V., Majumder, P.K., Baselga, J., and Rosen, N. (2011). AKT inhibition relieves feedback suppression of receptor tyrosine kinase expression and activity. Cancer Cell 19, 58–71.

31. Yarden, Y., and Sliwkowski, M.X. (2001). Untangling the ErbB signalling network. Nat. Rev. Mol. Cell Biol. 2, 127–137.

32. Zhang, J., Ubas, A.A., Svensson, V., Thomas, N., Subramanyam, V., Carpenter, C., Winters, A., de Borja, R., Teyssier, N., Thakar, N., et al. (2026). Tahoe-100M: Mapping drug-induced molecular phenotypes at single-cell resolution. Cell 189, 5945–5961.

33. Zheng, S., Aldahdooh, J., Shadbahr, T., Wang, Y., Aldahdooh, D., Bao, J., Wang, W., and Tang, J. (2021). DrugComb update: a more comprehensive drug sensitivity data repository and analysis portal. Nucleic Acids Res. 49, W174–W184.

34. Jaaks, P., Coker, E.A., Vis, D.J., Edwards, O., Carpenter, E.F., Leto, S.M., Dwane, L., Sassi, F., Lightfoot, H., Barthorpe, S., et al. (2022). Effective drug combinations in breast, colon and pancreatic cancer cells. Nature 603, 166–173.

35. Brunet, A., Bonni, A., Zigmond, M.J., Lin, M.Z., Juo, P., Hu, L.S., Anderson, M.J., Arden, K.C., Blenis, J., and Greenberg, M.E. (1999). Akt promotes cell survival by phosphorylating and inhibiting a Forkhead transcription factor. Cell 96, 857–868.

36. Abramson, J., Adler, J., Dunger, J., Evans, R., Green, T., Pritzel, A., Ronneberger, O., Willmore, L., Ballard, A.J., Bambrick, J., et al. (2024). Accurate structure prediction of biomolecular interactions with AlphaFold 3. Nature 630, 493–500.

37. Cancer Genome Atlas Research Network (2013). The Cancer Genome Atlas Pan-Cancer analysis project. Nat. Genet. 45, 1113–1120.

38. Wu, G., Xu, G., Schulman, B.A., Jeffrey, P.D., Harper, J.W., and Pavletich, N.P. (2003). Structure of a β-TrCP1-Skp1-β-catenin complex: destruction motif binding and lysine specificity of the SCF(β-TrCP1) ubiquitin ligase. Mol. Cell 11, 1445–1456.

39. Bottomly, D., Long, N., Schultz, A.R., Kurtz, S.E., Tognon, C.E., Johnson, K., Abel, M., Agarwal, A., Avaylon, S., Benton, E., et al. (2022). Integrative analysis of drug response and clinical outcome in acute myeloid leukemia. Cancer Cell 40, 850–864.

40. Tyner, J.W., Tognon, C.E., Bottomly, D., Wilmot, B., Kurtz, S.E., Savage, S.L., Long, N., Schultz, A.R., Traer, E., Abel, M., et al. (2018). Functional genomic landscape of acute myeloid leukaemia. Nature 562, 526–531.

41. Wolf, D.M., Yau, C., Wulfkuhle, J., Brown-Swigart, L., Gallagher, R.I., Lee, P.R.E., Zhu, Z., Magbanua, M.J., Sayaman, R., O’Grady, N., et al. (2022). Redefining breast cancer subtypes to guide treatment prioritization and maximize response: Predictive biomarkers across 10 cancer therapies. Cancer Cell 40, 609–623.

42. Luca, B.A., Steen, C.B., Matusiak, M., Azizi, A., Varma, S., Zhu, C., Przybyl, J., Espín-Pérez, A., Diehn, M., Alizadeh, A.A., et al. (2021). Atlas of clinically distinct cell states and ecosystems across human solid tumors. Cell 184, 5482–5496.

43. Davis, R.E., Ngo, V.N., Lenz, G., Tolar, P., Young, R.M., Romesser, P.B., Kohlhammer, H., Lamy, L., Zhao, H., Yang, Y., et al. (2010). Chronic active B-cell-receptor signalling in diffuse large B-cell lymphoma. Nature 463, 88–92.

44. Rivello, F., van Buijtenen, E., Matuła, K., van Buggenum, J.A.G.L., Vink, P., van Eenennaam, H., Mulder, K.W., and Huck, W.T.S. (2021). Single-cell intracellular epitope and transcript detection reveals signal transduction dynamics. Cell Rep. Methods 1, 100070.

45. Tran, M., Gindra, R.H., Putze, P., Senbai, K., Palla, G., Kos, T., Falcomatà, C., Wang, C., Guo, R., Boxberg, M., et al. (2026). Pan-cancer virtual spatial transcriptomics from routine histology with Phoenix. bioRxiv, doi:10.64898/2026.04.25.720812.

46. Oquab, M., Darcet, T., Moutakanni, T., Vo, H., Szafraniec, M., Khalidov, V., Fernandez, P., Haziza, D., Massa, F., El-Nouby, A., et al. (2024). DINOv2: Learning robust visual features without supervision. Trans. Mach. Learn. Res., arXiv:2304.07193.

47. Brueffer, C., Vallon-Christersson, J., Grabau, D., Ehinger, A., Häkkinen, J., Hegardt, C., Malina, J., Chen, Y., Bendahl, P.-O., Manjer, J., et al. (2018). Clinical value of RNA sequencing-based classifiers for prediction of the five conventional breast cancer biomarkers: a report from the population-based multicenter Sweden Cancerome Analysis Network—Breast Initiative. JCO Precis. Oncol. 2, PO.17.00135.

48. Mariathasan, S., Turley, S.J., Nickles, D., Castiglioni, A., Yuen, K., Wang, Y., Kadel, E.E., III, Koeppen, H., Astarita, J.L., Cubas, R., et al. (2018). TGFβ attenuates tumour response to PD-L1 blockade by contributing to exclusion of T cells. Nature 554, 544–548.

49. Zhao, Z., Zhang, K.-N., Wang, Q., Li, G., Zeng, F., Zhang, Y., Wu, F., Chai, R., Wang, Z., Zhang, C., et al. (2021). Chinese Glioma Genome Atlas (CGGA): a comprehensive resource with functional genomic data from Chinese glioma patients. Genomics Proteomics Bioinformatics 19, 1–12.

50. Smith-Garvin, J.E., Koretzky, G.A., and Jordan, M.S. (2009). T cell activation. Annu. Rev. Immunol. 27, 591–619.

51. Uhlén, M., Fagerberg, L., Hallström, B.M., Lindskog, C., Oksvold, P., Mardinoglu, A., Sivertsson, Å., Kampf, C., Sjöstedt, E., Asplund, A., et al. (2015). Tissue-based map of the human proteome. Science 347, 1260419.

52. Kuhn, M., Letunic, I., Jensen, L.J., and Bork, P. (2016). The SIDER database of drugs and side effects. Nucleic Acids Res. 44, D1075–D1079.

53. Motzer, R.J., Robbins, P.B., Powles, T., Albiges, L., Haanen, J.B., Larkin, J., Mu, X.J., Ching, K.A., Uejima, J., Hariharan, S., et al. (2020). Avelumab plus axitinib versus sunitinib in advanced renal cell carcinoma: biomarker analysis of the phase 3 JAVELIN Renal 101 trial. Nat. Med. 26, 1733– 1741.

54. McDermott, D.F., Huseni, M.A., Atkins, M.B., Motzer, R.J., Rini, B.I., Escudier, B., Fong, L., Joseph, R.W., Pal, S.K., Reeves, J.A., et al. (2018). Clinical activity and molecular correlates of response to atezolizumab alone or in combination with bevacizumab versus sunitinib in renal cell carcinoma. Nat. Med. 24, 749–757.

55. Braun, D.A., Hou, Y., Bakouny, Z., Ficial, M., Sant’Angelo, M., Forman, J., Ross-Macdonald, P., Berger, A.C., Jegede, O.A., Elagina, L., et al. (2020). Interplay of somatic alterations and immune infiltration modulates response to PD-1 blockade in advanced clear cell renal cell carcinoma. Nat. Med. 26, 909–918.

56. Perren, T.J., Swart, A.M., Pfisterer, J., Ledermann, J.A., Pujade-Lauraine, E., Kristensen, G., Carey, M.S., Beale, P., Cervantes, A., Kurzeder, C., et al. (2011). A phase 3 trial of bevacizumab in ovarian cancer. N. Engl. J. Med. 365, 2484–2496.

57. Düvel, K., Yecies, J.L., Menon, S., Raman, P., Lipovsky, A.I., Souza, A.L., Triantafellow, E., Ma, Q., Gorski, R., Cleaver, S., et al. (2010). Activation of a metabolic gene regulatory network downstream of mTOR complex 1. Mol. Cell 39, 171–183.

58. Gao, H., Korn, J.M., Ferretti, S., Monahan, J.E., Wang, Y., Singh, M., Zhang, C., Schnell, C., Yang, G., Zhang, Y., et al. (2015). High-throughput screening using patient-derived tumor xenografts to predict clinical trial drug response. Nat. Med. 21, 1318–1325.

59. Petricoin, E.F., Wolf, D.M., Yau, C., Wulfkuhle, J.D., van ’t Veer, L., Gallagher, R.I., Esserman, L.J., Hirst, G.L., Brown-Swigart, L., Yee, D., et al. (2025). Immune and growth factor signaling pathways are associated with pathologic complete response to an anti-type I insulin-like growth factor receptor regimen in patients with breast cancer. Clin. Cancer Res. 31, 4361–4371.

60. Ghandi, M., Huang, F.W., Jané-Valbuena, J., Kryukov, G.V., Lo, C.C., McDonald, E.R., III, Barretina, J., Gelfand, E.T., Bielski, C.M., Li, H., et al. (2019). Next-generation characterization of the Cancer Cell Line Encyclopedia. Nature 569, 503–508.

61. Li, J., Zhao, W., Akbani, R., Liu, W., Ju, Z., Ling, S., Vellano, C.P., Roebuck, P., Yu, Q., Eterovic, A.K., et al. (2017). Characterization of human cancer cell lines by reverse-phase protein arrays. Cancer Cell 31, 225–239.

62. Dempster, J.M., Boyle, I., Vazquez, F., Root, D.E., Boehm, J.S., Hahn, W.C., Tsherniak, A., and McFarland, J.M. (2021). Chronos: a cell population dynamics model of CRISPR experiments that improves inference of gene fitness effects. Genome Biol. 22, 343.

63. Nordmann, T.M., Anderton, H., Hasegawa, A., Schweizer, L., Zhang, P., Stadler, P.-C., Sinha, A., Metousis, A., Rosenberger, F.A., Zwiebel, M., et al. (2024). Spatial proteomics identifies JAKi as treatment for a lethal skin disease. Nature 635, 1001–1009.

64. Soltis, A.R., Bateman, N.W., Liu, J., Nguyen, T., Franks, T.J., Zhang, X., Dalgard, C.L., Viollet, C., Somiari, S., Yan, C., et al. (2022). Proteogenomic analysis of lung adenocarcinoma reveals tumor heterogeneity, survival determinants, and therapeutically relevant pathways. Cell Rep. Med. 3, 100819.

65. Hijazi, M., Smith, R., Rajeeve, V., Bessant, C., and Cutillas, P.R. (2020). Reconstructing kinase network topologies from phosphoproteomics data reveals cancer-associated rewiring. Nat. Biotechnol. 38, 493–502.

66. Müller-Dott, S., Jaehnig, E.J., Munchic, K.P., Jiang, W., Yaron-Barir, T.M., Savage, S.R., Garrido-Rodriguez, M., Johnson, J.L., Lussier, C., Krug, K., et al. (2025). Comprehensive evaluation of phosphoproteomic-based kinase activity inference. Nat. Commun. 16, 4771.

67. Adduri, A.K., Gautam, D., Bevilacqua, B., Naghipourfar, M., Imran, A., Shah, R., Teyssier, N., Verma, R., Carpenter, C., Eraslan, B., et al. (2026). Predicting cellular responses to perturbation across diverse contexts with State. Cell 189, 5914–5931.

68. Gandhi, S., Javadi, F., Svensson, V., Khan, U., Jones, M.G., Yu, J., Merico, D., Goodarzi, H., and Alidoust, N. (2025). Tahoe-x1: Scaling perturbation-trained single-cell foundation models to 3 billion parameters. bioRxiv, doi:10.1101/2025.10.23.683759.

69. Jiang, W., Jaehnig, E.J., Liao, Y., Shi, Z., Yaron-Barir, T.M., Johnson, J.L., Cantley, L.C., and Zhang, B. (2025). Deciphering the dark cancer phosphoproteome using machine-learned co-regulation of phosphosites. Nat. Commun. 16, 2766.

70. Bunne, C., Roohani, Y., Rosen, Y., Gupta, A., Zhang, X., Roed, M., Alexandrov, T., AlQuraishi, M., Brennan, P., Burkhardt, D.B., et al. (2024). How to build the virtual cell with artificial intelligence: Priorities and opportunities. Cell 187, 7045–7063.

71. Frejno, M., Meng, C., Ruprecht, B., Oellerich, T., Scheich, S., Kleigrewe, K., Drecoll, E., Samaras, P., Hogrebe, A., Helm, D., et al. (2020). Proteome activity landscapes of tumor cell lines determine drug responses. Nat. Commun. 11, 3639.

72. Nusinow, D.P., Szpyt, J., Ghandi, M., Rose, C.M., McDonald, E.R., III, Kalocsay, M., Jané-Valbuena, J., Gelfand, E., Schweppe, D.K., Jedrychowski, M., et al. (2020). Quantitative proteomics of the Cancer Cell Line Encyclopedia. Cell 180, 387–402.

73. UniProt Consortium (2025). UniProt: the Universal Protein Knowledgebase in 2025. Nucleic Acids Res. 53, D609–D617.

74. Türei, D., Valdeolivas, A., Gul, L., Palacio-Escat, N., Klein, M., Ivanova, O., Ölbei, M., Gábor, A., Theis, F., Módos, D., et al. (2021). Integrated intra- and intercellular signaling knowledge for multicellular omics analysis. Mol. Syst. Biol. 17, e9923.

75. Müller-Dott, S., Tsirvouli, E., Vazquez, M., Ramirez Flores, R.O., Badia-i-Mompel, P., Fallegger, R., Türei, D., Lægreid, A., and Saez-Rodriguez, J. (2023). Expanding the coverage of regulons from high-confidence prior knowledge for accurate estimation of transcription factor activities. Nucleic Acids Res. 51, 10934–10949.

76. Amit, I., Citri, A., Shay, T., Lu, Y., Katz, M., Zhang, F., Tarcic, G., Siwak, D., Lahad, J., Jacob-Hirsch, J., et al. (2007). A module of negative feedback regulators defines growth factor signaling. Nat. Genet. 39, 503–512.

77. Lin, Z., Akin, H., Rao, R., Hie, B., Zhu, Z., Lu, W., Smetanin, N., Verkuil, R., Kabeli, O., Shmueli, Y., et al. (2023). Evolutionary-scale prediction of atomic-level protein structure with a language model. Science 379, 1123–1130.

78. Jumper, J., Evans, R., Pritzel, A., Green, T., Figurnov, M., Ronneberger, O., Tunyasuvunakool, K., Bates, R., Žídek, A., Potapenko, A., et al. (2021). Highly accurate protein structure prediction with AlphaFold. Nature 596, 583–589.

79. Varadi, M., Anyango, S., Deshpande, M., Nair, S., Natassia, C., Yordanova, G., Yuan, D., Stroe, O., Wood, G., Laydon, A., et al. (2022). AlphaFold Protein Structure Database: massively expanding the structural coverage of protein-sequence space with high-accuracy models. Nucleic Acids Res. 50, D439–D444.

80. Perez, E., Strub, F., de Vries, H., Dumoulin, V., and Courville, A. (2018). FiLM: Visual reasoning with a general conditioning layer. Proc. AAAI Conf. Artif. Intell. 32, 3942–3951.

81. Jordan, K., Jin, Y., Boza, V., You, J., Cesista, F., Newhouse, L., and Bernstein, J. (2024). Muon: An optimizer for hidden layers in neural networks. https://kellerjordan.github.io/posts/muon/.

82. Bardes, A., Ponce, J., and LeCun, Y. (2022). VICReg: Variance-Invariance-Covariance Regularization for self-supervised learning. Int. Conf. Learn. Represent.

83. Mazumder, R., Hastie, T., and Tibshirani, R. (2010). Spectral regularization algorithms for learning large incomplete matrices. J. Mach. Learn. Res. 11, 2287–2322.

84. Zhang, H., Liu, T., Zhang, Z., Payne, S.H., Zhang, B., McDermott, J.E., Zhou, J.-Y., Petyuk, V.A., Chen, L., Ray, D., et al. (2016). Integrated proteogenomic characterization of human high-grade serous ovarian cancer. Cell 166, 755–765.

85. Mertins, P., Tang, L.C., Krug, K., Clark, D.J., Gritsenko, M.A., Chen, L., Clauser, K.R., Clauss, T.R., Shah, P., Gillette, M.A., et al. (2018). Reproducible workflow for multiplexed deep-scale proteome and phosphoproteome analysis of tumor tissues by liquid chromatography–mass spectrometry. Nat. Protoc. 13, 1632–1661.

86. Camacho, C., Coulouris, G., Avagyan, V., Ma, N., Papadopoulos, J., Bealer, K., and Madden, T.L. (2009). BLAST+: architecture and applications. BMC Bioinformatics 10, 421.

87. Hu, H., and Quon, G. (2024). scPair: Boosting single cell multimodal analysis by leveraging implicit feature selection and single cell atlases. Nat. Commun. 15, 9932.

88. Cao, Y., Zhao, X., Tang, S., Jiang, Q., Li, S., Li, S., and Chen, S. (2024). scButterfly: a versatile single-cell cross-modality translation method via dual-aligned variational autoencoders. Nat. Commun. 15, 2973.

89. Liu, L., Li, W., Wang, F., Li, Y., Huang, L.-K., Wong, K.-C., Yang, F., and Yao, J. (2025). A pre-trained large generative model for translating single-cell transcriptomes to proteomes. Nat. Biomed. Eng. 10, 1672–1691.

90. Tsai, H.-M., Hsiao, T.-H., Chiu, Y.-C., Huang, Y., Chuang, E.Y., and Chen, Y. (2026). Predicting and interpreting protein and phosphoprotein abundance from pan-cancer and single-cell transcriptomes. iScience 29, 114815.

91. Hanhart, D., Gossi, F., Rapsomaniki, M.A., Kruithof-de Julio, M., and Chouvardas, P. (2024). ScLinear predicts protein abundance at single-cell resolution. Commun. Biol. 7, 267.

92. Wang, H., Tang, J., Qiao, Y., Mu, Q., Guo, Y., and Wang, J. (2026). T2Pdecoder enables protein-centric analyses from transcriptomic data. Nat. Commun. 17, 7458.

93. Badia-i-Mompel, P., Vélez Santiago, J., Braunger, J., Geiss, C., Dimitrov, D., Müller-Dott, S., Taus, P., Dugourd, A., Holland, C.H., Ramirez Flores, R.O., et al. (2022). decoupleR: ensemble of computational methods to infer biological activities from omics data. Bioinform. Adv. 2, vbac016.

94. Liberzon, A., Birger, C., Thorvaldsdóttir, H., Ghandi, M., Mesirov, J.P., and Tamayo, P. (2015). The Molecular Signatures Database (MSigDB) hallmark gene set collection. Cell Syst. 1, 417–425.

95. Tipping, M.E., and Bishop, C.M. (1999). Probabilistic principal component analysis. J. R. Stat. Soc. B 61, 611–622.

96. Lo Surdo, P., Iannuccelli, M., Contino, S., Castagnoli, L., Licata, L., Cesareni, G., and Perfetto, L. (2023). SIGNOR 3.0, the SIGnaling network open resource 3.0: 2022 update. Nucleic Acids Res. 51, D631–D637.

97. Hornbeck, P.V., Zhang, B., Murray, B., Kornhauser, J.M., Latham, V., and Skrzypek, E. (2015). PhosphoSitePlus, 2014: mutations, PTMs and recalibrations. Nucleic Acids Res. 43, D512–D520.

98. Beekhof, R., van Alphen, C., Henneman, A.A., Knol, J.C., Pham, T.V., Rolfs, F., Labots, M., Henneberry, E., Le Large, T.Y., de Haas, R.R., et al. (2019). INKA, an integrative data analysis pipeline for phosphoproteomic inference of active kinases. Mol. Syst. Biol. 15, e8250.

99. CZI Cell Science Program, Abdulla, S., Aevermann, B., Assis, P., Badajoz, S., Bell, S.M., Bezzi, E., Cakir, B., Chaffer, J., Chambers, S., et al. (2025). CZ CELLxGENE Discover: a single-cell data platform for scalable exploration, analysis and modeling of aggregated data. Nucleic Acids Res. 53, D886–D900.

100. Sikkema, L., Ramírez-Suástegui, C., Strobl, D.C., Gillett, T.E., Zappia, L., Madissoon, E., Markov, N.S., Zaragosi, L.-E., Ji, Y., Ansari, M., et al. (2023). An integrated cell atlas of the lung in health and disease. Nat. Med. 29, 1563–1577.

101. Collaborative Cross Consortium (2012). The genome architecture of the Collaborative Cross mouse genetic reference population. Genetics 190, 389–401.

102. GTEx Consortium (2020). The GTEx Consortium atlas of genetic regulatory effects across human tissues. Science 369, 1318–1330.

103. Corsello, S.M., Nagari, R.T., Spangler, R.D., Rossen, J., Kocak, M., Bryan, J.G., Humeidi, R., Peck, D., Wu, X., Tang, A.A., et al. (2020). Discovering the anticancer potential of non-oncology drugs by systematic viability profiling. Nat. Cancer 1, 235–248.

104. Iorio, F., Knijnenburg, T.A., Vis, D.J., Bignell, G.R., Menden, M.P., Schubert, M., Aben, N., Gonçalves, E., Barthorpe, S., Lightfoot, H., et al. (2016). A landscape of pharmacogenomic interactions in cancer. Cell 166, 740–754.

105. Yamauchi, M., Ono, A., Amioka, K., Fujii, Y., Nakahara, H., Teraoka, Y., Uchikawa, S., Fujino, H., Nakahara, T., Murakami, E., et al. (2023). Lenvatinib activates anti-tumor immunity by suppressing immunoinhibitory infiltrates in the tumor microenvironment of advanced hepatocellular carcinoma. Commun. Med. 3, 152.

106. Theodoris, C.V., Xiao, L., Chopra, A., Chaffin, M.D., Al Sayed, Z.R., Hill, M.C., Mantineo, H., Brydon, E.M., Zeng, Z., Liu, X.S., et al. (2023). Transfer learning enables predictions in network biology. Nature 618, 616–624.

107. Lopez, R., Regier, J., Cole, M.B., Jordan, M.I., and Yosef, N. (2018). Deep generative modeling for single-cell transcriptomics. Nat. Methods 15, 1053–1058.

108. Cui, H., Wang, C., Maan, H., Pang, K., Luo, F., Duan, N., and Wang, B. (2024). scGPT: toward building a foundation model for single-cell multi-omics using generative AI. Nat. Methods 21, 1470–1480.

109. Paszke, A., Gross, S., Massa, F., Lerer, A., Bradbury, J., Chanan, G., Killeen, T., Lin, Z., Gimelshein, N., Antiga, L., et al. (2019). PyTorch: An imperative style, high-performance deep learning library. Adv. Neural Inf. Process. Syst. 32, 8024–8035.

110. Burger, T., Ge, X., and Li, J.J. (2026). A unified and practical taxonomy for false discovery rate control in omics research. Nat. Biotechnol., doi:10.1038/s41587-026-03379-8.

111. Li, J., Lu, Y., Akbani, R., Ju, Z., Roebuck, P.L., Liu, W., Yang, J.-Y., Broom, B.M., Verhaak, R.G.W., Kane, D.W., et al. (2013). TCPA: a resource for cancer functional proteomics data. Nat. Methods 10, 1046–1047.

112. Subramanian, A., Narayan, R., Corsello, S.M., Peck, D.D., Natoli, T.E., Lu, X., Gould, J., Davis, J.F., Tubelli, A.A., Asiedu, J.K., et al. (2017). A next generation Connectivity Map: L1000 platform and the first 1,000,000 profiles. Cell 171, 1437–1452.

113. Han, Y., Wang, Y., Dong, X., Sun, D., Liu, Z., Yue, J., Wang, H., Li, T., and Wang, C. (2023). TISCH2: expanded datasets and new tools for single-cell transcriptome analyses of the tumor microenvironment. Nucleic Acids Res. 51, D1425–D1431.

114. Tabula Muris Consortium (2020). A single-cell transcriptomic atlas characterizes ageing tissues in the mouse. Nature 583, 590–595.

115. Harris, C.R., Millman, K.J., van der Walt, S.J., Gommers, R., Virtanen, P., Cournapeau, D., Wieser, E., Taylor, J., Berg, S., Smith, N.J., et al. (2020). Array programming with NumPy. Nature 585, 357–362.

116. Virtanen, P., Gommers, R., Oliphant, T.E., Haberland, M., Reddy, T., Cournapeau, D., Burovski, E., Peterson, P., Weckesser, W., Bright, J., et al. (2020). SciPy 1.0: fundamental algorithms for scientific computing in Python. Nat. Methods 17, 261–272.

117. Pedregosa, F., Varoquaux, G., Gramfort, A., Michel, V., Thirion, B., Grisel, O., Blondel, M., Prettenhofer, P., Weiss, R., Dubourg, V., et al. (2011). Scikit-learn: Machine learning in Python. J. Mach. Learn. Res. 12, 2825–2830.

118. Davidson-Pilon, C. (2019). lifelines: survival analysis in Python. J. Open Source Softw. 4, 1317.

119. Seabold, S., and Perktold, J. (2010). Statsmodels: Econometric and statistical modeling with Python. Proc. 9th Python Sci. Conf., 92–96.

120. van Dijk, D., Sharma, R., Nainys, J., Yim, K., Kathail, P., Carr, A.J., Burdziak, C., Moon, K.R., Chaffer, C.L., Pattabiraman, D., et al. (2018). Recovering gene interactions from single-cell data using data diffusion. Cell 174, 716–729.

