## Supplementary Information for "Resolving the phosphoproteome across scales directly from transcriptomes"

### Supplementary Figures S1–S22

Unless otherwise noted, center lines in boxplots indicate medians, box bounds represent the 25th and 75th percentiles (IQR), whiskers extend to the most extreme observations within 1.5 × IQR, error bars denote 95% non-parametric bootstrap CIs (2,000 resamples), and two-group statistical tests are two-sided.

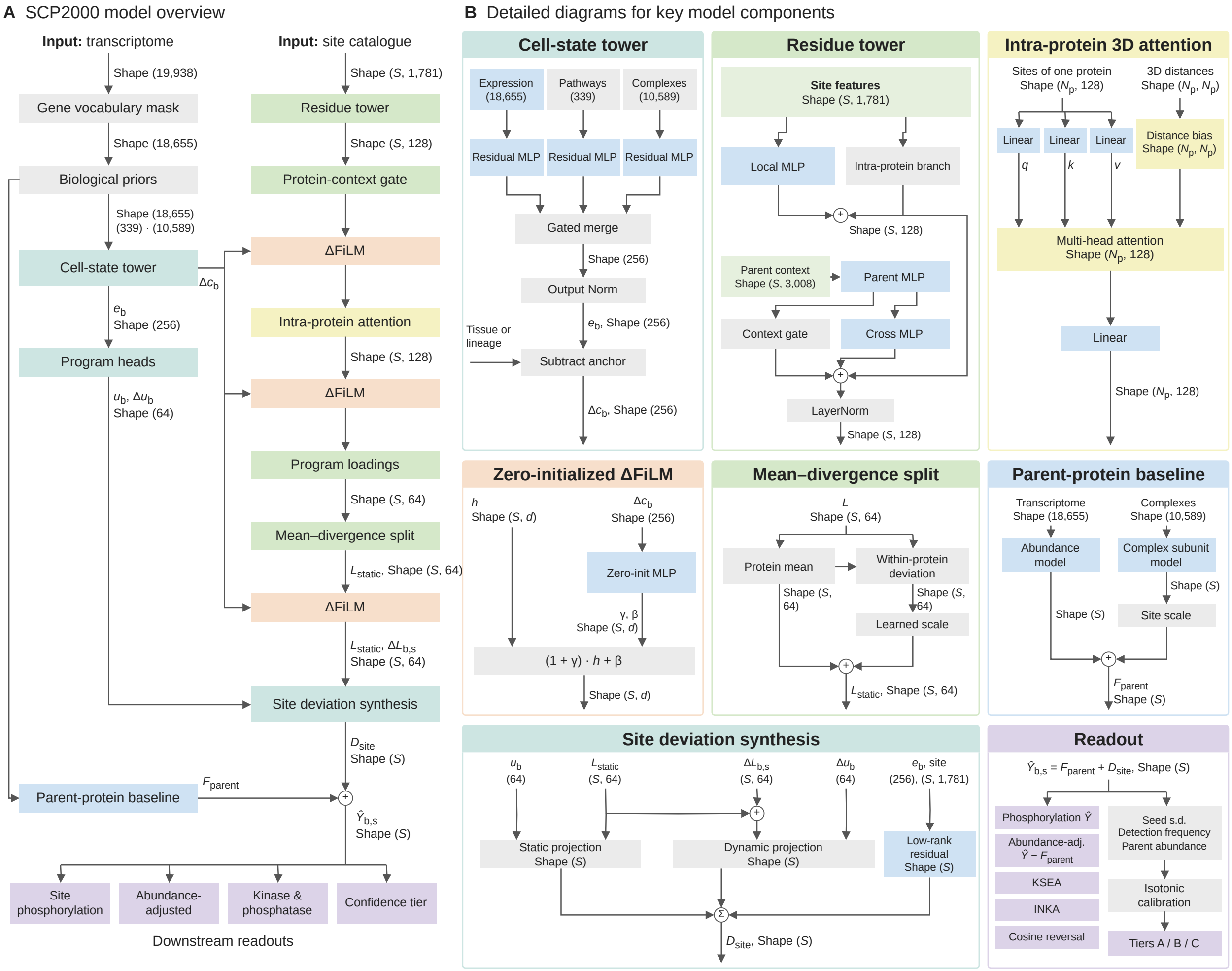



**Figure S1. SCP2000 architecture**

**(A)** Overview of the dual-encoder SCP2000 architecture linking the cell-state encoder (cell-state tower) and the residue encoder (residue tower) to predict site-specific phosphorylation across 133,113 human phosphosites from gene expression, protein sequence, 3D structure, and biological priors.

**(B)** Detailed components of the cell-state encoder, intra-protein 3D self-attention, zero-initialized feature-wise linear modulation (FiLM), complex-subunit parent-protein baseline ($F$, labeled $F_{parent}$ in the panel), abundance-adjusted site phosphorylation readout ($D = \hat{Y} - F$), downstream activity and perturbation-reversal scores (KSEA, INKA, receptor means, and cosine reversal), and three-tier confidence calibration (tiers A–C).

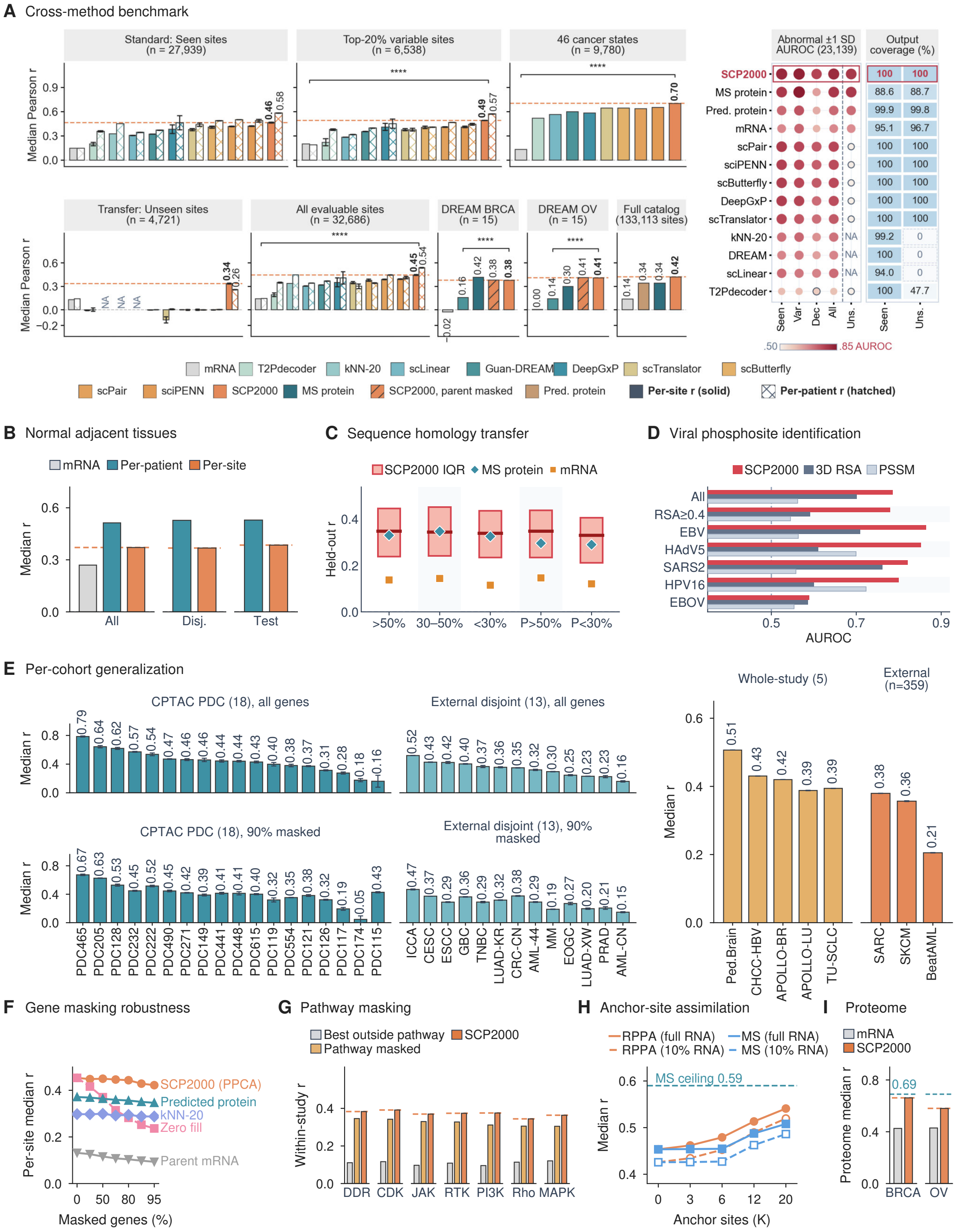


**Figure S2. Generalization of phosphorylation prediction across cohorts and species**

**(A)** Site-wise (solid bars) and per-patient (hatched bars) Pearson correlations without missing-as-zero imputation across 11 methods (including predicted parent protein and full-catalog evaluation across n = 133,113 sites), alongside within-cohort ±1 SD abnormal-phosphorylation AUROCs and output coverage across seen, top-20% variable (Var), abundance-decoupled (Dec.), all evaluable (n = 23,139), and withheld (Uns.) sites. Error bars show SD across three training seeds; ****$P < 10^{-4}$ (two-sided paired Wilcoxon test).

**(B)** Per-patient and per-site Pearson correlations with paired mass spectrometry across 204 tumor-adjacent normal kidney, lung, and pancreatic tissues (all specimens, donor-disjoint subset [n = 59], and held-out test subset) compared with parent mRNA.

**(C)** Prediction across 4,747 withheld core sites (4,721 withheld on training-represented proteins plus 26 on held-out proteins) stratified by parent-protein BLAST sequence identity (>50%, 30%–50%, and <30%, including sequences without a BLAST hit) and across 296 proteins without observed sites in the core training panel (P; 340 evaluable sites, including 157 sites with <30% sequence identity or no detectable BLAST hit), comparing SCP2000 with parent mRNA.

**(D)** Identification of 72 MS-verified phosphosites among 280 candidate serine, threonine, and tyrosine residues across seven host-expressed viral proteins (all candidates, surface-exposed RSA ≥ 0.40 subset [n = 173], and individual viruses), comparing SCP2000 against 3D relative solvent accessibility (RSA) alone and 404-kinase static PSSMs.

**(E)** Per-cohort median site-wise correlations across the 18 CPTAC PDC and 13 external donor-disjoint cohorts using all genes or after 90% random transcript masking with PPCA imputation (left and center), alongside five whole-study unseen cohorts and three external primary tumor cohorts excluded in full from training and atlas construction (n = 359; right; Source Data Figure S2).

**(F)** Random transcript masking (0%–95%) with PPCA imputation versus zero-fill imputation, predicted parent protein, 20-nearest-neighbor regression, and parent mRNA.

**(G)** Within-study site correlations after masking 100% of genes in each canonical signaling pathway, compared with the best gene predictor outside the pathway.

**(H)** Kalman assimilation of 3–20 measured MS anchor sites into full (solid) or 90% masked (dashed) RNA profiles to predict sites on non-overlapping proteins, evaluated on MS and RPPA targets relative to dual-center duplicate-tumor phosphoproteome MS reproducibility[1,2] (r = 0.59).

**(I)** Global proteome prediction in the DREAM breast and ovarian cancer cohorts relative to interlaboratory global proteome MS reproducibility[3,4] (r = 0.69).

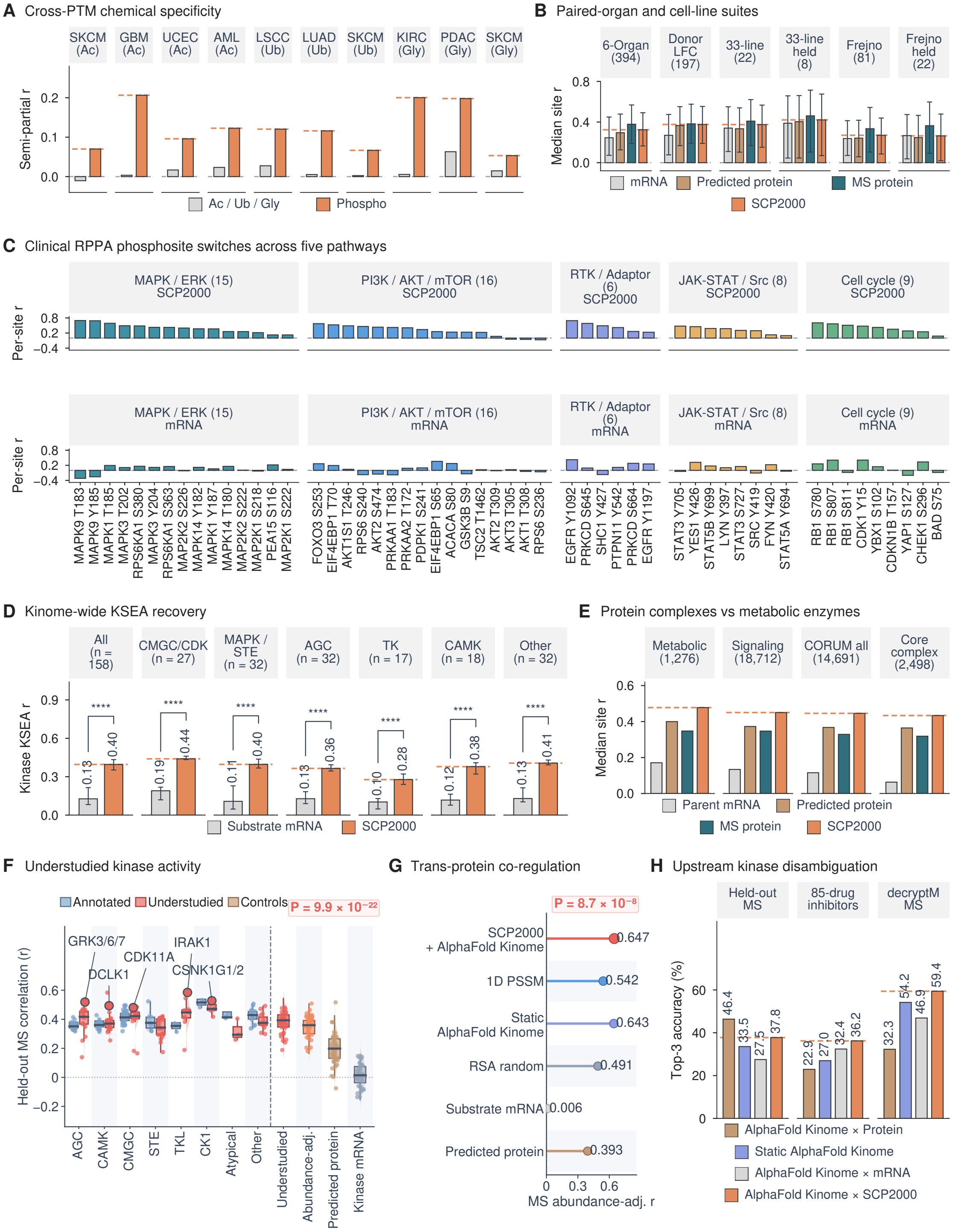


**Figure S3. Site-specific phosphorylation and kinase activity inference**

**(A)** Abundance-adjusted correlations across phosphorylation and non-phosphorylation post-translational modifications (acetylation [Ac], ubiquitylation [Ub], and N-glycosylation [Gly]) in 10 multi-PTM cohorts.

**(B)** Predictions across paired tumor–normal donor $\log_2$ fold changes (n = 197) and independent cell-line proteogenomic cohorts.

**(C)** Comparison of SCP2000 and parent mRNA across canonical signaling phosphosite switches measured by RPPA.

**(D)** Substrate-enrichment (KSEA) correlations with MS-derived kinase activity across evaluable human kinases (n = 158) grouped by catalytic family ($****P < 10^{-4}$, two-sided paired Wilcoxon test).

**(E)** Pan-cancer site-wise correlations across CORUM core protein complexes and metabolic enzymes comparing parent mRNA, predicted parent protein, measured MS protein, and SCP2000.

**(F)** Understudied kinase activity inferred from AlphaFold Kinome–predicted substrates after excluding annotated substrates and autophosphorylation, compared with kinase mRNA and control baselines.

**(G)** Trans-protein co-regulation of site pairs assessed by mass spectrometry across static AlphaFold Kinome scores, SCP2000, combined scores, and substrate mRNA.

**(H)** Top-3 upstream kinase disambiguation among 12 candidates per site using static AlphaFold Kinome alone or combined with cellular activity estimates, evaluated against held-out tumor MS, 85 acute kinase-inhibitor contrasts, and decryptM MS perturbations.

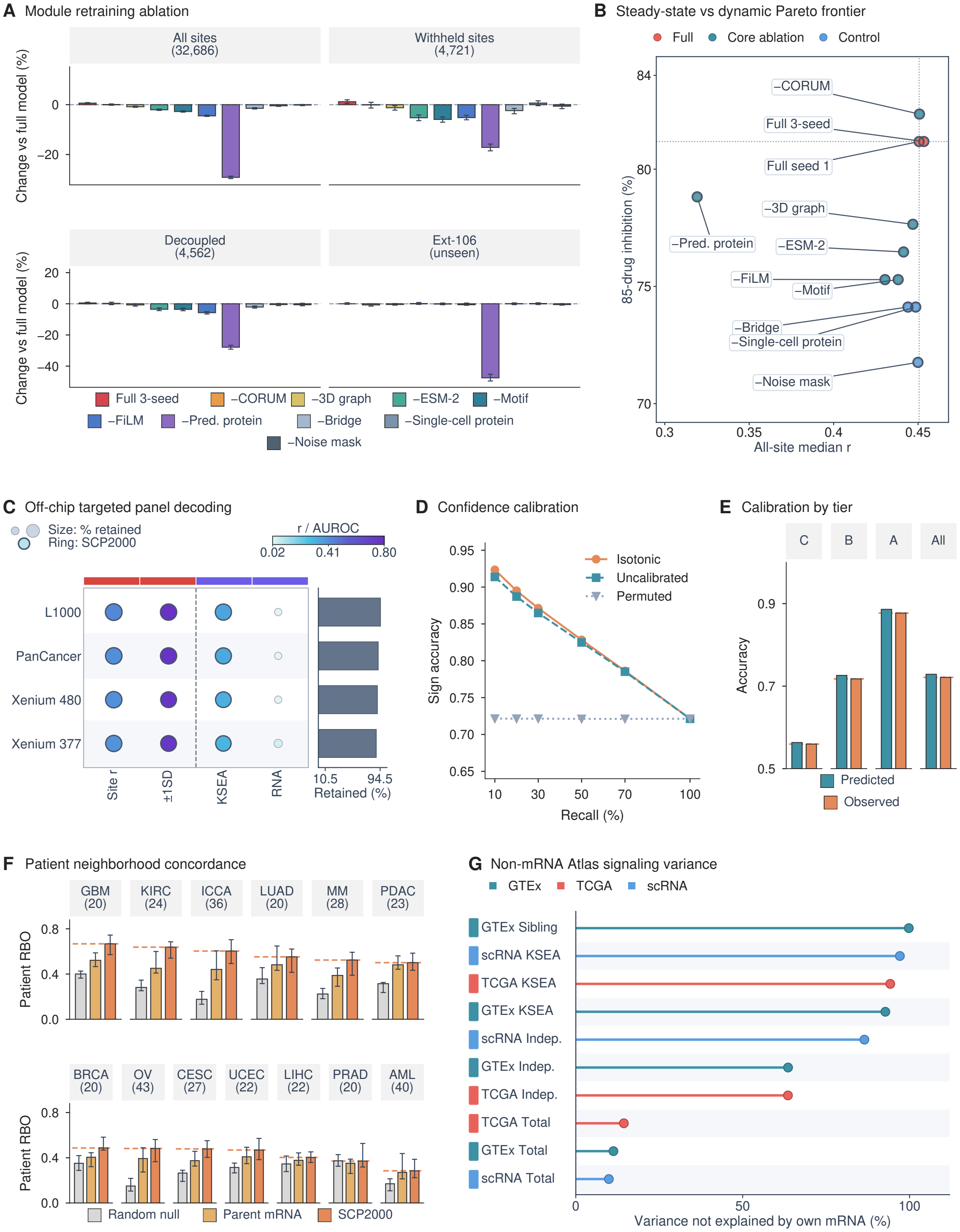


**Figure S4. Component ablations and confidence calibration of SCP2000**

**(A)** Change in median site-wise correlation relative to the full model trained with the same seed across nine de novo retrained variants and the three-model ensemble, evaluated on all core sites, withheld sites (n = 4,721), abundance-decoupled sites (n = 4,562), and the independent APOLLO lung tumor test cohort ($n = 106$). The axis break marks large drops when predicted parent protein is removed; calibration comparisons are in Source Data Figure 1.

**(B)** Steady-state site correlation versus acute drug-target inhibition recovery across retrained model variants.

**(C)** Off-panel prediction accuracy (site r, ±1 SD AUROC, KSEA r, and percentage of full-transcriptome correlation retained) for sites whose parent transcripts are absent from the L1000, NanoString PanCancer, 10x Xenium 480, and 10x Xenium 377 panels.

**(D)** Directional accuracy as predictions are included in descending order of calibrated confidence.

**(E)** Predicted confidence and observed directional agreement across confidence tiers A, B, and C and overall.

**(F)** Rank-biased overlap of patient neighborhoods across cancer cohorts.

**(G)** Fraction of inferred signaling variance unexplained by parent mRNA across GTEx, TCGA, and single-cell atlases for abundance-adjusted site signals, KSEA scores, sibling-site pairs, and total site signals.

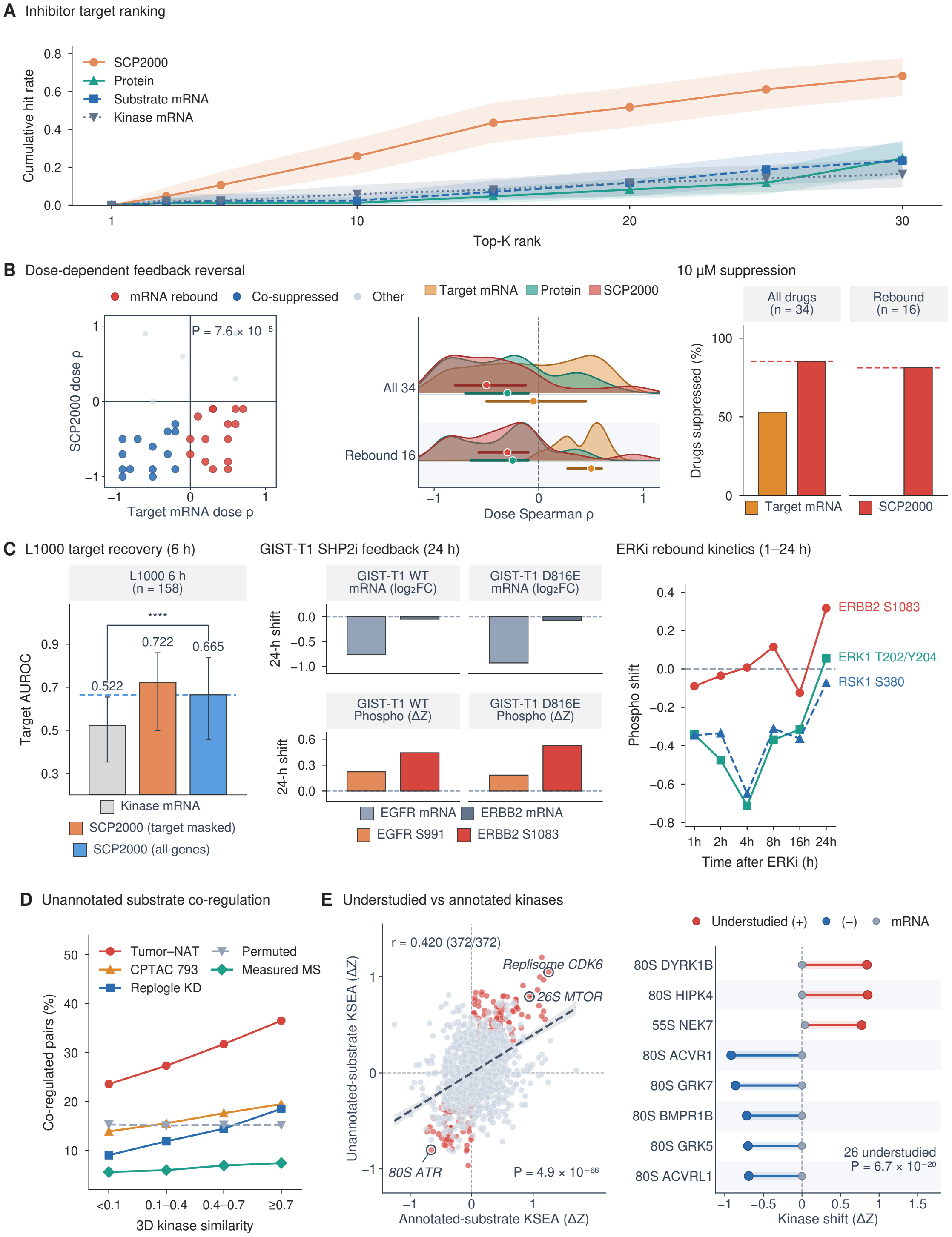


**Figure S5. Target identification and substrate co-regulation under kinase inhibition**

**(A)** Cumulative recovery of inhibited target kinases by rank cutoff across 85 acute kinase-inhibitor contrasts from 36 studies.

**(B)** Dose–response Spearman correlations (positive values indicate increases with drug concentration) of target mRNA versus inferred catalytic activity across 34 sci-Plex3 kinase inhibitors and the 16 drugs showing compensatory target mRNA rebound, alongside the fraction of drugs showing dose-dependent suppression.

**(C)** Acute target recovery in L1000 6-h perturbations with target transcripts masked ($n = 158$; left), 24-h SHP2-inhibition upstream feedback in GIST-T1 cells (center), and 1–24 h time course after ERK inhibition with SCH772984 in MIA PaCa-2 cells (right).

**(D)** Co-regulation of unannotated phosphosites stratified by similarity of predicted AlphaFold Kinome profiles across held-out tumors ($n = 793$), tumor–normal pairs, and measured MS.

**(E)** Concordance of kinase activities inferred from unannotated versus annotated substrates following protein-complex perturbations (left) and enrichment of understudied kinase responses (right).

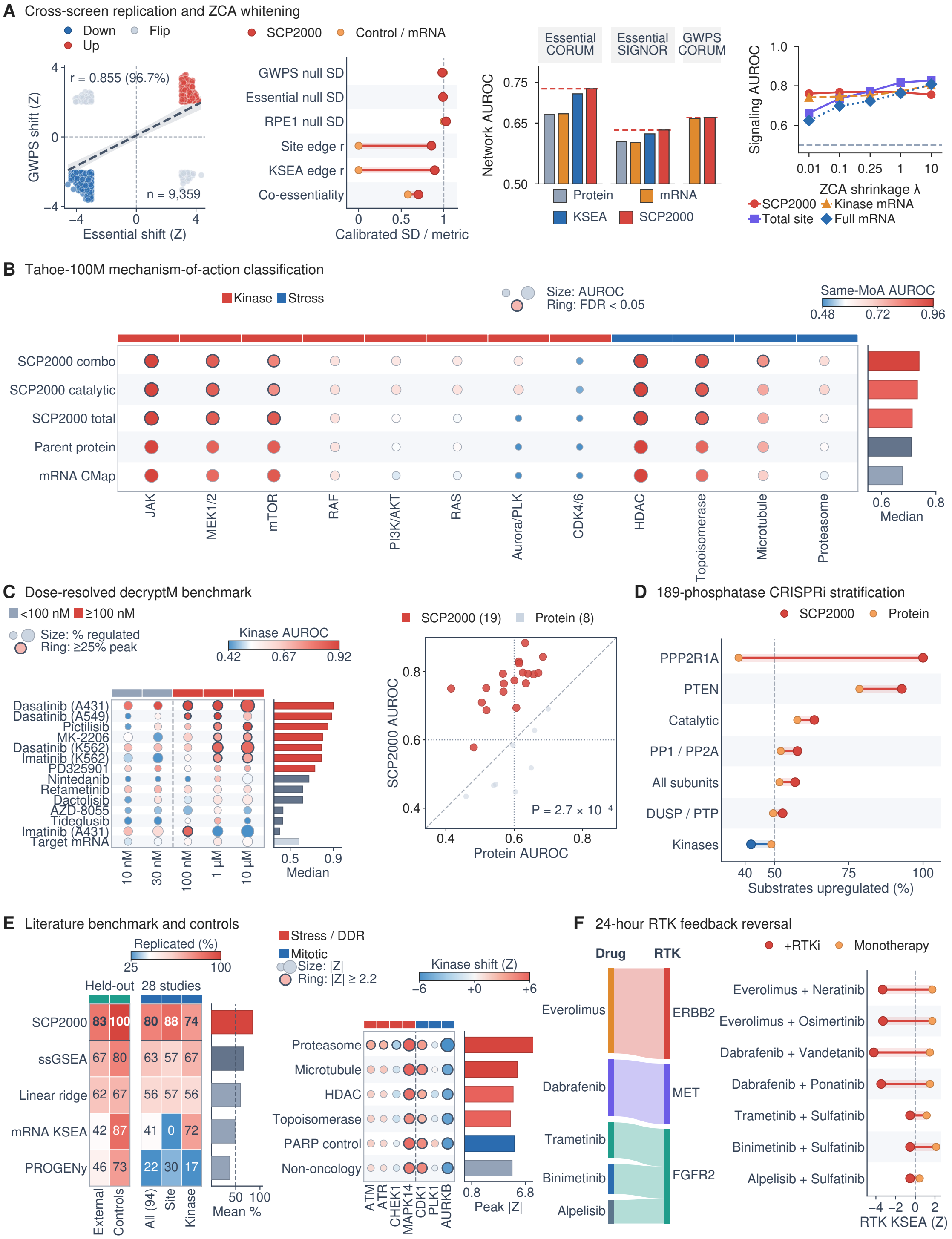


**Figure S6. Validation of inferred signaling responses across genetic and chemical perturbations**

**(A)** Cross-screen replication in Replogle genome-wide Perturb-seq (GWPS), null SD calibration, CORUM complex and DepMap coessentiality recovery, and ZCA whitening benchmarks.

**(B)** Mechanism-of-action classification across drug classes in Tahoe-100M comparing total, abundance-adjusted, and combined SCP2000 profiles against mRNA baselines; bubble color and size encode AUROC and black outlines indicate FDR $< 0.05$.

**(C)** Dose-dependent target AUROCs across 13 decryptM drug–cell line series (0.1–10 μM; left) and paired condition comparisons against predicted parent protein ($n = 27$; right).

**(D)** Substrate phosphorylation shifts after CRISPRi depletion of 189 phosphatase subunits grouped by family versus 20 essential kinases.

**(E)** Directional agreement across 94 reported findings from 28 published phosphoproteomic studies (24 independent external and 70 shared-context findings) and 15 published no-change negative controls, grouped by signaling axis.

**(F)** Bypass receptor tyrosine kinase rebound after 24-h monotherapy and suppression upon addition of a second inhibitor.

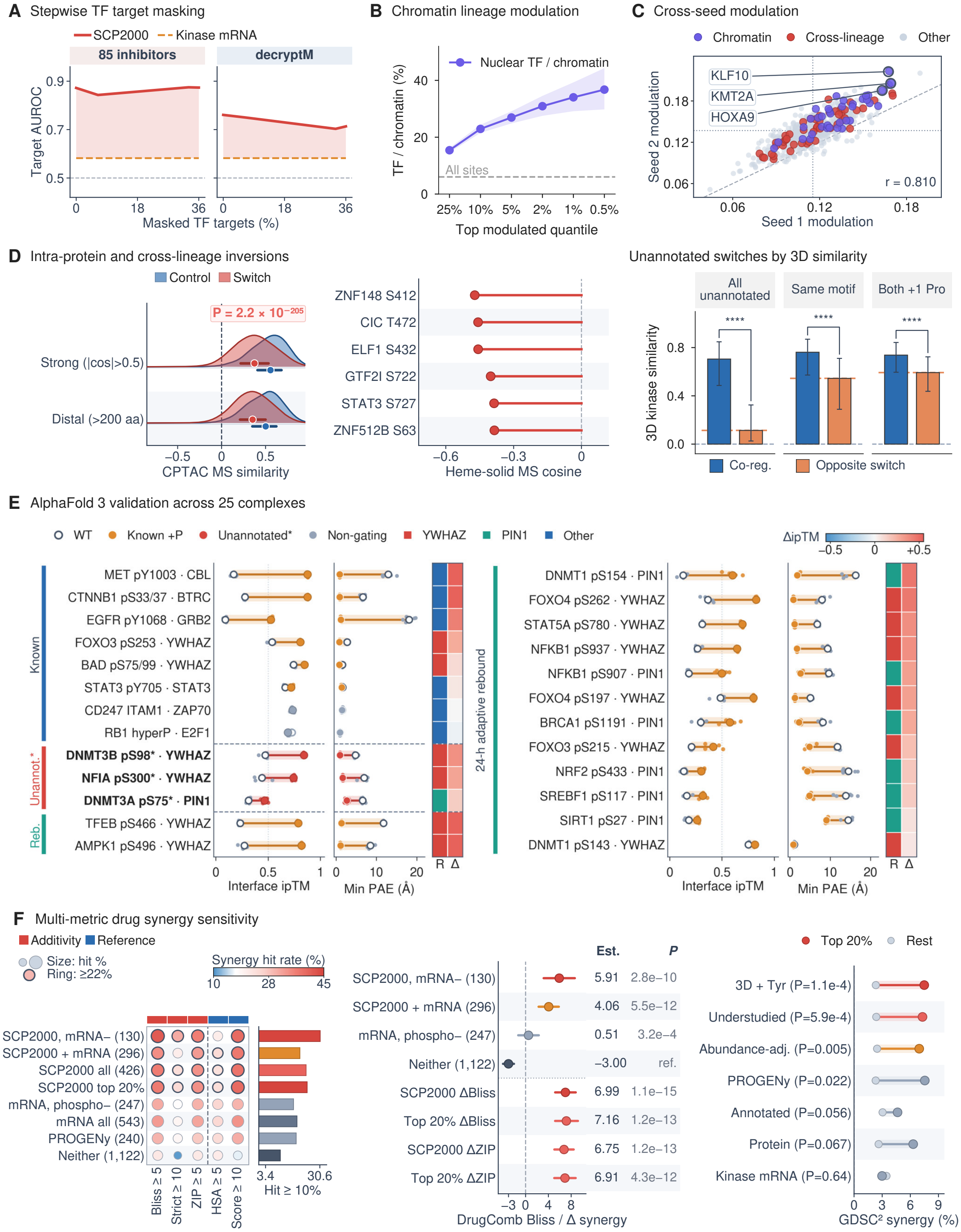


**Figure S7. Lineage-dependent phosphosite regulation and drug-combination synergy**

**(A)** Progressive masking of CollecTRI transcription factor and PROGENy pathway target genes (0%–100% of the 7,181 prior genes, corresponding to 0%–36.0% of the initial vocabulary) across 85 acute kinase-inhibitor contrasts.

**(B)** Enrichment of transcription factors and chromatin regulators across quantiles of lineage-modulation strength.

**(C)** Cross-seed reproducibility of site-specific modulation across chromatin and signaling regulators.

**(D)** Opposing intra-protein site pairs in held-out tumors (left), individual phosphosites inverting direction between hematopoietic and solid lineages (center), and unannotated intra-protein switches stratified by predicted kinase-profile similarity (right).

**(E)** AlphaFold 3 interface confidence (ipTM, ΔipTM, and minimum interchain PAE in Å) for unmodified versus phosphorylated states across eight positive-control complexes and 17 candidate 24-h adaptive switches bound to 14-3-3ζ (YWHAZ), PIN1, or other readers.

**(F)** Drug-combination synergy sensitivity across scoring metrics (Bliss, ZIP, and S-score) in DrugComb v1.4 (left and center) and Sanger $GDSC^2$ (right).

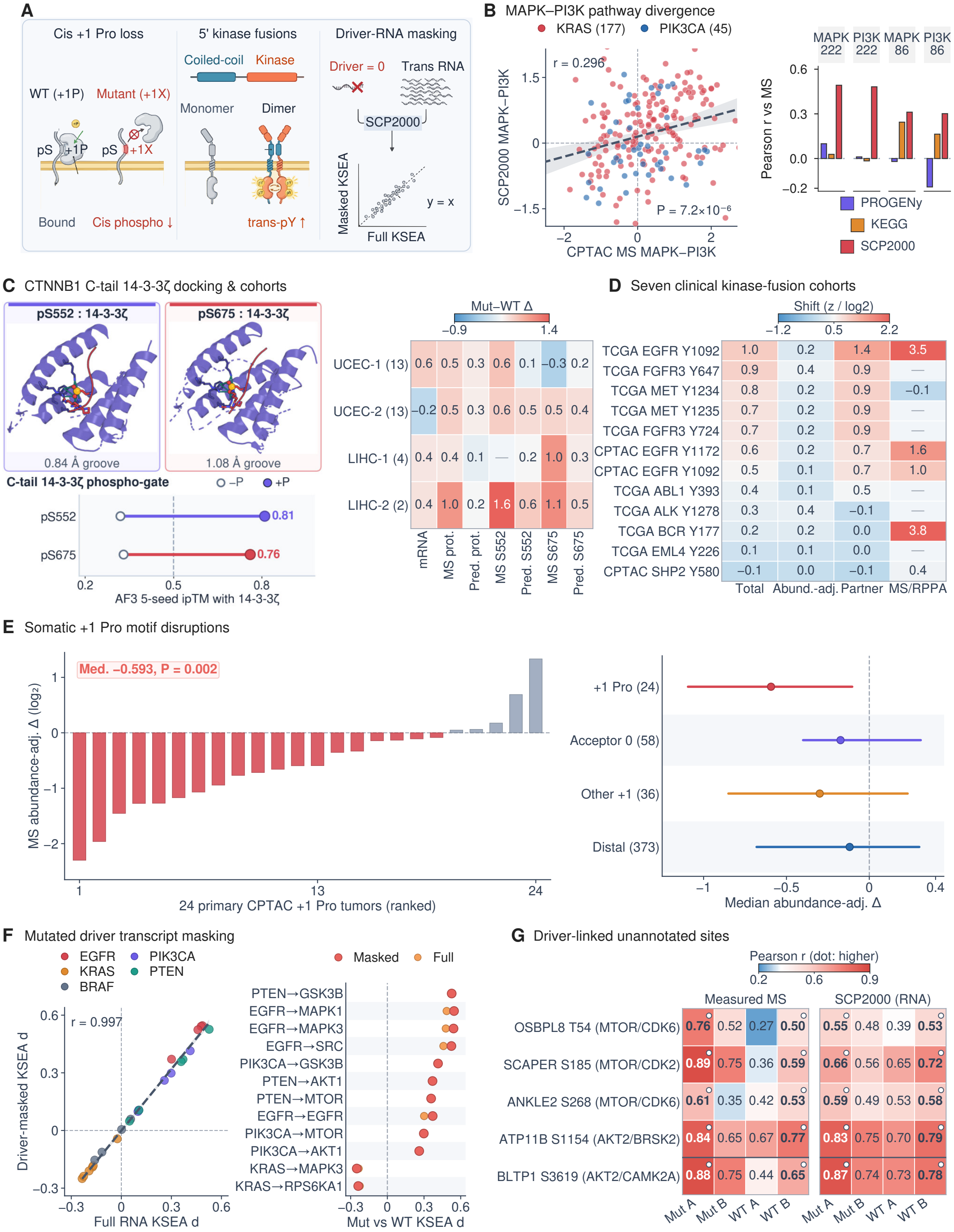



**Figure S8. Effects of somatic alterations on phosphosite motifs and kinase signaling**

**(A)** Schematic of cis motif disruption, kinase fusions, and driver-transcript masking analyses.

**(B)** MAPK versus PI3K signaling divergence in *KRAS*- and *PIK3CA*-mutant CPTAC tumors across all evaluable samples ($n = 222$) and the held-out evaluation subset ($n = 86$).

**(C)** AlphaFold 3 docking of 14-3-3ζ to phosphorylated versus unmodified β-catenin C-terminal peptides (left) and *CTNNB1* exon 3 mutant-versus-wild-type protein and phosphosite shifts across four uterine and liver cancer cohorts (right; dashes indicate unmeasured sites).

**(D)** Predicted and MS-measured total and abundance-adjusted phosphorylation across seven clinical kinase-fusion cohorts (dashes indicate unmeasured sites).

**(E)** MS phosphosite shifts following somatic loss of proline at position +1 adjacent to the phosphoacceptor across 24 CPTAC tumors.

**(F)** Genotype-associated kinase activity shifts across 24 driver–kinase pairs before and after masking the mutated driver transcript at inference.

**(G)** Genotype-dependent candidate upstream kinase ranking at unannotated sites across measured MS and SCP2000 (including the shift from CDK2 in wild-type tumors to mTOR in *PIK3CA*-mutant tumors at SCAPER S185). White dots mark the leading candidate in each genotype.

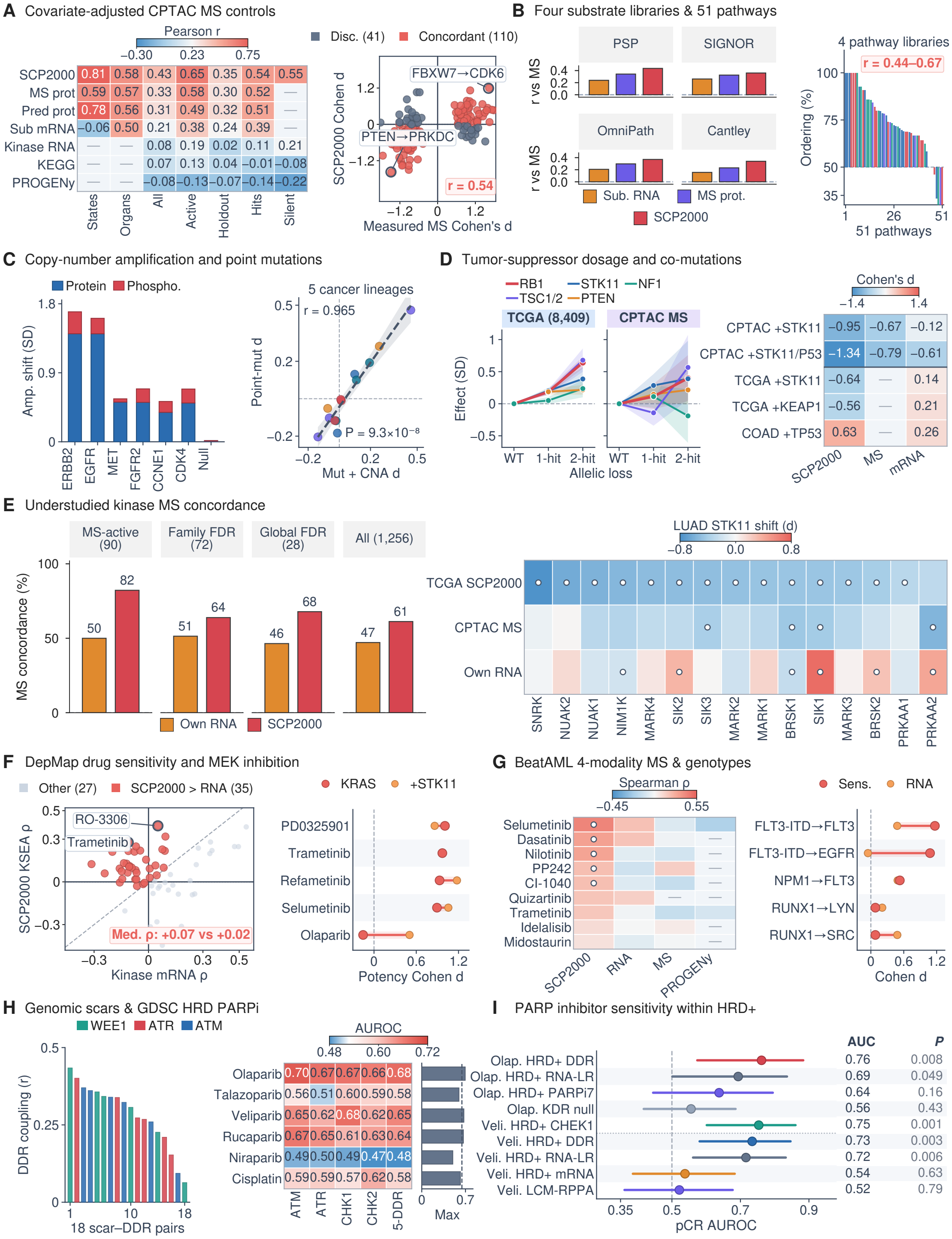


**Figure S9. Genotype-associated kinase signaling and drug sensitivity**

**(A)** Agreement with MS-derived kinase activity across sample groups and aggregation levels (left) and concordance of inferred versus measured effect sizes across 151 driver–kinase pairs (right).

**(B)** Comparisons across four kinase–substrate reference libraries (left) and paralog activity ordering across 51 pathways from four curated collections (right).

**(C)** Contributions of protein abundance and site-specific regulation following focal amplification (left) and concordance between point-mutation and combined mutation-plus-copy-number effect sizes across five cancer lineages (right).

**(D)** Signaling shifts by number of inactivated tumor-suppressor alleles (left) and co-mutation effects across CPTAC and TCGA cohorts (right).

**(E)** Directional agreement with substrate MS by family-wise versus global FDR selection (left) and AMPK/CAMKL signaling by *STK11* status in lung adenocarcinoma (right; white circles denote FDR $< 0.05$).

**(F)** Kinase activity and inhibitor sensitivity in cancer cell lines (left) and *KRAS*/*STK11* co-mutation drug-potency shifts (right).

**(G)** Multi-omic drug-sensitivity correlations in BeatAML specimens (left; white circles denote $P < 0.05$; dashes denote unavailable MS measurements) and genotype-associated target signaling shifts (right).

**(H)** Genomic instability, DNA damage response (ATM, ATR, CHEK1, CHEK2, and CDK2) signaling, and sensitivity to PARP inhibitors and cisplatin in GDSC.

**(I)** Pathological complete response discrimination within homologous recombination-deficient ($HRD^+$) I-SPY2 olaparib and veliparib subgroups.

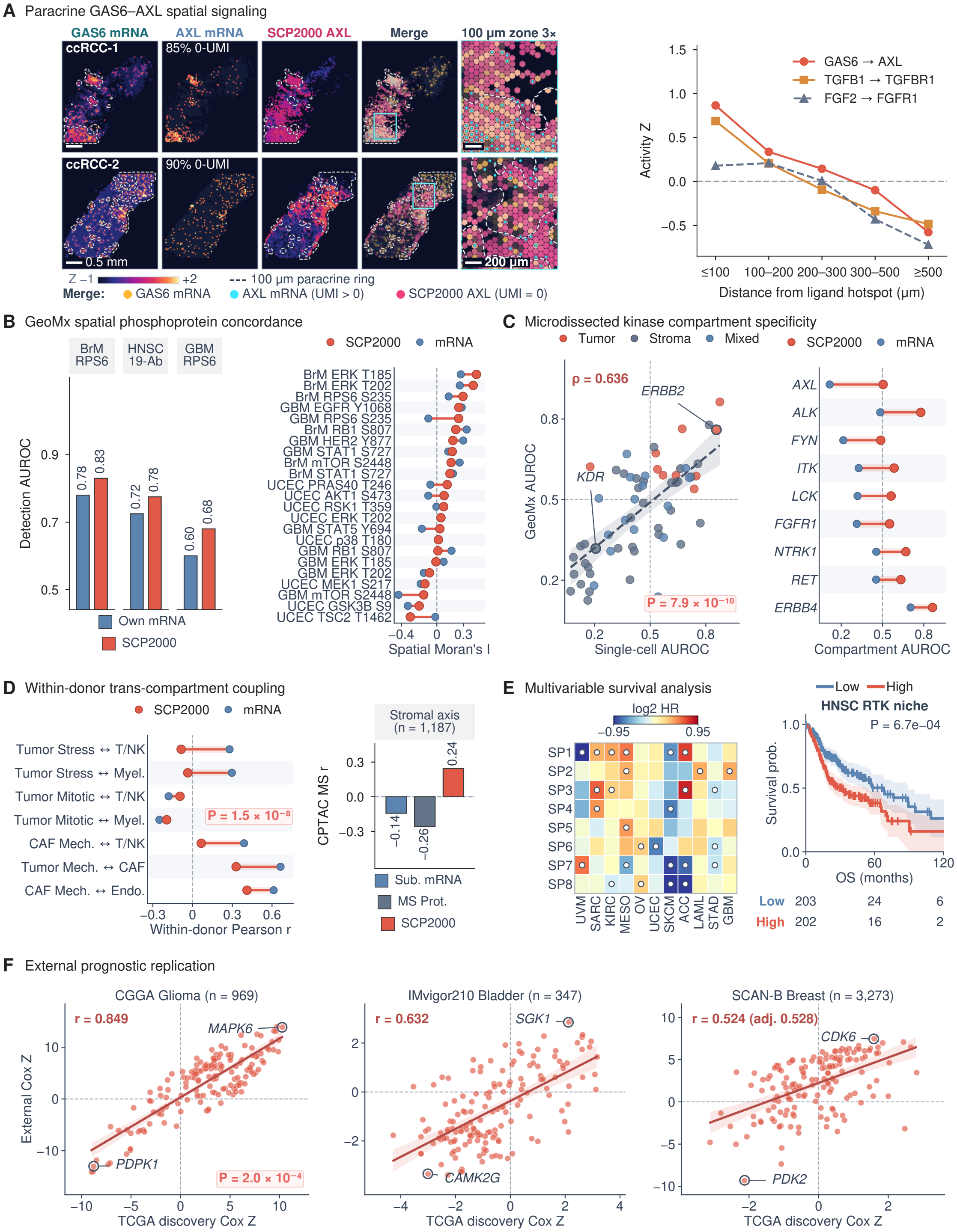


**Figure S10. Spatial signaling organization and survival associations across tumor compartments**

**(A)** Spatial Visium maps across renal and colorectal tumor sections (ccRCC-1, ccRCC-2, and CRC; left) and receptor signaling decay by distance from ligand-rich zones across spots without detectable receptor transcripts (right).

**(B)** Phospho-antibody hotspot AUROCs (left) and bivariate spatial Moran’s I (right) in matched GeoMx regions.

**(C)** Malignant-versus-stromal compartment enrichment across 62 approved anticancer kinase targets (left) and compartment discrimination AUROCs in UV-microdissected tissues (right).

**(D)** Reduced cross-lineage ambient correlation within single-cell donors (left) versus positive stromal-axis concordance with CPTAC mass spectrometry ($n = 1,187$; right).

**(E)** Cancer-type-adjusted survival associations across the eight signaling programs (SP1–SP8; left; white circles denote $FDR < 0.05$) and within-stage overall survival stratified by fibrovascular stromal signaling in TCGA head and neck squamous cell carcinoma ($n = 405$; right).

**(F)** Reproducibility of age-adjusted kinase Cox Z scores between TCGA and external cohorts (CGGA glioma, IMvigor210 urothelial carcinoma, and SCAN-B breast cancer).

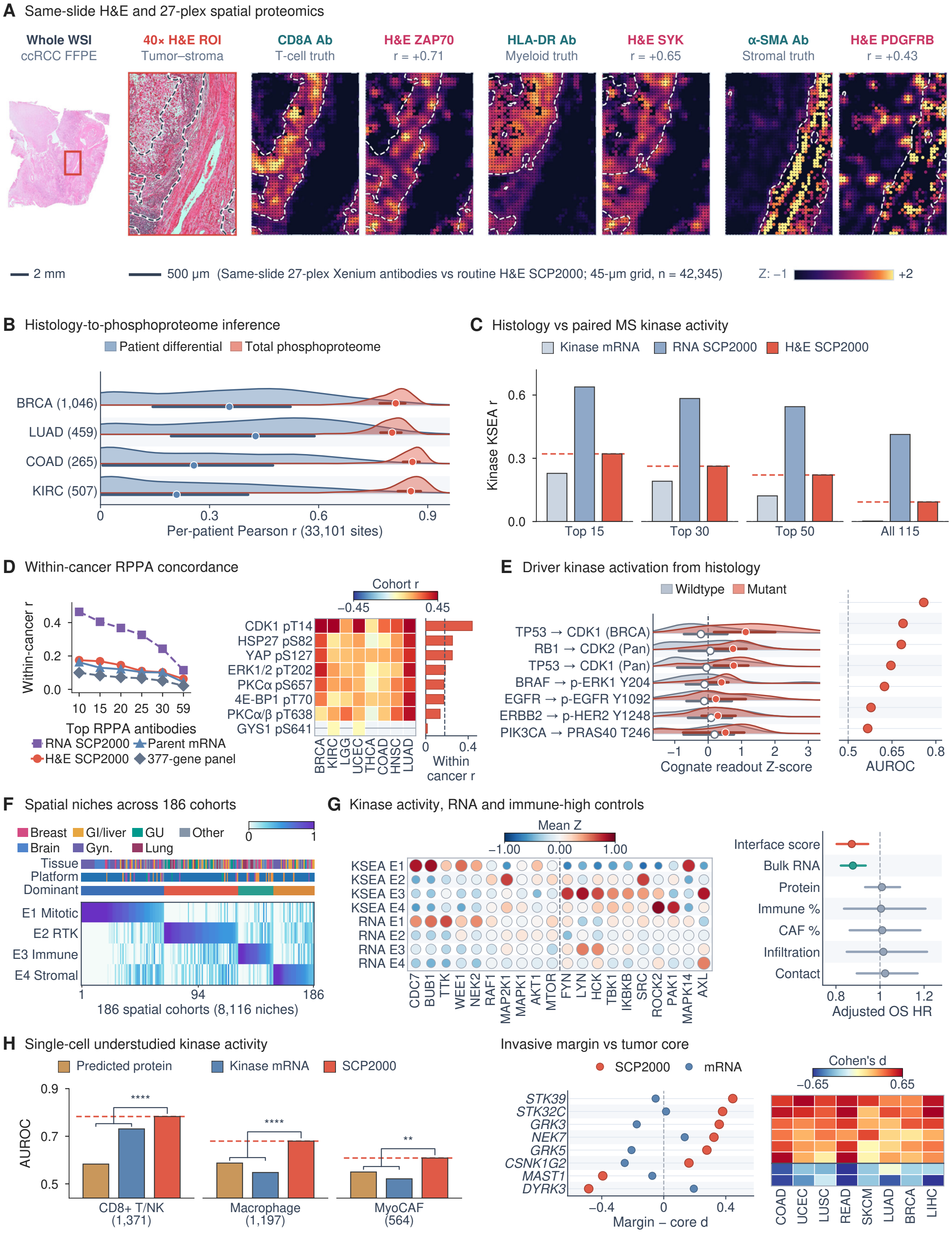


**Figure S11. Validation of histology-inferred spatial signaling and microenvironment niches**

**(A)** Whole-slide ccRCC H&E image (45-μm grid, n = 42,345 units) and 40× invasive-margin region (n = 1,682 units) comparing H&E-inferred immune, myeloid, and stromal kinase activities with paired Xenium immunofluorescence staining.

**(B)** Per-patient Pearson correlations across 33,101 core phosphosites between profiles inferred from routine H&E images and paired bulk RNA across four TCGA cancer types ($n = 2,277$).

**(C)** Concordance of H&E-inferred kinase activities with matched breast tumor mass spectrometry across top-ranked kinase subsets.

**(D)** Within-cancer correlations of H&E-inferred signaling with TCPA phospho-antibody measurements compared against the 377-gene histology panel.

**(E)** Downstream signaling stratification by somatic driver mutation status in histology-inferred profiles.

**(F)** 186 Visium and GeoMx spatial cohorts ordered by predominant signaling niche (E1–E4), annotated by tissue type and assay platform.

**(G)** Kinases excluded from niche definitions (left; color denotes mean Z score and bubble size the fraction above the gene-specific mean) and multivariable-adjusted overall survival HRs in 3,901 immune-infiltrated tumors (right).

**(H)** Understudied kinase activity inferred from structurally predicted substrates across single-cell cohorts (left) and 1,149 paired invasive-front versus tumor-core histology regions (right).

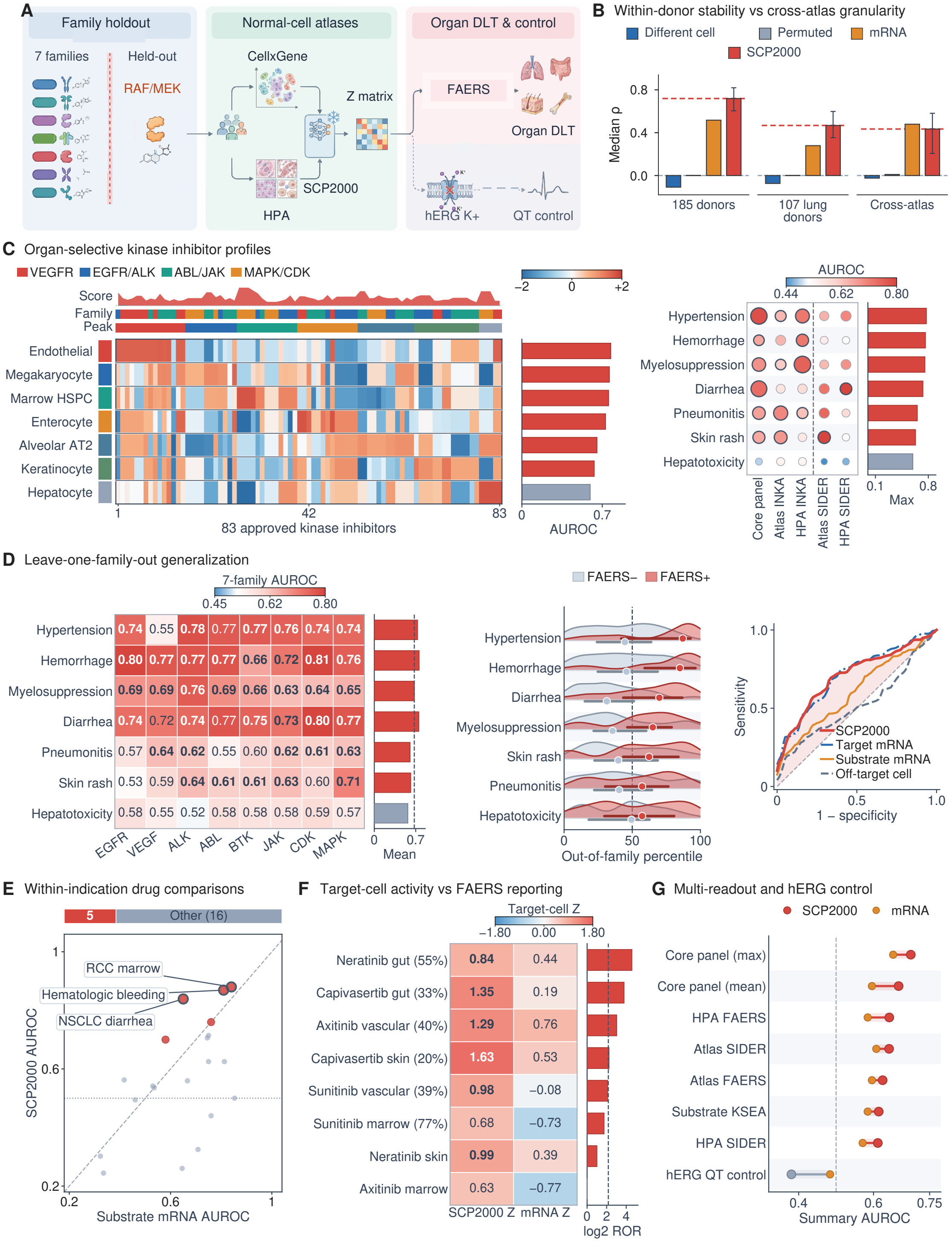


**Figure S12. Prediction of organ toxicities from normal-cell target phosphorylation**

**(A)** Leave-one-kinase-family-out validation design across 83 FDA-approved kinase inhibitors, 5,686 normal single-cell states, 155 HPA cell types, FAERS, and SIDER 4.1.

**(B)** Reproducibility within healthy donor cohorts (185 multi-organ and 107 lung donors) and across normal tissue atlases (155 HPA versus 5,686 single-cell states).

**(C)** Basal phosphorylation of drug targets across normal cell lineages (left) and organ-toxicity AUROCs across scoring methods (core panel, Atlas INKA, HPA INKA) and adverse-event databases (FAERS and SIDER 4.1; right).

**(D)** Stability across held-out kinase families (left), organ-stratified distributions for FAERS-positive versus FAERS-negative drugs (center), and pooled out-of-fold ROC curves (right).

**(E)** Enrichment of dose-limiting toxicity (DLT) drug–organ pairs within clinical indications.

**(F)** Standardized target phosphorylation, target mRNA, FDA label incidence, and FAERS $\log_2$ reporting odds ratios (RORs) for representative drug–organ toxicities.

**(G)** Head-to-head AUROC comparison across phosphorylation scores, mRNA baselines, adverse-event databases, and the cardiomyocyte hERG potassium-channel QT prolongation negative control.

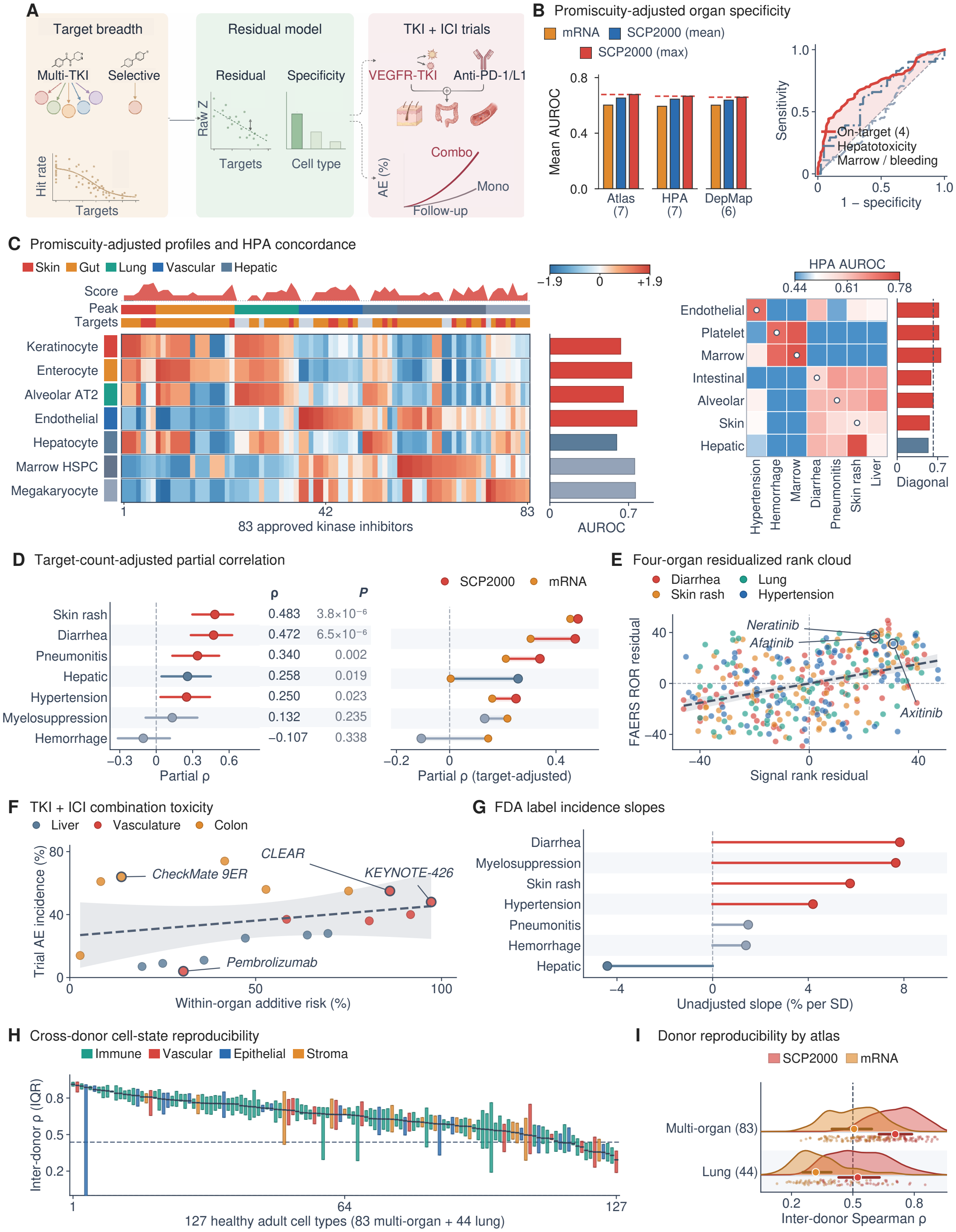


**Figure S13. Cell-type specificity and target-breadth controls in organ toxicity prediction**

**(A)** Workflow for target-count promiscuity adjustment ($\log_2$ target count), matched-versus-mismatched cell-type specificity testing, and additive dual-mechanism TKI-plus-ICI organ risk scoring.

**(B)** Comparison across healthy human single-cell (Atlas), HPA normal-tissue, and DepMap cancer cell-line baselines using the same scoring method (left) and organ-category ROC curves (right).

**(C)** Target-count-adjusted organ signaling specificity and matched versus mismatched cell-type AUROCs across Atlas and HPA.

**(D)** Partial Spearman correlations adjusted for $\log_2$ target count (with Fisher 95% CIs) compared with target mRNA.

**(E)** Cross-organ residual ranks of signaling and FAERS reporting odds ratios.

**(F)** Within-organ additive dual-mechanism risk scores versus phase 3 clinical trial adverse event incidence across the liver, colon, and vasculature (six regimens per organ; 18 observations).

**(G)** Change in FDA label-reported adverse event incidence per SD of target phosphorylation.

**(H)** Cross-donor correlations across 127 healthy adult cell types (83 multi-organ and 44 lung cell types). Intervals show IQRs.

**(I)** Distributions of cell-type median cross-donor correlations across the multi-organ (83 cell types across 185 donors) and lung (44 cell types across 107 donors) atlases.

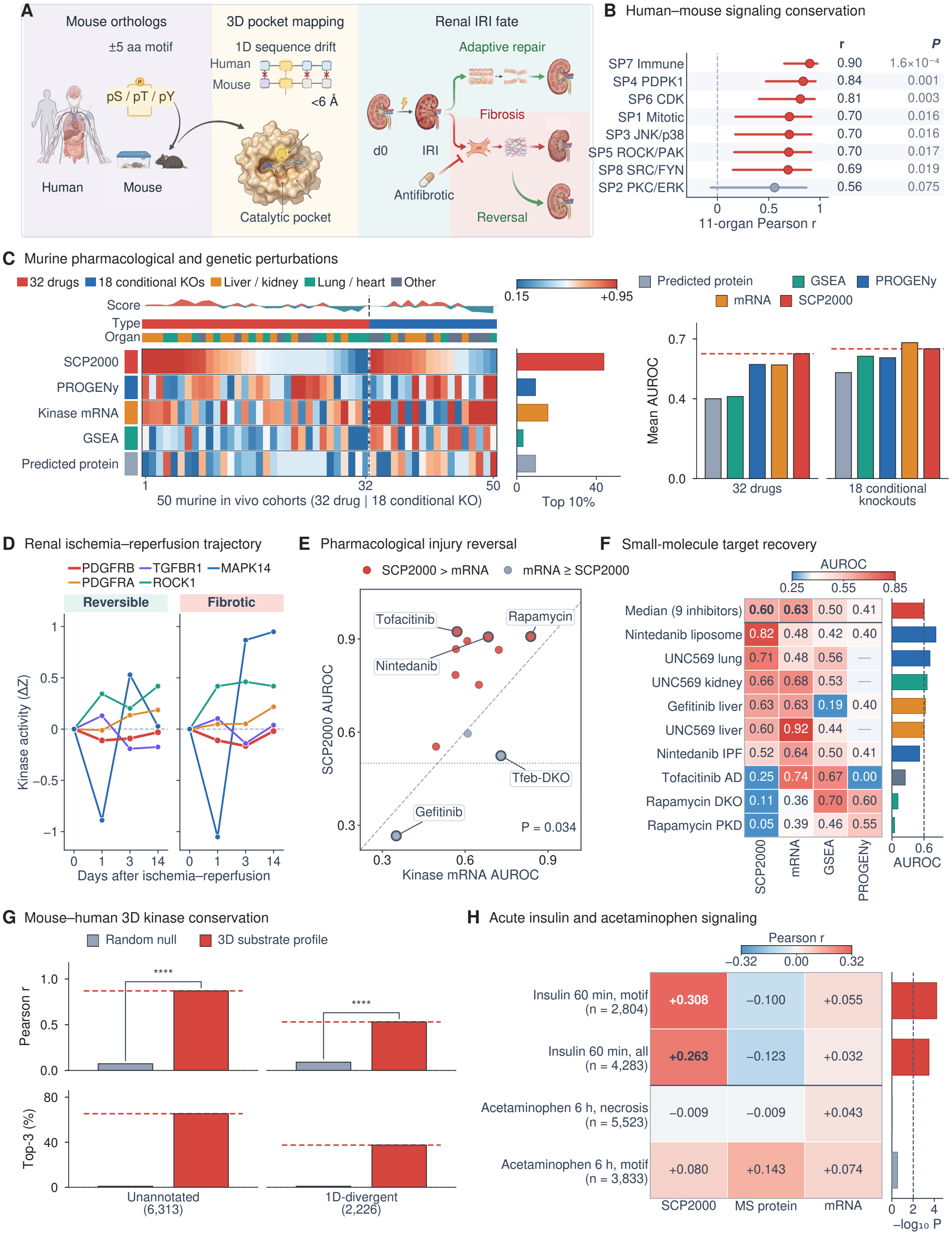


**Figure S14. Cross-species signaling conservation and in vivo perturbation dynamics in mice**

**(A)** Human–mouse ortholog mapping and cross-species analysis across 50 in vivo perturbation cohorts, 58 Collaborative Cross strains, structurally predicted substrates, and renal ischemia–reperfusion models.

**(B)** Pearson correlations between human and mouse activity profiles for each signaling program in Figure 1I across 11 matched organs. Bars indicate 95% CIs.

**(C)** Target recovery across 32 murine pharmacological and 18 conditional-knockout cohorts compared with PROGENy, kinase mRNA, GSEA, and predicted parent protein.

**(D)** Individual inferred activity trajectories for each of the five remodeling kinases (PDGFRB, PDGFRA, TGFBR1, ROCK1, and MAPK14) across days 0, 1, 3, and 14 following reversible versus fibrotic renal ischemia–reperfusion injury (six shared controls at baseline and two mice per group on each of days 1, 3, and 14).

**(E)** AUROCs for reversal of human disease-associated signaling across all 12 vehicle-controlled murine antifibrotic treatment arms comparing inferred kinase activity with kinase mRNA (two-sided paired Wilcoxon $P = 0.034$).

**(F)** Small-molecule target recovery across nine annotated kinase inhibitor cohorts. Dashes indicate unmapped targets.

**(G)** Mouse–human conservation of structurally predicted kinase–substrate profiles across 6,313 unannotated pairs and 2,226 sequence-divergent (1D-mutated) pairs.

**(H)** Site-level concordance with mouse phosphoproteomics after acute hepatic insulin stimulation (60 min) or acetaminophen-induced renal injury (6 h).

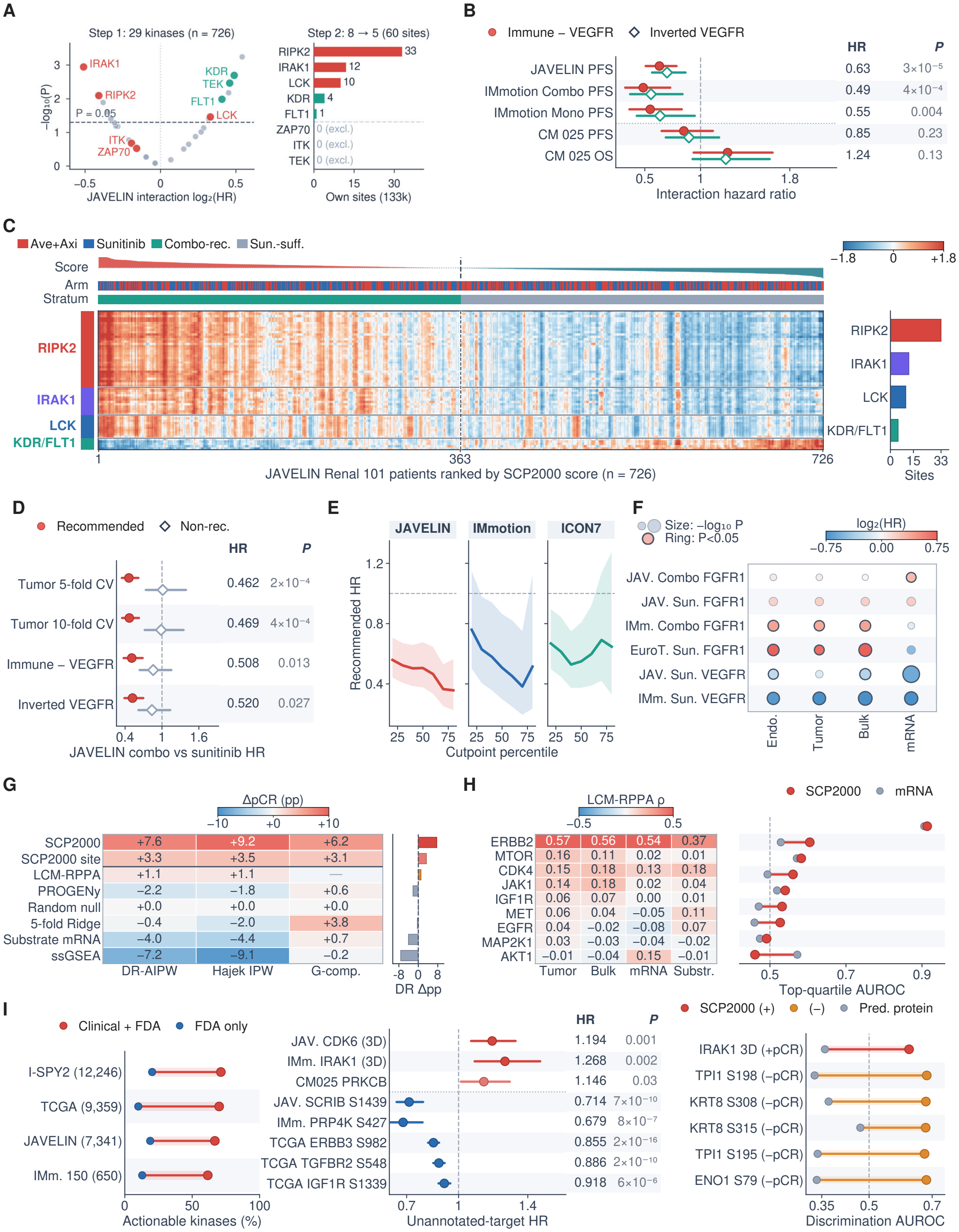


**Figure S15. Cross-trial transfer and counterfactual evaluation of pretreatment phosphorylation scores**

**(A)** Left, treatment interactions for 29 candidate kinases in JAVELIN Renal 101 ($n = 726$). Colors identify immune and angiogenic kinases; the dashed line marks $P = 0.05$. Right, number of sites on each selected kinase in the reference catalog.

**(B)** Treatment interactions for the immune–vascular difference score and inverted vascular score across trials. P values and printed HRs correspond to the immune–vascular score from likelihood-ratio tests.

**(C)** JAVELIN Renal 101 biopsies ($n = 726$) ordered by the immune-versus-angiogenic signaling score across 60 cataloged phosphosites. Tracks indicate treatment arm and score group.

**(D)** Treatment HRs within groups defined by fivefold or tenfold cross-validation, including tumor-compartment scores, in JAVELIN Renal 101. P values indicate treatment-by-group interactions.

**(E)** Progression-free survival HRs across score-percentile thresholds (P20–P80) in JAVELIN Renal 101, IMmotion150, and ICON7. Bands show 95% CIs.

**(F)** Compartment-specific scores and survival across renal trial arms (bubble color encodes $\log_2$ HR and bubble size encodes $-\log_{10} P$).

**(G)** Estimated change in I-SPY2 pCR in percentage points (ΔpCR) relative to the observed rate in each method’s evaluation cohort across doubly robust augmented inverse probability weighting (DR-AIPW), Hájek inverse probability weighting, and g-computation. Dashes denote unavailable estimates.

**(H)** Correlation (left) and top-quartile discrimination AUROC (right) against RPPA measurements in microdissected tumor epithelium.

**(I)** Proportion of clinically associated understudied/unannotated kinase hits across cohorts (left), survival HRs across renal and pan-cancer cohorts (center), and I-SPY2 pCR discrimination using unannotated substrate phosphosites compared with predicted parent protein (right; signs indicate associations with pCR [+] or residual disease [−]).

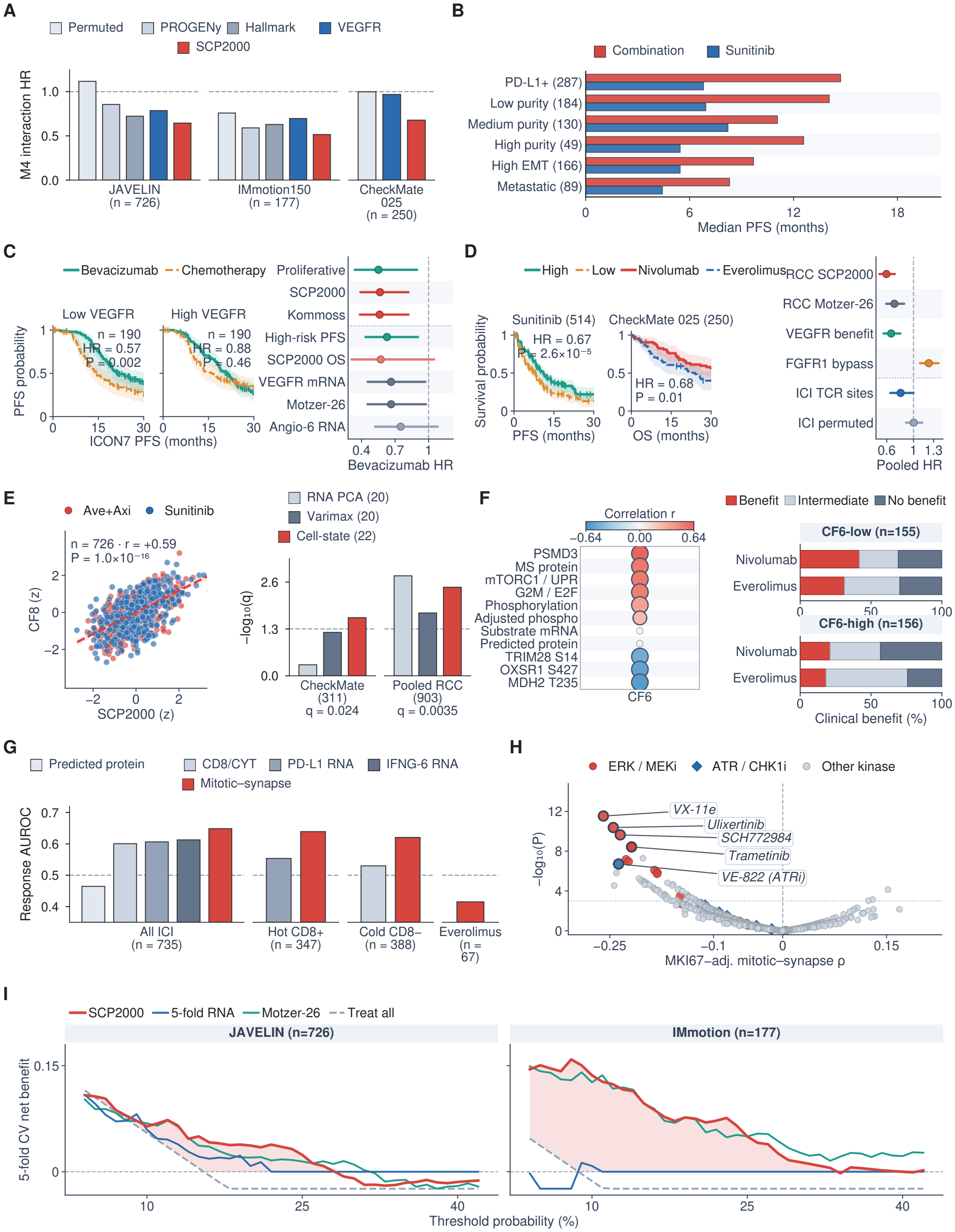


**Figure S16. Multivariable treatment interactions and latent cell-state factors in clinical trials**

**(A)** Treatment-interaction HRs across sequential nested multivariable Cox covariate adjustments (clinical risk, PD-L1 status, angiogenesis, and T cell signatures) in JAVELIN Renal 101, IMmotion150, and CheckMate 025.

**(B)** Median PFS for avelumab plus axitinib versus sunitinib across high-scoring JAVELIN Renal 101 subgroups defined by PD-L1 status, pathology H&E tumor-purity tertiles, an epithelial–mesenchymal transition signature, or metastatic biopsy.

**(C)** ICON7 ovarian cancer progression-free survival curves stratified at the median KDR/FLT1 phosphorylation score (left) and bevacizumab HRs across molecular subtypes and transcriptomic baselines (right).

**(D)** Survival stratified by target-pathway phosphorylation in first-line sunitinib monotherapy ($n = 514$; high versus low inferred KDR, FLT1, and TEK signaling) and CheckMate 025 ($n = 250$; LCK interaction; left), alongside pooled effect estimates by therapeutic mechanism (right).

**(E)** Left, cell-state factor 8 (CF8) versus the immune-versus-angiogenic signaling score in JAVELIN Renal 101 ($n = 726$). Right, head-to-head treatment-interaction comparison of the 22 cell-state features against 20 unsupervised RNA principal components for overall survival in CheckMate 009, 010, and 025 ($n = 311$; Table S5H).

**(F)** Multi-omic correlates of cell-state factor 6 (CF6), including CPTAC mass-spectrometry protein abundance, total phosphorylation, and protein-adjusted phosphorylation alongside predicted-protein and substrate-mRNA controls (across the 793-tumor held-out CPTAC cohort, with paired phosphoproteomics in $n = 567–598$; left), and clinical benefit categories across CF6 strata in CheckMate 009, 010, and 025 ($n = 311$, right; Table S5).

**(G)** Immunotherapy response discrimination across six pan-cancer checkpoint cohorts ($n = 735$) and everolimus control patients ($n = 67$) using mitotic and immune-synapse phosphorylation axes.

**(H)** Volcano plot of MKI67-adjusted drug-sensitivity associations for the mitotic–immune synapse score across 726 kinase and targeted compound screens in CCLE.

**(I)** Fivefold cross-validated decision curves for 12-month progression-free survival in JAVELIN Renal 101 ($n = 726$) and IMmotion150 ($n = 177$), comparing the model based on the immune-versus-angiogenic signaling score, a fivefold penalized whole-transcriptome model, the published Motzer signature, and a treat-all combination-therapy strategy.

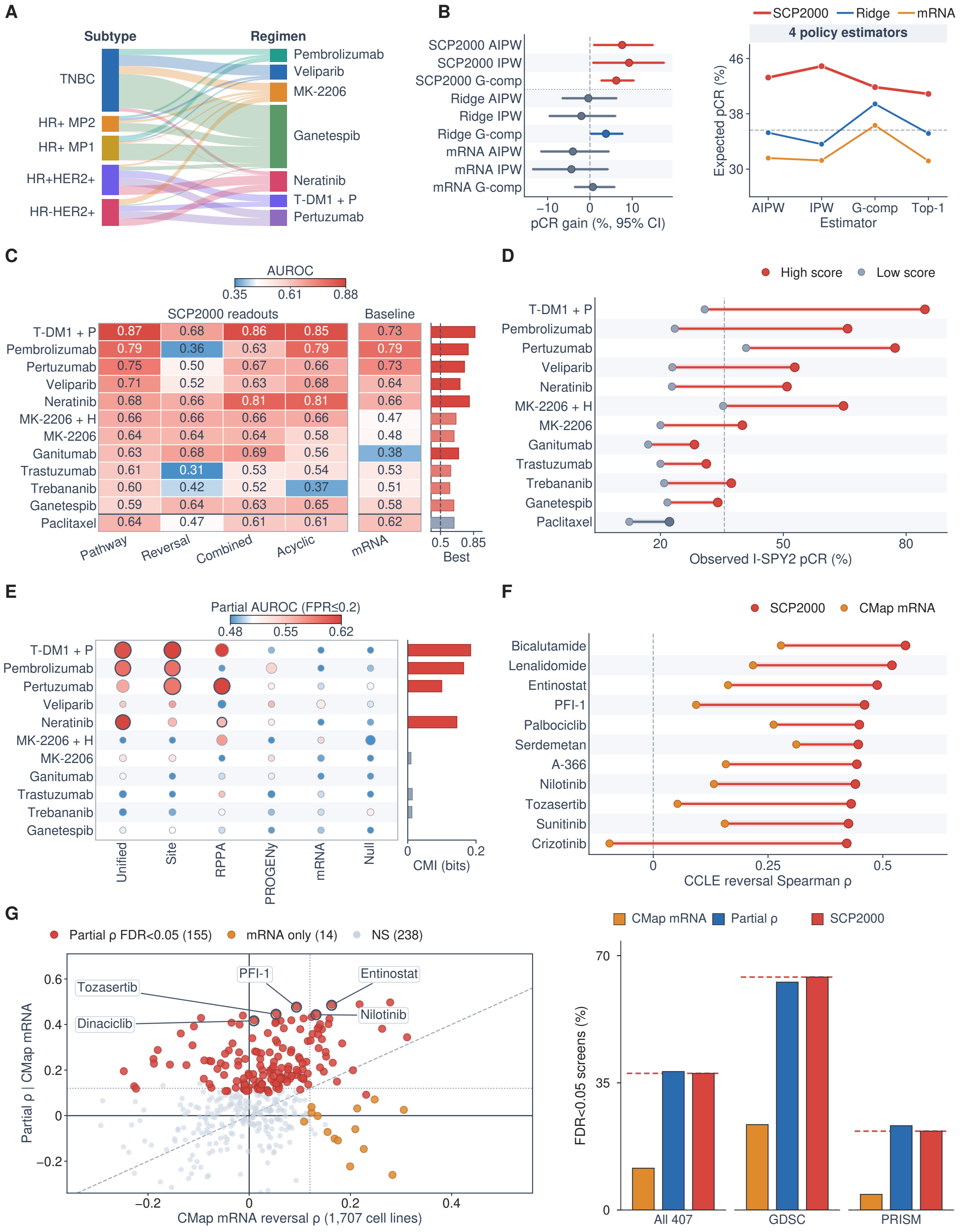



**Figure S17. Neoadjuvant response stratification in I-SPY2 and cell-line drug sensitivity**

**(A)** Subtype-eligible reallocation of 808 I-SPY2 participants from the 11 targeted arms to their highest-scoring eligible regimen (seven regimens selected). Flow widths indicate patient counts.

**(B)** Estimated pCR gains with 95% bootstrap CIs across three counterfactual estimators (left) and expected pCR rates by estimator alongside observed rates among patients whose assigned treatment matched their highest-ranked eligible regimen (Top-1; right).

**(C)** AUROCs for pCR by treatment arm (including paclitaxel controls) comparing target mRNA, pathway phosphorylation, perturbation reversal, combined, and cell-cycle-adjusted (De-cycled) scores, alongside the strongest single feature per arm (Best).

**(D)** Observed pCR rates stratified at the within-arm median pretreatment pathway phosphorylation score (high score versus low score) across all 11 targeted arms and paclitaxel controls; the dashed line marks the 35.6% observed overall rate.

**(E)** Standardized partial AUROC for false-positive rates up to 0.20 (color) and conditional mutual information (CMI) given hormone receptor status, HER2 status, and PAM50 subtype (bubble size; black outlines mark $FDR < 0.05$). Bars at the right show within-arm CMI for the regimen scores used in Figure 6H.

**(F)** Drug rankings by reversal of phosphorylation versus CMap transcriptional profiles.

**(G)** Partial correlations with drug sensitivity across 407 CCLE screens (1,707 cell lines) after adjusting for CMap transcriptional reversal.

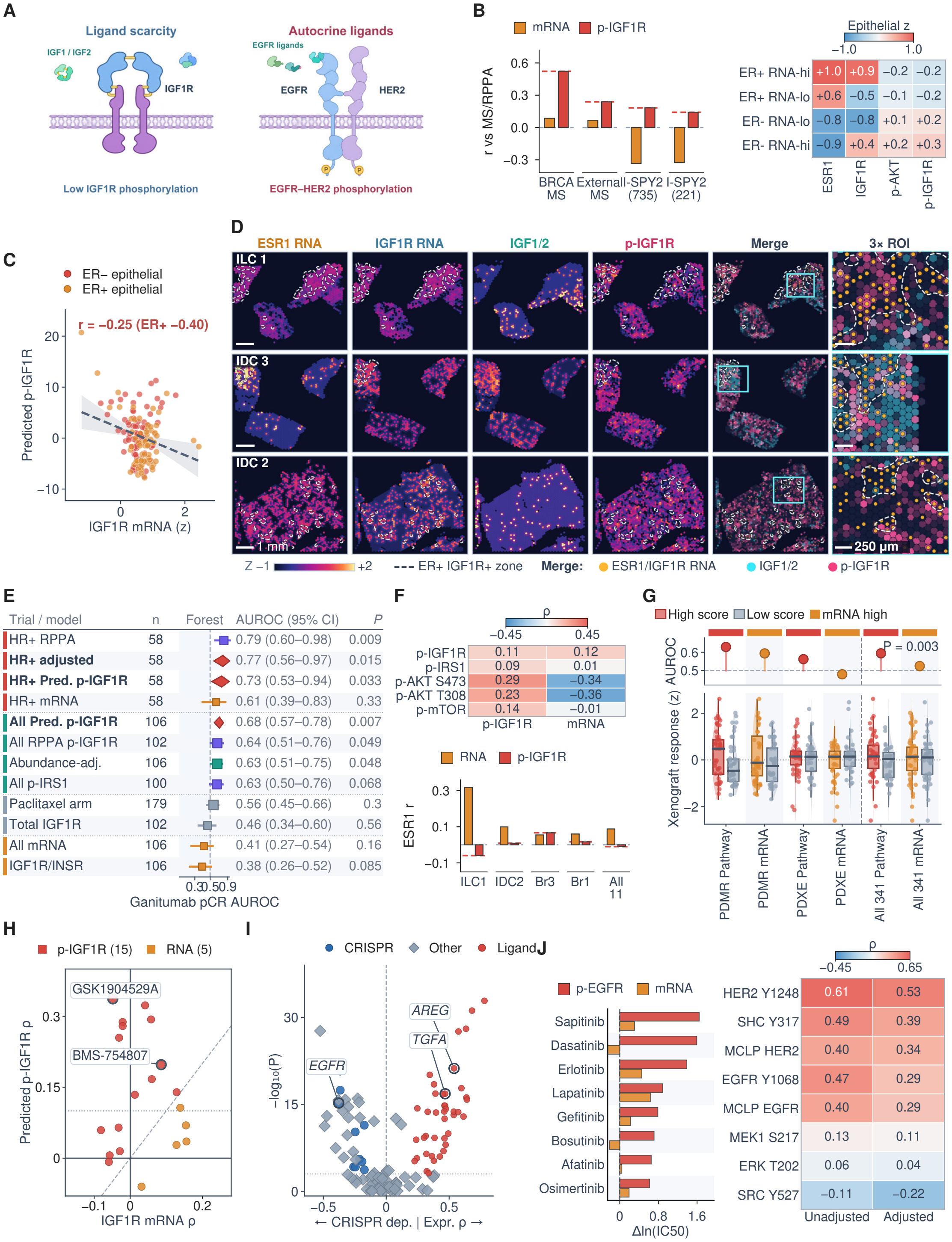


**Figure S18. Ligand-dependent IGF1R and wild-type EGFR signaling across tumors and preclinical models**

**(A)** Proposed effects of ligand scarcity and autocrine ligand production.

**(B)** Correlations of inferred IGF1R signaling and *IGF1R* mRNA with MS and RPPA measurements in CPTAC and I-SPY2 breast tumors (left) and standardized epithelial p-IGF1R, p-AKT, and *IGF1R* mRNA across estrogen-receptor and RNA-expression strata (right).

**(C)** *IGF1R* transcripts and inferred activity across 68 estrogen receptor-positive malignant epithelial states.

**(D)** Visium maps of *ESR1* (amber), *IGF1R* (blue), *IGF1/2* (teal), and inferred IGF1R signaling (crimson) across three breast tumor sections.

**(E)** Response discrimination (AUROC) in the I-SPY2 ganitumab arm using the perturbation reversal score (matching Figures 7C–7D), receptor mRNA, and total protein, alongside paclitaxel controls.

**(F)** Correlations with RPPA measurements in microdissected tumor epithelium (top) and correlations with *ESR1* across 11 breast Visium sections (bottom).

**(G)** Individual xenograft tumor-volume responses across 341 model–regimen pairs targeting the IGF1R–PI3K–AKT–mTOR axis stratified by inferred IGF1R pathway signaling versus *IGF1R* mRNA.

**(H)** IGF1R signaling versus *IGF1R* mRNA as predictors of drug sensitivity across 20 cell-line screens.

**(I)** Combined volcano plot of CRISPR Chronos genetic dependencies (left) and ligand/transcript expression correlations (right) comparing high- versus low-EGFR-signaling cell lines with wild-type, nonamplified *EGFR* and *ERBB2* (n = 283).

**(J)** Differences in log $IC_{50}$ for eight EGFR/HER and SRC family inhibitors between signaling groups (left) and unadjusted versus receptor-mRNA-adjusted correlations with CCLE and MCLP RPPA phosphorylation measurements (right).

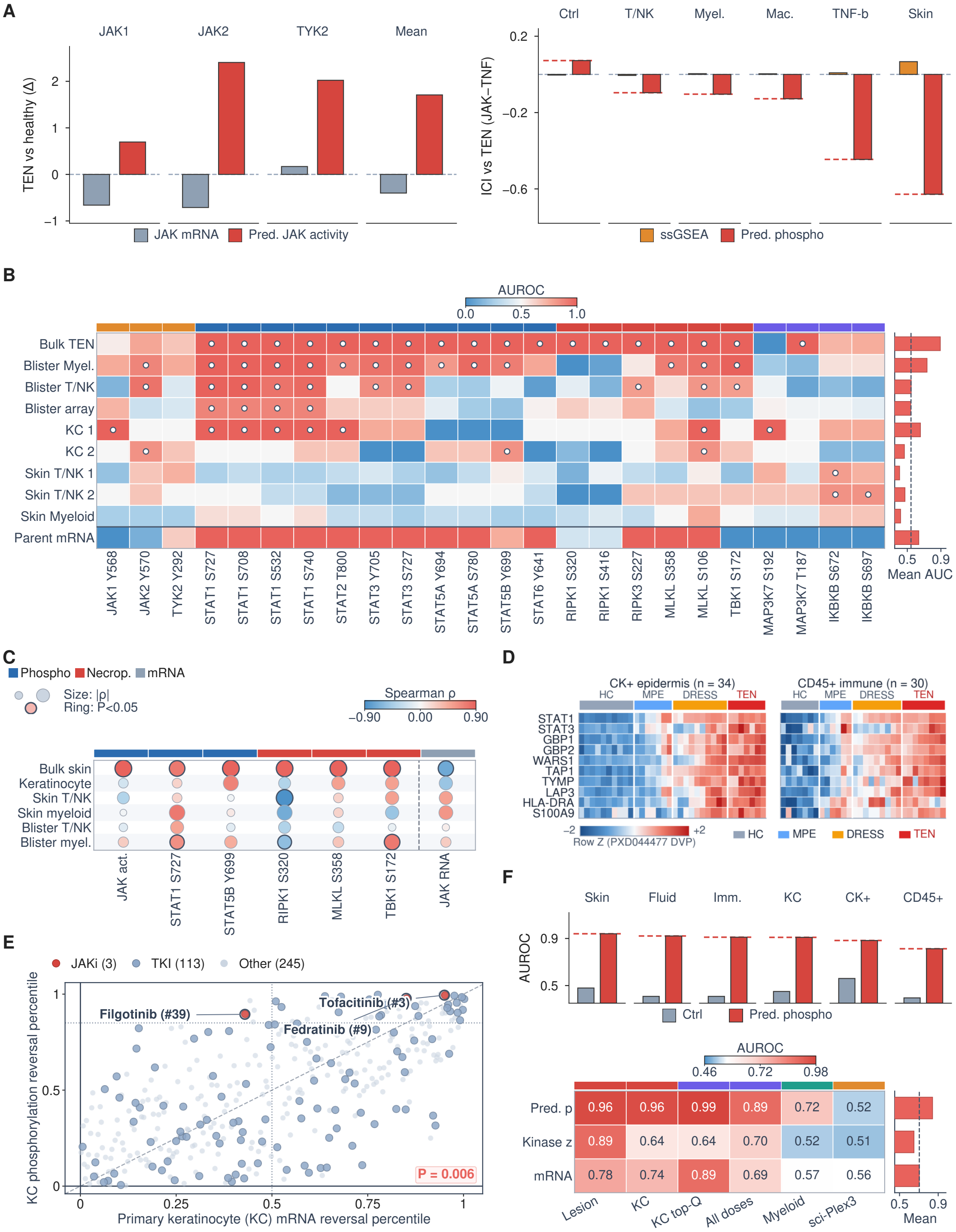


**Figure S19. JAK–STAT signaling and compound reversal analyses in severe cutaneous drug reactions**

**(A)** *JAK* transcripts and inferred activity in skin lesions (left) and relative JAK minus TNF signaling skew across cutaneous and immune cell compartments (right).

**(B)** Clinical severity discrimination (AUROC) for 24 JAK–STAT (3 JAK, 11 STAT), necroptosis (6 RIPK1/RIPK3/MLKL/TBK1), and inflammatory (4 MAP3K7/IKBKB) effector phosphosites across SJS/TEN skin, blister-fluid, and single-cell cohorts (white circles denote FDR $< 0.05$).

**(C)** Rank correlations ($|\rho|$, bubble size) with clinical severity across bulk skin, keratinocyte, and skin or blister-fluid immune compartments.

**(D)** Row-standardized protein abundance measured by deep visual proteomics (DVP) in microdissected $CK^+$ epidermis ($n = 34$) and $CD45^+$ immune infiltrates ($n = 30$) across healthy controls (HC), maculopapular exanthema (MPE), drug reaction with eosinophilia and systemic symptoms (DRESS), and toxic epidermal necrolysis[5] (TEN).

**(E)** Retrieval of JAK inhibitors across 361 Tahoe-100M compounds by reversal of primary keratinocyte (KC) phosphorylation versus mRNA profiles.

**(F)** Concordance with independent SJS/TEN transcriptomic and DVP proteomic compartments (top) and JAK-inhibitor retrieval benchmarks across whole-lesion, keratinocyte, dose-series, and myeloid/erythroleukemia chemical screens (bottom).

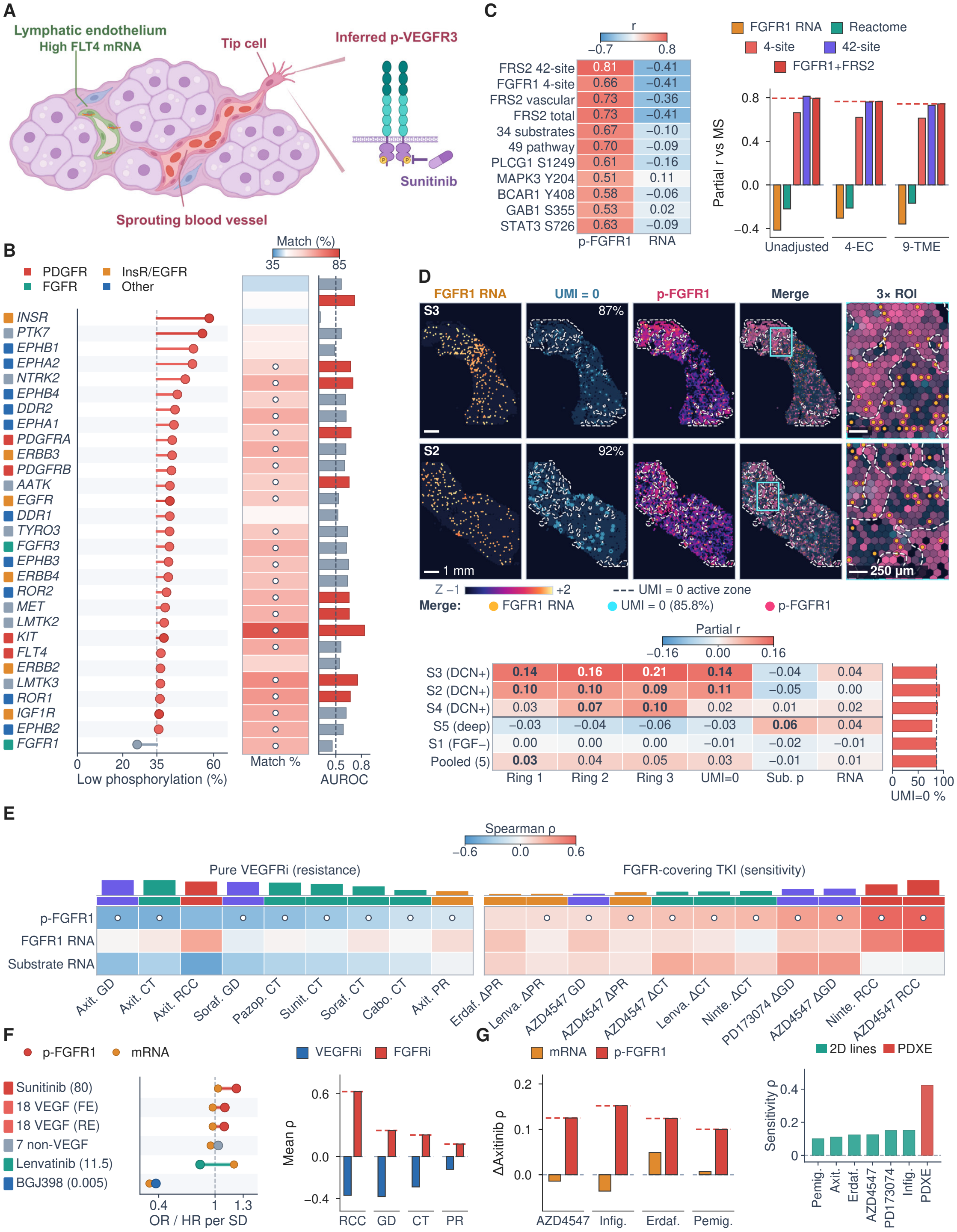



**Figure S20. Compartment-specific FGFR1 and VEGFR3 signaling and inhibitor selectivity**

**(A)** Schematic comparing *FLT4* transcript enrichment in lymphatic endothelium with inferred VEGFR3 phosphorylation in sprouting blood vessel endothelium in renal tumors. Sunitinib inhibits the intracellular kinase domain of VEGFR3.

**(B)** Low-phosphorylation percentages, high-mRNA match rates, and site-prediction AUROCs across 29 receptor tyrosine kinases (colored by RTK subfamily) in CPTAC tumors with high receptor mRNA expression.

**(C)** Correlations of adaptor-level p-FRS2 (42 sites), receptor-level p-FGFR1 (4 sites), and bulk *FGFR1* mRNA with MS-measured FRS2 S221 and downstream substrates in clear cell renal cell carcinoma (left), and partial correlations adjusted for endothelial and stromal markers (right).

**(D)** Visium spatial maps and zero-UMI transcript proportions in ccRCC sections lacking detectable *FGFR1* transcripts (top) and compartment- and ring-adjusted partial correlations (bottom).

**(E)** Sensitivity correlations for FGFR and VEGFR inhibitors across GDSC, CTRP, PRISM, and RCC cell-line screens (white circles denote $P < 0.05$).

**(F)** Clinical and xenograft effect sizes ordered by biochemical FGFR1-versus-KDR selectivity ratio (left) and 2D monolayer cell-line comparisons (right).

**(G)** Relative sensitivity correlations ($\Delta$Axitinib $\rho$) for selective FGFR inhibitors (AZD4547, infigratinib, erdafitinib, and pemigatinib; left) and comparison of 2D monolayer cell lines versus vascularized PDXE xenografts (right).

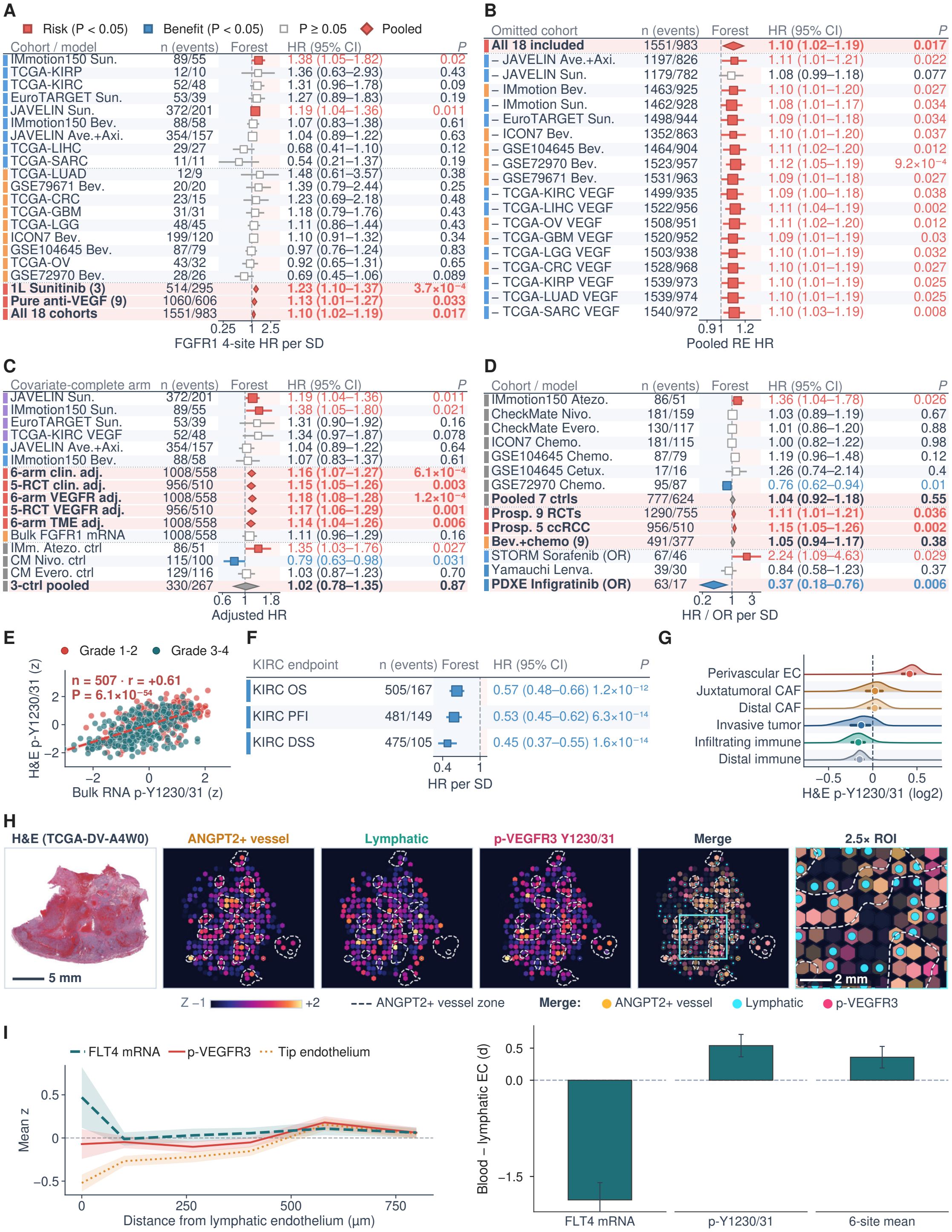

**A**



| Cohort / model | n (events) | Forest | HR (95% CI) | *P* |
|---|---|---|---|---|
| IMmotion150 Sun. | 89/55 | | 1.38 (1.05–1.82) | 0.02 |
| TCGA-KIRP | 12/10 | | 1.36 (0.63–2.93) | 0.43 |
| TCGA-KIRC | 52/48 | | 1.31 (0.96–1.78) | 0.09 |
| EuroTARGET Sun. | 53/39 | | 1.27 (0.89–1.83) | 0.19 |
| JAVELIN Sun. | 372/201 | | 1.19 (1.04–1.36) | 0.011 |
| IMmotion150 Bev. | 88/58 | | 1.07 (0.83–1.38) | 0.61 |
| JAVELIN Ave.+Axi. | 354/157 | | 1.04 (0.89–1.22) | 0.63 |
| TCGA-LIHC | 29/27 | | 0.68 (0.41–1.10) | 0.12 |
| TCGA-SARC | 11/11 | | 0.54 (0.21–1.37) | 0.19 |
| TCGA-LUAD | 12/9 | | 1.48 (0.61–3.57) | 0.38 |
| GSE79671 Bev. | 20/20 | | 1.39 (0.79–2.44) | 0.25 |
| TCGA-CRC | 23/15 | | 1.23 (0.69–2.18) | 0.48 |
| TCGA-GBM | 31/31 | | 1.18 (0.79–1.76) | 0.43 |
| TCGA-LGG | 48/45 | | 1.11 (0.86–1.44) | 0.43 |
| ICON7 Bev. | 199/120 | | 1.10 (0.91–1.32) | 0.34 |
| GSE104645 Bev. | 87/79 | | 0.97 (0.76–1.24) | 0.83 |
| TCGA-OV | 43/32 | | 0.92 (0.65–1.31) | 0.65 |
| GSE72970 Bev. | 28/26 | | 0.69 (0.45–1.06) | 0.089 |
| **1L Sunitinib (3)** | 514/295 | | **1.23 (1.10–1.37)** | $\mathbf{3.7×10^{-4}}$ |
| **Pure anti-VEGF (9)** | 1060/606 | | **1.13 (1.01–1.27)** | **0.033** |
| **All 18 cohorts** | 1551/983 | | **1.10 (1.02–1.19)** | **0.017** |



**B**

| Omitted cohort | n (events) | Forest | HR (95% CI) | *P* |
|---|---|---|---|---|
| **All 18 included** | 1551/983 | | **1.10 (1.02–1.19)** | **0.017** |
| – JAVELIN Ave.+Axi. | 1197/826 | | 1.11 (1.01–1.21) | 0.022 |
| – JAVELIN Sun. | 1179/782 | | 1.08 (0.99–1.18) | 0.077 |
| – IMmotion Bev. | 1463/925 | | 1.10 (1.01–1.20) | 0.027 |
| – IMmotion Sun. | 1462/928 | | 1.08 (1.01–1.17) | 0.034 |
| – EuroTARGET Sun. | 1498/944 | | 1.09 (1.01–1.18) | 0.034 |
| – ICON7 Bev. | 1352/863 | | 1.10 (1.01–1.20) | 0.037 |
| – GSE104645 Bev. | 1464/904 | | 1.11 (1.02–1.20) | 0.012 |
| – GSE72970 Bev. | 1523/957 | | 1.12 (1.05–1.19) | $9.2×10^{-4}$ |
| – GSE79671 Bev. | 1531/963 | | 1.09 (1.01–1.18) | 0.027 |
| – TCGA-KIRC VEGF | 1499/935 | | 1.09 (1.00–1.18) | 0.038 |
| – TCGA-LIHC VEGF | 1522/956 | | 1.11 (1.04–1.19) | 0.002 |
| – TCGA-OV VEGF | 1508/951 | | 1.11 (1.02–1.20) | 0.012 |
| – TCGA-GBM VEGF | 1520/952 | | 1.09 (1.01–1.19) | 0.03 |
| – TCGA-LGG VEGF | 1503/938 | | 1.10 (1.01–1.19) | 0.032 |
| – TCGA-CRC VEGF | 1528/968 | | 1.10 (1.01–1.19) | 0.027 |
| – TCGA-KIRP VEGF | 1539/973 | | 1.10 (1.01–1.19) | 0.025 |
| – TCGA-LUAD VEGF | 1539/974 | | 1.10 (1.01–1.19) | 0.025 |
| – TCGA-SARC VEGF | 1540/972 | | 1.10 (1.03–1.19) | 0.008 |



**C**

| Covariate-complete arm | n (events) | Forest | HR (95% CI) | *P* |
|---|---|---|---|---|
| JAVELIN Sun. | 372/201 | | 1.19 (1.04–1.36) | 0.011 |
| IMmotion150 Sun. | 89/55 | | 1.38 (1.05–1.80) | 0.021 |
| EuroTARGET Sun. | 53/39 | | 1.31 (0.90–1.92) | 0.16 |
| TCGA-KIRC VEGF | 52/48 | | 1.34 (0.97–1.87) | 0.078 |
| JAVELIN Ave.+Axi. | 354/157 | | 1.04 (0.89–1.22) | 0.64 |
| IMmotion150 Bev. | 88/58 | | 1.07 (0.83–1.37) | 0.61 |
| **6-arm clin. adj.** | 1008/558 | | **1.16 (1.07–1.27)** | $\mathbf{6.1×10^{-4}}$ |
| **5-RCT clin. adj.** | 956/510 | | **1.15 (1.05–1.26)** | **0.003** |
| **6-arm VEGFR adj.** | 1008/558 | | **1.18 (1.08–1.28)** | $\mathbf{1.2×10^{-4}}$ |
| **5-RCT VEGFR adj.** | 956/510 | | **1.17 (1.06–1.29)** | **0.001** |
| **6-arm TME adj.** | 1008/558 | | **1.14 (1.04–1.26)** | **0.006** |
| Bulk FGFR1 mRNA | 1008/558 | | 1.11 (0.96–1.29) | 0.16 |
| IMm. Atezo. ctrl | 86/51 | | 1.35 (1.03–1.76) | 0.027 |
| CM Nivo. ctrl | 115/100 | | 0.79 (0.63–0.98) | 0.031 |
| CM Evero. ctrl | 129/116 | | 1.03 (0.87–1.23) | 0.70 |
| **3-ctrl pooled** | 330/267 | | **1.02 (0.78–1.35)** | **0.87** |



**D**

| Cohort / model | n (events) | Forest | HR (95% CI) | *P* |
|---|---|---|---|---|
| IMmotion150 Atezo. | 86/51 | | 1.36 (1.04–1.78) | 0.026 |
| CheckMate Nivo. | 181/159 | | 1.03 (0.89–1.19) | 0.67 |
| CheckMate Evero. | 130/117 | | 1.01 (0.86–1.20) | 0.88 |
| ICON7 Chemo. | 181/115 | | 1.00 (0.82–1.22) | 0.98 |
| GSE104645 Chemo. | 87/79 | | 1.19 (0.96–1.48) | 0.12 |
| GSE104645 Cetux. | 17/16 | | 1.26 (0.74–2.14) | 0.4 |
| GSE72970 Chemo. | 95/87 | | 0.76 (0.62–0.94) | 0.01 |
| **Pooled 7 ctrls** | 777/624 | | **1.04 (0.92–1.18)** | **0.55** |
| **Prosp. 9 RCTs** | 1290/755 | | **1.11 (1.01–1.21)** | **0.036** |
| **Prosp. 5 ccRCC** | 956/510 | | **1.15 (1.05–1.26)** | **0.002** |
| **Bev.+chemo (9)** | 491/377 | | **1.05 (0.94–1.17)** | **0.38** |
| STORM Sorafenib (OR) | 67/46 | | 2.24 (1.09–4.63) | 0.029 |
| Yamauchi Lenva. | 39/30 | | 0.84 (0.58–1.23) | 0.37 |
| **PDXE Infigratinib (OR)** | 63/17 | | **0.37 (0.18–0.76)** | **0.006** |



**E**



**F**

| KIRC endpoint | n (events) | Forest | HR (95% CI) | *P* |
|---|---|---|---|---|
| KIRC OS | 505/167 | | 0.57 (0.48–0.66) | $1.2×10^{-12}$ |
| KIRC PFI | 481/149 | | 0.53 (0.45–0.62) | $6.3×10^{-14}$ |
| KIRC DSS | 475/105 | | 0.45 (0.37–0.55) | $1.6×10^{-14}$ |



**G**



**H**



**I**



**Figure S21. FGFR1 and VEGFR3 signaling across treatment cohorts and tissue compartments**

**(A)** HRs for the four-site FGFR1 phosphorylation score across 18 anti-VEGF cohorts.

**(B)** Leave-one-cohort-out pooled HR estimates across the 18 anti-VEGF cohorts.

**(C)** Clinical- and microenvironment-adjusted multivariable Cox HRs in six renal anti-VEGF arms and covariate-complete control arms (CheckMate 025 nivolumab and everolimus; IMmotion150 atezolizumab monotherapy).

**(D)** Treatment specificity across seven unadjusted non-anti-VEGF control cohorts, first-line lenvatinib, and PDXE infigratinib (reported as OR).

**(E)** Concordance of VEGFR3 Y1230/Y1231 phosphorylation inferred from paired H&E images and bulk RNA profiles.

**(F)** Histology-derived VEGFR3 scores and overall survival across TCGA kidney tumor cohorts.

**(G)** Within-slide distributions of H&E-inferred VEGFR3 Y1230/Y1231 phosphorylation across vascular and nonvascular compartments ($n = 513$ slides).

**(H)** Tile-level spatial co-localization of H&E-inferred VEGFR3 Y1230/Y1231 phosphorylation with $ANGPT2^{+}$ blood vessels versus lymphatic vessels.

**(I)** Visium signal gradients by distance from lymphatic endothelium (left) and paired blood-versus-lymphatic endothelial cell comparisons ($n = 145$ pairs; right).

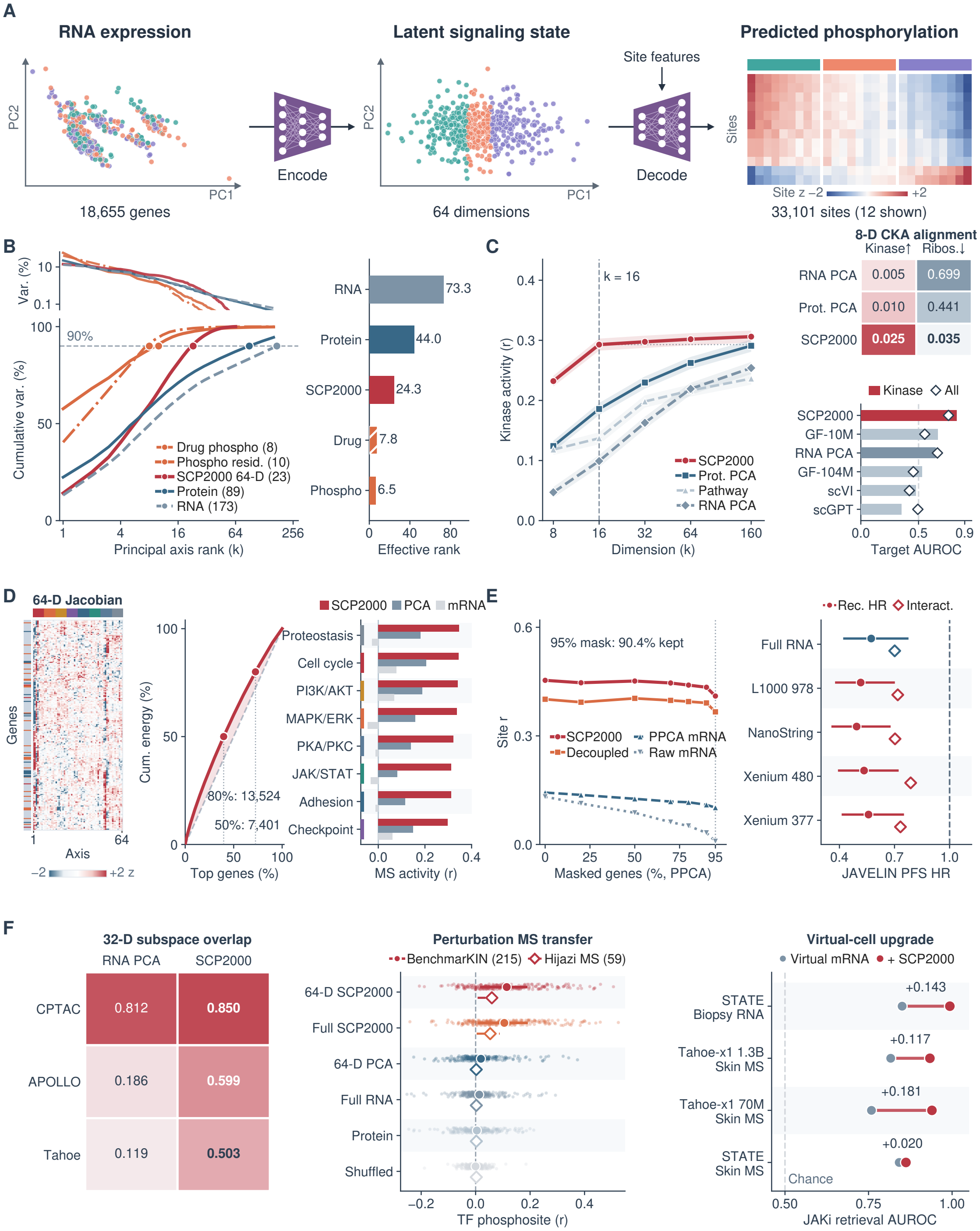


**Figure S22. Low-dimensional organization and recovery of signaling states from transcriptomes**

**(A)** Encoding transcriptomes into a 64-dimensional signaling representation and decoding site-specific phosphorylation across 33,101 residues.

**(B)** Cumulative variance explained by successive principal components (left) and Shannon effective rank (right) across mRNA, protein abundance, the 64-dimensional cell-state representation, and protein-adjusted decoded phosphorylation in 567 CPTAC tumors and 379 drug perturbations.

**(C)** Agreement with MS-derived kinase activity at matched dimensions (left), 8-dimensional linear CKA alignment with kinase versus ribosomal modules (top right), and target identification AUROCs matching chemical and genetic perturbations across foundation models (bottom right).

**(D)** Cumulative encoder Jacobian sensitivity across genes (left) and 32-dimensional agreement with MS-derived activity across eight canonical kinase modules (right).

**(E)** Random transcript masking (0%–95%) with PPCA imputation across all core sites and abundance-decoupled sites (left) and JAVELIN Renal 101 treatment-interaction stratification reconstructed from restricted targeted expression panels lacking *KDR* and *FLT1* transcripts (right).

**(F)** Left, overlap of 32-dimensional signaling versus transcriptional subspaces across CPTAC, APOLLO, and Tahoe-100M. Center, correlations with measured changes in nuclear transcription factor phosphorylation across 215 benchmarKIN and 59 Hijazi et al. drug-perturbation MS experiments comparing 64-dimensional and full decoded SCP2000 with 64-dimensional RNA PCA. Right, JAK inhibitor retrieval using drug responses simulated by Arc STATE or Tahoe-x1 against skin mass spectrometry (Skin MS) or biopsy-inferred phosphorylation (Biopsy RNA).

### Supplementary Tables S1–S6

All quantitative source benchmarks and cohort catalogs are provided as six standalone multi-worksheet Excel files (Table_S1.xlsx–Table_S6.xlsx, comprising **76** data worksheets plus an index README worksheet in each workbook). Exact data row counts (excluding header and section-divider rows) and field scopes are indexed below.

#### Table S1. Cohort metadata and cross-cohort prediction benchmarks (Table_S1.xlsx, 11 data worksheets)

| Worksheet | Data Rows | Scope and Key Fields |
| --- | --- | --- |
| S1A_Atlas_Cohorts | 2,570 | Metadata, modality, species, sample counts, and gene coverage across the 2,570 public non-controlled transcriptomic cohorts in the 2,865-cohort SCP2000 Atlas (excluding 263 controlled-access or clinical trial subcohorts and 32 TCGA H&E histopathology cohorts; 2,533 organ-mapped cohorts in total) |

| Worksheet | Data Rows | Scope and Key Fields |
| --- | --- | --- |
| S1B_Modality_Distribution | 498 | Modality and organ distribution across the SCP2000 Atlas and cross-modality conservation of signaling programs |
| S1C_NAT_3Organs_Holdout | 4 | Prediction performance in held-out normal adjacent tissues and paired tumor–normal comparisons |
| S1D_PTM_Specificity | 10 | Specificity for phosphorylation across cohorts profiling acetylation, ubiquitylation, and N-glycosylation |
| S1E_Calibration_Summary | 28 | Isotonic confidence calibration, expected calibration error, and tier-stratified performance |
| S1F_AbnormalState_1SD_Ceiling | 59 | Cross-method correlation benchmarks, abnormal phosphorylation classification, and full site-catalog evaluation |
| S1G_Canonical_RPPA_Panel | 82 | Benchmarks on abundance-decoupled phosphosites, kinase activation loops, and canonical RPPA signaling sites |
| S1H_Masking_Parent_Random | 71 | Parent-transcript masking, random gene-dropout imputation, and sequence-identity transfer analyses |
| S1I_Masking_159Kin_7Pathways | 173 | Single-kinase transcript masking across human protein kinases and pathway-level gene-block masking |
| S1J_Sentinel_Assimilation | 80 | Few-shot sample calibration using measured sentinel phosphosites evaluated on disjoint parent proteins |
| S1K_Exogenous_Viral_280Sites | 291 | Phosphosite identification across host-expressed viral proteins and solvent-accessibility controls |

### Table S2. Model ablations and perturbation validation benchmarks (Table_S2.xlsx, 16 data worksheets)

| Worksheet | Data Rows | Scope and Key Fields |
| --- | --- | --- |
| S2A_CPTAC_DREAM_Main | 156 | Site-level, protein-level, and within-tumor prediction benchmarks across held-out primary tumors and cancer states |

| Worksheet | Data Rows | Scope and Key Fields |
| --- | --- | --- |
| S2B_Core_vs_Unseen_Sites | 252 | Comparison of prediction performance across observed core sites and withheld unseen sites |
| S2C_Module_Ablation_14 | 14 | Module and input ablations, the full model, measured parent protein, and parent mRNA |
| S2D_PerturbSeq_Day6_Kinases | 23 | Direct substrate phosphorylation responses following essential kinase knockdowns in Perturb-seq |
| S2E_PerturbSeq_ZCA_CORUM_GLS | 24 | Recovery of protein complex subunits and co-essential gene pairs from whitened perturbation signaling profiles |
| S2F_decryptM_152_Conditions | 222 | Dose-dependent kinase and phosphosite response benchmarks across decryptM drug treatment series |
| S2G_Literature_94_Claims | 124 | Transcriptome-based replication of reported experimental findings across published phosphoproteomic studies |
| S2H_Literature_15_NegCtrl | 15 | Specificity evaluation across published negative-control observations without phosphorylation change |
| S2I_ZCA_Lambda_Sensitivity | 150 | Regularization sensitivity sweep for whitening across protein complex and co-essentiality benchmarks |
| S2J_IntraProtein_Switches | 39 | Multivariable-adjusted concordance across oppositely regulated phosphosite pairs on the same protein |
| S2K_85Inhib_PHit_159Kinases | 164 | Target-kinase ranking across GEO inhibitor studies, kinase activity recovery, and patient neighborhood concordance |
| S2L_Encoder_Sensitivity | 498 | Encoder weight summary, genome-wide input-to-latent Jacobian sensitivity rankings, and prior feature norms |
| S2M_3D_Attention_FiLM_Hubs | 33,161 | Three-dimensional structural site-coupling pairs and lineage-dependent feature modulation across core sites |

| Worksheet | Data Rows | Scope and Key Fields |
| --- | --- | --- |
| S2N_SciPlex3_RTK_Feedback | 114 | Chemical-to-genetic target matching, adaptive feedback responses, drug-combination synergy, and targeted-panel benchmarks |
| S2O_DREAM_Validation | 77 | Evaluation across NCI–CPTAC DREAM challenge benchmarks, multiprotein complexes, and interlaboratory references |
| S2P_Signaling_Effective_Rank | 30 | Effective dimensionality across coding RNA, protein abundance, cell-state representations, decoded phosphorylation, and measured MS phosphoproteomes |

### Table S3. Somatic driver signaling and spatial compartment analyses (Table_S3.xlsx, 10 data worksheets)

| Worksheet | Data Rows | Scope and Key Fields |
| --- | --- | --- |
| S3A_Driver_Mutation_Controls | 401 | Somatic driver kinase signaling controls and *CTNNB1* exon-3 protein stabilization versus site stoichiometry analysis |
| S3B_Driver_Kinase_Pairs | 3,063 | Effect sizes and mass-spectrometry concordance across somatic driver–kinase pairs |
| S3C_SC_Within_Lineage | 4 | Cell-lineage and within-lineage functional state discrimination across single-cell tumor cohorts |
| S3D_Spatial_Ecotypes_186 | 160 | Recurrent spatial signaling niches, routine H&E spatial signaling reconstruction, and dark-kinase spatial polarity |
| S3E_Spatial_AUROC_MoransI | 8 | Spatial phospho-antibody concordance and bivariate spatial association metrics across GeoMx cohorts |
| S3F_GeoMx_23_Channels_Full | 23 | Channel-level spatial correlations and spatial autocorrelation across GeoMx phospho-antibody panels |
| S3G_62_Targets_Visium_GeoMx | 62 | Malignant-versus-microenvironment compartment distribution of approved anticancer kinase targets |

| Worksheet | Data Rows | Scope and Key Fields |
| --- | --- | --- |
| S3H_8_Conserved_Programs | 8 | Kinase loadings and cross-cohort diversity of the eight recurrent signaling programs across the SCP2000 Atlas |
| S3I_TCGA_HNSC_Survival | 405 | Stage-matched survival analysis across spatial signaling groups in the TCGA head and neck cancer cohort |
| S3J_Paralog_BeatAML_ExVivo | 35 | Paralogous kinase ordering across pathway databases, *KRAS* RAF1/BRAF dependency, and BeatAML drug sensitivity |

### Table S4. Organ toxicity profiles of kinase inhibitors and murine in vivo validation (Table_S4.xlsx, 10 data worksheets)

| Worksheet | Data Rows | Scope and Key Fields |
| --- | --- | --- |
| S4A_83_Drugs_Toxicity_Profiles | 83 | Target annotations, pharmacovigilance metrics, FDA label incidences, and normal cell-type scores for approved kinase inhibitors |
| S4B_Normal_SC_Toxicity_Bench | 42 | Organ-specific toxicity discrimination across normal single-cell and Human Protein Atlas reference cell types |
| S4C_HPA155_CrossOrgan_Matrix | 7 | Matched versus mismatched cell-to-organ toxicity specificity matrix across Human Protein Atlas cell types |
| S4D_Mouse_Paired_MS_ZeroShot | 106 | Cross-species phosphoproteomic validation and flanking-sequence conservation analysis in mouse liver and kidney |
| S4E_Mouse_Kidney_Bifurcation | 4 | Longitudinal profibrotic kinase trajectories during adaptive repair versus chronic renal fibrosis in mice |
| S4F_Mouse_12_Reversal_Models | 65 | Disease-associated kinase signaling reversal across vehicle-controlled murine pharmacological studies |
| S4G_LOTFO_7Toxicities_Full | 7 | Leave-one-target-family-out cross-validation across organ toxicities and metabolic hepatotoxicity controls |

| Worksheet | Data Rows | Scope and Key Fields |
| --- | --- | --- |
| S4H_Mouse_50Cohorts_Stratified | 10 | Summary of target signaling responses across murine small-molecule and genetic perturbation cohorts |
| S4I_Mouse_9SMKI_IndepTarget | 40 | Target inhibition benchmarks across in vivo murine small-molecule kinase inhibitor studies |
| S4J_Within_Indication_21Full | 21 | Within-indication drug–toxicity discrimination across lung, hematologic, and renal/hepatic oncology regimens |

### Table S5. Treatment-interaction models and regimen allocation analyses in randomized clinical trials (Table_S5.xlsx, 13 data worksheets)

| Worksheet | Data Rows | Scope and Key Fields |
| --- | --- | --- |
| S5A_Clinical_Regimen_Select | 57 | Pretreatment signaling stratification and treatment-interaction statistics across randomized oncology trials |
| S5B_JAVELIN_CV_Selection | 26 | Cross-validated regimen stratification and signature comparisons in JAVELIN Renal 101 |
| S5C_Single_Regimen_Cohorts | 82 | Progression-free survival associations across first-line sunitinib monotherapy cohorts |
| S5D_Nested_Cox_and_RCT | 28 | Nested multivariable Cox interaction models in renal trials and retrospective regimen reallocation in I-SPY2 |
| S5E_ISPY2_11_Drug_Arms | 13 | Pathological complete response discrimination across targeted neoadjuvant arms and control patients in I-SPY2 |
| S5F_JAVELIN_Joint_Motzer_Cox | 9 | Joint multivariable Cox interaction model comparing the immune-versus-angiogenic signaling score with the Motzer transcriptomic signature |
| S5G_CST_CF6_FourLayer | 34 | Proteomic, immunohistochemical, microenvironment, and survival correlates of cell-state factor 6 (CF6) |

| Worksheet | Data Rows | Scope and Key Fields |
| --- | --- | --- |
| S5H_CST_vs_20PC_RNA_H2H | 12 | Treatment-interaction comparisons across latent cell-state factors and unsupervised transcriptomic components |
| S5I_ICI_Mitotic_Synapse | 19 | Mitotic and immune-synapse signaling stratification across immune-checkpoint cohorts and cell-line drug screens |
| S5J_Supp_Axis_Interactions | 4 | Supplementary cell-state axis and pathway interaction screening statistics |
| S5K_SinglePatient_n1_Inference | 29 | Strict single-patient fixed-prior ($n = 1$) versus cohort-centered clinical inference, locked-cutpoint transfer, and IMmotion150 monotherapy sensitivity |
| S5L_ISPY2_Sensitivity_Checks | 27 | Unadjusted full-profile I-SPY2 sensitivity analyses: 11-arm paired bootstrap comparisons, HR/HER2 and RPS-proxy strata, and out-of-fold weighting rules |
| S5M_CheckMate_CF6_ArmDissection | 38 | Arm-specific survival dissection of CF6 within nivolumab and everolimus arms, 22-factor FDR, and non-everolimus renal trial comparisons |

### Table S6. Multi-omic and clinical analyses of discordance between target expression and phosphorylation (Table_S6.xlsx, 16 data worksheets)

| Worksheet | Data Rows | Scope and Key Fields |
| --- | --- | --- |
| S6A_IGF1R_Measured_Truth | 79 | Estrogen-associated IGF1R uncoupling in breast cancer and autocrine ligand-driven EGFR/HER dependency in wild-type cell lines |
| S6B_CPTAC_RTK_Uncoupling | 30 | Mass-spectrometry census of below-average receptor phosphorylation in tumors with high receptor mRNA across receptor tyrosine kinases in CPTAC |
| S6C_TEN_5_Cohorts_Meta | 5 | Cohort metadata, assay platforms, sample sizes, and quality-control metrics across SJS/TEN studies |

| **Worksheet** | **Data Rows** | **Scope and Key Fields** |
| --- | --- | --- |
| S6D_TEN_Severity_Gradient | 138 | JAK–STAT and necroptotic effector phosphorylation versus transcript abundance across SJS/TEN severity |
| S6E_RCC_6Arms_MultiCox_4Site | 24 | Multivariable and microenvironment-adjusted Cox models for FGFR1 phosphorylation across renal anti-VEGF cohorts |
| S6F_AntiVEGF_18_Cohorts | 26 | Cohort-specific survival HRs for FGFR1 phosphorylation across anti-VEGF, lenvatinib, and control cohorts |
| S6G_AntiVEGF_Pooled_Meta | 8 | Random- and fixed-effects meta-analyses of FGFR1 phosphorylation and *FGFR1* mRNA across anti-VEGF and control cohorts |
| S6H_sciPlex3_Myeloid_JAKi | 6 | Compound rankings by reversal of SJS/TEN phosphorylation profiles in sci-Plex3 chemical screens |
| S6I_SJSTEN_Boundary_Controls | 25 | Tahoe-100M compound reversal rankings and concordance with independent human TEN tissue proteomics |
| S6J_FGFR1_Selectivity_CRISPR | 31 | Biochemical FGFR1-versus-KDR selectivity comparisons, xenograft responses, and monolayer cell-line CRISPR controls |
| S6K_FLT4_RCT_903_Discovery | 18 | Inferred VEGFR3 phosphorylation and combined VEGFR3–FGFR1 stratification across randomized renal cancer and control cohorts |
| S6L_FLT4_Visium_HE_Summary | 22 | Spatial polarity of *FLT4* mRNA versus inferred VEGFR3 phosphorylation in Visium sections and routine H&E cohorts |
| S6M_FLT4_HE_507_288_Patients | 795 | Patient-level VEGFR3 phosphorylation scores inferred from routine H&E slides in TCGA kidney and anti-VEGF cohorts |
| S6N_FLT4_HE_513_IntraSlide | 2,893 | Within-slide vascular versus nonvascular compartment comparisons of H&E-inferred VEGFR3 phosphorylation |

| Worksheet | Data Rows | Scope and Key Fields |
| --- | --- | --- |
| S6O_FLT4_HE_Tile_3Slides | 783 | Tile-level spatial co-localization of H&E-inferred VEGFR3 phosphorylation across representative renal tumor slides |
| S6P_FLT4_Visium_Dist_SC145 | 151 | Spatial distance gradients from lymphatic endothelium in Visium sections and paired single-cell endothelial comparisons |

### Supplementary References


1. Zhang, H., Liu, T., Zhang, Z., Payne, S.H., Zhang, B., McDermott, J.E., Zhou, J.-Y., Petyuk, V.A., Chen, L., Ray, D., et al. (2016). Integrated proteogenomic characterization of human high-grade serous ovarian cancer. Cell *166*, 755–765.
2. Li, H., Siddiqui, O., Zhang, H., and Guan, Y. (2019). Joint learning improves protein abundance prediction in cancers. BMC Biol. *17*, 107.
3. Mertins, P., Tang, L.C., Krug, K., Clark, D.J., Gritsenko, M.A., Chen, L., Clauser, K.R., Clauss, T.R., Shah, P., Gillette, M.A., et al. (2018). Reproducible workflow for multiplexed deep-scale proteome and phosphoproteome analysis of tumor tissues by liquid chromatography–mass spectrometry. Nat. Protoc. *13*, 1632–1661.
4. Yang, M., Petralia, F., Li, Z., Li, H., Ma, W., Song, X., Kim, S., Lee, H., Yu, H., Lee, B., et al. (2020). Community assessment of the predictability of cancer protein and phosphoprotein levels from genomics and transcriptomics. Cell Syst. *11*, 186–195.
5. Nordmann, T.M., Anderton, H., Hasegawa, A., Schweizer, L., Zhang, P., Stadler, P.-C., Sinha, A., Metousis, A., Rosenberger, F.A., Zwiebel, M., et al. (2024). Spatial proteomics identifies JAKi as treatment for a lethal skin disease. Nature *635*, 1001–1009.
